# A chemical transcriptomic atlas reveals microbiome-derived small molecules as modulators of host stress responses

**DOI:** 10.64898/2026.12.02.770897

**Authors:** Nolan K. Maier, Hyunho Lee, Sarah E. Mooney, Yufang Ding, Nicholas H. Dang, Xingren Wang, Jessica M. Chen, Baylee J. Russell, Jakub Rajniak, Michael J. James, Kelsey N. Thompson, Curtis Huttenhower, Thomas M. Norman, Michael A. Fischbach, Marco Jost

## Abstract

Small molecules derived from gut bacteria collectively mediate many effects of the microbiome on human health, but the specific biological roles of most such molecules remain unknown. Here, we develop a high-throughput chemical transcriptomics pipeline and record transcriptional responses to a curated library of ∼380 microbiome-derived small molecules in human liver, colon, and immune cells. These responses reveal numerous bioactivities, including modulation of stress responses in host cells by a structurally diverse set of small molecules acting through distinct mechanisms. Among these molecules, we pinpoint catechol, a microbial metabolite of dietary phytochemicals that is present at micromolar concentrations in humans, as a potent inducer of the unfolded protein response (UPR). By identifying a substrate that gut microbes convert to catechol and manipulating catechol production in mice, we demonstrate that elevated production is sufficient to induce the UPR. Finally, we identify a gut bacterial enzyme that produces catechol and link abundance of this enzyme to inflammation in Crohn’s disease. Together, our findings define modulation of stress responses as a major route by which microbiome-derived small molecules influence host biology and establish enabling resources for mechanistic interrogation of host-microbiome interactions.

## Introduction

Small molecules derived from the gut microbiome have been linked to effects on fundamental aspects of mammalian biology, including development of the intestinal immune system, regulation of central metabolism, and behavior^1–5^. Collectively, these small molecules likely transduce many of the effects of the microbiome on human health. For most effects attributed to the microbiome, however, the causal small molecules remain unknown, as do the specific biological roles of most microbiome-derived small molecules.

Challenges to identifying specific roles of microbiome-derived small molecules include the large chemical space^1,6,7^, which makes it impossible to systematically test activities in animal models, and the large number of candidate cell types and processes impacted by these small molecules, which are difficult to cover with targeted readouts^8^. Chemical transcriptomics enables rapid and systematic characterization of activities of small molecules and therefore offers a potential solution. Application of chemical transcriptomics to microbiome-derived small molecules requires two main developments. The first is an approach to sample the chemical space of the microbiome. Although screens using collections of microbial supernatants have successfully identified some activities of microbiome-derived small molecules^9–11^, the complex nature of these supernatants can make it challenging to identify molecules responsible for a response, and strong responses to some components of these supernatants can mask weaker but important responses to other components. The use of purified molecules offers a potential solution but requires a strategy to prioritize molecules from the vast chemical space. The second required development is a method to record responses to a large panel of small molecules across the transcriptome in a cost- and time-effective manner. Although several methods for chemical transcriptomics have been reported^12–15^, none have combined the requisite transcriptome-wide readout, high throughput, and low cost.

Here, we report the development of two complementary resources that enable large-scale chemical transcriptomics of microbiome-derived small molecules (**Figure 1A**): a curated library of ∼380 prominent microbiome-derived small molecules and a method for high-throughput, cost-effective RNA-seq of mammalian cells. We combine these developments to generate an atlas of transcriptional responses to microbiome-derived small molecules across three human cell types, which nominates specific small molecules as mediators of effects on host biology. Most prominently, multiple microbiome-derived small molecules modulate stress responses in host cells, and we demonstrate that elevated production of one such small molecule, catechol, is sufficient to induce a stress response in mice and is linked to inflammation in individuals with inflammatory bowel disease (IBD). Collectively, our findings implicate the metabolic output of the gut microbiome in modulation of stress responses in the host, suggesting a pathway by which the microbiome influences the pathogenesis of diseases linked to dysregulation of such responses, which include IBD, metabolic diseases, and neurological disorders^16,17^. Additionally, our curated library, RNA-seq method, and dataset establish resources for future discovery.

**Figure 1:**
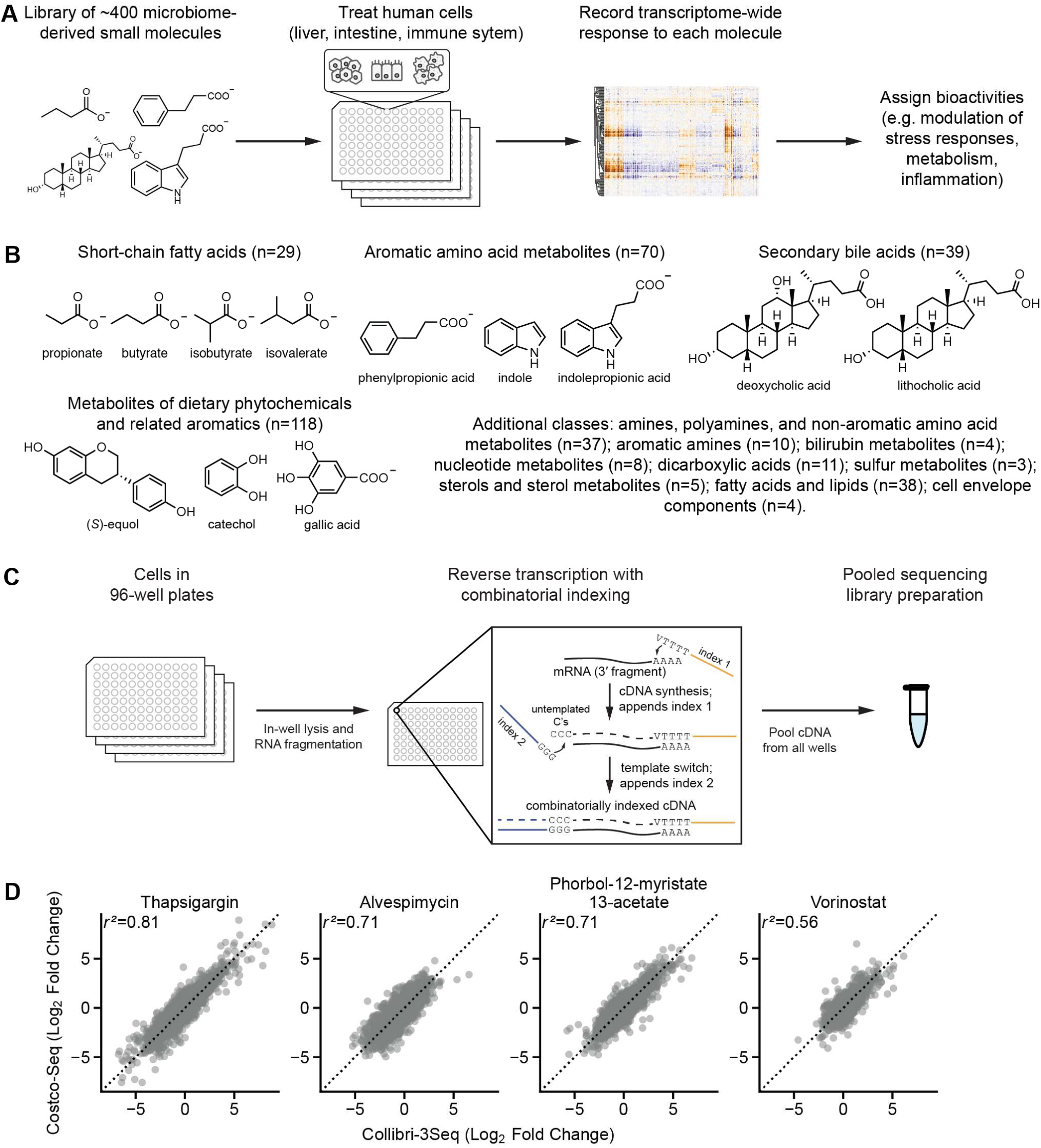
Development of the chemical transcriptomics pipeline. **A:** Overview of workflow to define bioactivities of microbiome-derived small molecules by chemical transcriptomics. **B:** Chemical classes included in library of purified microbiome-derived small molecules. **C:** Schematic of method for high-throughput, cost-effective RNA-seq (Costco-seq). **D:** Transcriptional responses of human cells to bioactive small molecules recorded by Costco-seq and a commercial kit are highly correlated. *r*^2^ is squared Pearson correlation, calculated for all detected genes.

## Results

### A chemical transcriptomics pipeline to define bioactivities of microbiome-derived small molecules

To establish a defined chemical input for our envisioned chemical transcriptomics pipeline (**Figure 1A**), we curated a library of 376 purified small molecules (Methods, **Figure 1B**, **Table S1**). We integrated past findings on metabolic pathways in gut bacteria, datasets of absolute concentrations of small molecules in humans and mice, and metabolomics surveys in patient cohorts^18–57^. Using these datasets, we prioritized molecules present at high concentrations in stool, urine, or blood of some humans, that are prevalent in the human population, and/or whose abundance has been correlated with diseases, such as IBD or diabetes. One major class of compounds consists of products and intermediates of bacterial energy metabolism, many of which are produced in high quantities in the gut owing to the relatively low ATP yield of anaerobic metabolism. Examples include metabolites of carbohydrates, amino acids, nucleotides, dietary phytochemicals, tetrapyrroles, and bile acids. A second class of compounds consists of products of biosynthetic pathways that are shared across bacterial species and therefore present at high quantities in the gut, including fatty acids and components of the cell envelope. Most molecules in the library are derived primarily from bacteria, but, where appropriate, we included precursors or chemically similar host-derived compounds as references for structure-activity relationships and to evaluate how microbial transformations alter bioactivity. We procured all molecules commercially and arrayed them in 96-well plates. This library represents the chemical diversity of microbiome-derived small molecules and enables chemically defined experiments.

To enable transcriptomic profiling at the scale of our library, we developed a method to conduct bulk 3′ RNA-seq of mammalian cells with high throughput and at low cost (**Figure 1C**). Our method integrates template-switch reverse transcription (RT)^58–60^ and combinatorial indexing to convert mRNAs into uniquely indexed cDNAs in one step, which allows for pooling of samples after RT and sequencing library preparation in a single tube (Methods, **Additional File S1**). In brief, after treating cells in 96-well plates, in-well lysis, and chemical fragmentation of the mRNA, poly A-directed RT of fragmented RNA in lysate captures one cDNA fragment per mRNA molecule and appends the first index, and the template-switch oligo (TSO) appends the second index and incorporates a unique molecular identifier (UMI) to enable transcript counting. We optimized cDNA yield by iteratively screening lysis, RT, and clean-up conditions (**Figure S1A**). We routinely capture ∼2 million UMIs at <5 million reads per sample (**Figure S1B**). We also optimized the RT and clean-up conditions in species-mixing experiments to minimize barcode hopping rates to below 0.5% (Methods, **Figure S1C-E**). The final protocol enables processing of thousands of samples in parallel from lysis to finished library in ∼7 hours at a per-sample reagent cost of $3–$4. We name the method <u>cost</u>-effective, <u>co</u>mbinatorial indexing RNA-seq (Costco-seq). Transcriptional responses of human cells to 4 compounds with well-characterized biological activities recorded using Costco-seq were highly-correlated to those recorded using a commercial 3′ RNA-seq kit and recapitulated the expected activities (**Figure 1D and S1F**). Thus, Costco-seq enables accurate capture of transcriptional profiles of mammalian cells at a scale of thousands of samples.

### Transcriptome-wide responses to microbiome-derived small molecules

We next used Costco-seq to record transcriptional responses to each of the ∼380 small molecules in our library in three human cell types. We selected M2-polarized primary human macrophages (monocyte-derived macrophages) and cell lines representing the liver (HepG2, hepatocellular carcinoma) and the colonic epithelium (HT29, colorectal adenocarcinoma), all of which are exposed to microbiome-derived small molecules directly or through enterohepatic circulation. For each cell type, we treated cells in 96-well format with each molecule (generally at 100 µM) and vehicle controls in triplicate for 14 h and conducted Costco-seq. We also included 48–72 control compounds with well-characterized activities (Methods, **Table S2**) to empirically define responses to these activities. Transcript counts of replicate treatments were well-correlated for all cell types (**Figure S2A**), and principal component analysis of counts within each cell type segregated samples primarily by solvent, indicating the absence of systematic biases (**Figure S2B**). Quantification of changes in gene expression relative to vehicle controls identified 185 small molecules from the library that induced changes in expression of ≥10 genes in at least one cell type (**Figure 2 and S2C**). Some compounds elicited responses of similar magnitude across cell types, whereas others elicited responses that were specific to individual cell types (**Figure S2D**). Transcriptional responses were more similar for compounds with higher chemical similarity, although the correlation was modest, and some chemically similar compounds induced different responses (**Figure S2E**).

**Figure 2.**
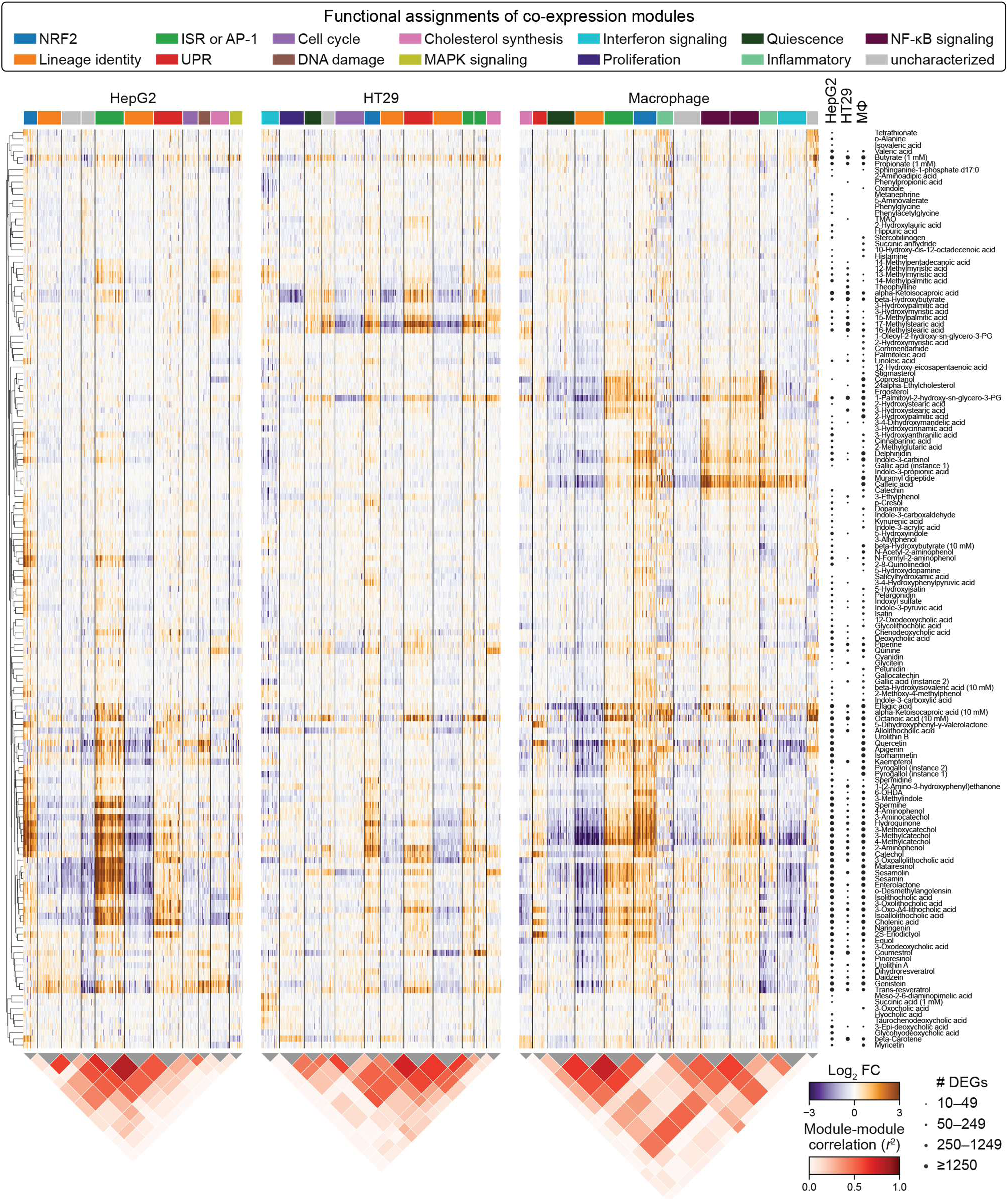
Microbiome-derived small molecules induce diverse transcriptional responses. Heatmap depicting log2 fold changes in gene expression induced by microbiome-derived small molecules across three cell types. Genes were clustered into co-expression modules in each cell type. Modules with 15 or more genes are shown and represented by up to 40 genes, selected as those with the highest correlation with the eigengene of the module. Only compounds with at least 25 differentially expressed genes (DEGs) in at least one cell type are shown.

To visualize these diverse responses, we hierarchically clustered the matrices of log_2_ fold changes to retrieve co-expression modules for each cell type (**Figure 2**).

Numerous microbiome-derived small molecules induced coherent changes in expression of genes in specific modules, nominating them as activators or inhibitors of the corresponding signaling pathways and transcription factors. Conversely, many modules were readily recognizable, such as modules containing genes involved in the unfolded protein response (UPR) or the integrated stress response (ISR) and modules containing genes regulated by the transcription factors NRF2, which responds to oxidative stress, sterol regulatory element binding protein (SREBP), which regulates cholesterol and lipid synthesis, and NF-κB, a regulator of immune responses.

To identify small molecules that strongly influence specific pathways, we z-scored the effects on each module within each cell type across all small molecules. This strategy also normalized for differences in gene contents of modules owing to cell type-specific target genes of transcription factors and thereby allowed for comparison of effects across cell types (**Figure 3A and S3A**). We used responses to positive control compounds to identify additional recognizable responses, including responses reflective of activation of the aryl hydrocarbon receptor (AHR) and the farnesoid X receptor (FXR). For each response, positive control compounds expected to activate the response ranked among the top inducers (**Figure S3B**). This analysis identified small molecules that strongly modulated individual pathways and revealed effects of small molecules shared across cell types, effects specific to individual cell types, and effects that diverge across cell types (**Figure 3A and S3A**).

**Figure 3.**
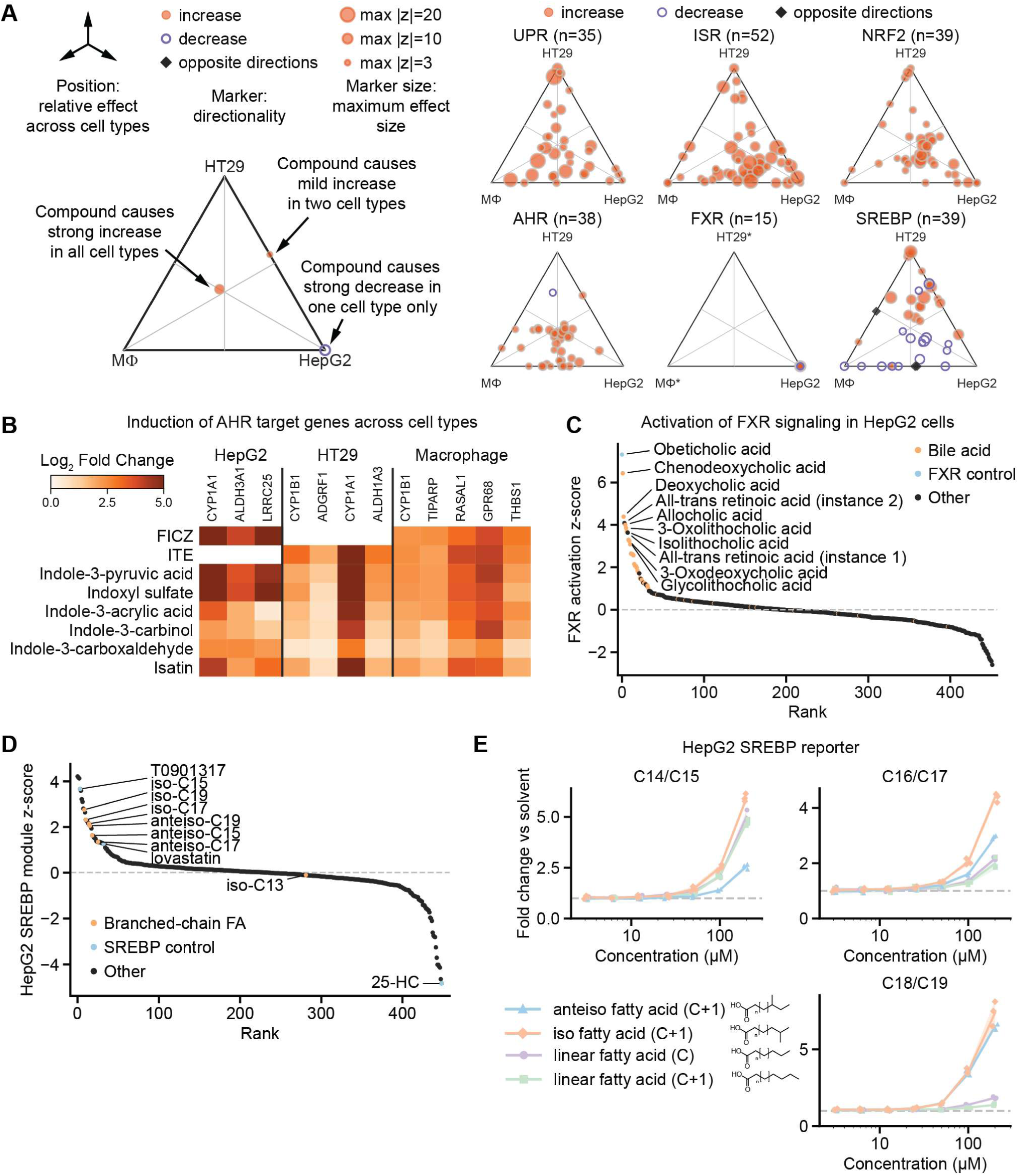
Architecture of responses induced by microbiome-derived small molecules. **A:** Visualization of effects of small molecules across cell types. Left: illustration of the visualization method. Right: Effects on six co-expression modules. Small molecules are included for a module if they had |robust z| ≥ 4 in at least one cell type. Additional modules are shown in Figure S3A. **B:** Heatmap depicting log_2_ fold changes in expression of target genes of AHR in the presence of several microbial indole metabolites in each cell type. Target genes were defined using positive controls (ITE and/or FICZ). **C:** z-scores of all tested small molecules (microbiome-derived small molecules and positive controls) for effects on FXR signaling in HepG2 cells. The 10 compounds with the strongest effects are labeled. **D:** z-scores of all tested small molecules for effects on SREBP signaling in HepG2 cells. The iso- and anteiso-fatty acids are shown in orange. SREBP control compounds are shown in blue: T0901317 and lovastatin as inducers and 25-hydroxycholesterol as an inhibitor. **E:** Dose-response of SREBP transcriptional reporter in HepG2 cells treated with iso- and anteiso-branched chain fatty acids and corresponding straight-chain fatty acids for 14 h. Data represent mean ± SD and individual values for *n =* 3 replicate treatments

Compounds that activated the UPR, the ISR, or NRF2 generally did so in all cell types, likely reflecting intrinsic chemical reactivity (**Figure 3A**). These compounds included hydrophobic secondary bile acids, catechols, and polyphenols, as described below. Activation of AHR signaling was also shared across cell types (**Figure 3A**), consistent with the expression of AHR in all cell types and the activity of AHR as a ligand-activated transcription factor^61^. The strongest activators of AHR in our dataset were microbial indole metabolites, such as indole-3-pyruvate and indoxyl sulfate, consistent with the reported ligand specificity of AHR (**Figure 3B**)^62–64^.

By contrast, activation of FXR was detectable only in HepG2 cells and undetectable in HT29 cells and macrophages, likely because FXR is not expressed in these cell types (**Figure 3A and S3C**). In HepG2 cells, FXR was activated most strongly by obeticholic acid, a pharmacological FXR agonist that we included as a positive control, and by chenodeoxycholic acid (CDCA), an endogenous ligand for FXR (**Figure 3C**). FXR was also activated by additional primary and secondary bile acids, with relative effect sizes that recapitulate the known binding preferences of FXR for bile acids (CDCA > deoxycholic acid > cholic acid)^65–67^. Indeed, 18 of the 20 treatments that activated FXR most strongly were bile acids. The remaining two were replicate treatments of all-trans retinoic acid, which likely causes activation of FXR target genes after isomerization to 9-cis-retinoic acid and binding the retinoid X receptor (RXR), the heterodimer binding partner for FXR^68,69^. Among the secondary bile acids that induced FXR signaling were multiple derivatives of lithocholic acid (LCA), including 3-oxoLCA and alloLCA, which have been subjects of conflicting reports regarding their ability to activate FXR^70,71^. Our results strongly implicate these microbial LCA derivatives in regulation of FXR signaling, which plays important roles in regulation of cholesterol and lipid metabolism, intestinal barrier integrity, and intestinal immunity^72–74^.

Finally, effects of compounds on a module containing genes involved in cholesterol and fatty acid synthesis, reflecting activation of SREBPs, were bidirectional and cell type-dependent (**Figure 3A**). Some compounds strongly induced or inhibited expression of the module in all cell types, whereas others elicited divergent responses (**Figure S3D**). Among the strongest inducers of the SREBP module across the dataset were branched-chain fatty acids, including both iso- and anteiso-branched C15, C17, and C19 fatty acids (**Figure 3D**). These compounds also activated a transcriptional reporter for SREBP in a dose-dependent manner in HepG2 cells, whereas the corresponding straight-chain fatty acids activated the reporter less strongly (**Figure 3E**). Branched-chain fatty acids also activated a transcriptional reporter in HT-29 cells, albeit to a more modest extent (**Figure S3E**), and induced expression of target genes of SREBP in primary macrophages, as measured by RT-qPCR (**Figure S3F**). Branched-chain fatty acids are prominent components of membrane lipids in multiple gut bacteria, particularly in Bacteroidetes^57^. Thus, alongside recent reports that bacterial odd-chain fatty acids induce SREBP signaling^75^, our results further implicate microbiome-derived fatty acids in effects on lipid homeostasis in the host.

In sum, this atlas of transcriptional responses identifies specific cellular pathways modulated by microbiome-derived small molecules and nominates specific molecules as transducers of effects on host biology.

### Multiple microbiome-derived small molecules induce stress responses in human cells

A prominent feature in the dataset was that multiple microbiome-derived small molecules activated stress responses in all three cell types (**Figure 3A**). These stress responses included the Unfolded Protein Response (UPR), a response to endoplasmic reticulum (ER) stress, and the Integrated Stress Response (ISR), a response to multiple stresses including mitochondrial stress and decreases in levels of charged tRNAs (**Figure 4A**). Acute activation of both the UPR and the ISR triggers upregulation of stress response genes and chaperones to return the cell to homeostasis, whereas prolonged activation triggers apoptosis^17,76,77^. Dysregulation of both responses has been implicated in multiple diseases, including IBD, cancer, and metabolic disease^16,78,79^. We reasoned that the characterization of microbiome-derived small molecules that modulate these stress responses could uncover novel links between the microbiome and the pathogenesis of these diseases.

**Figure 4.**
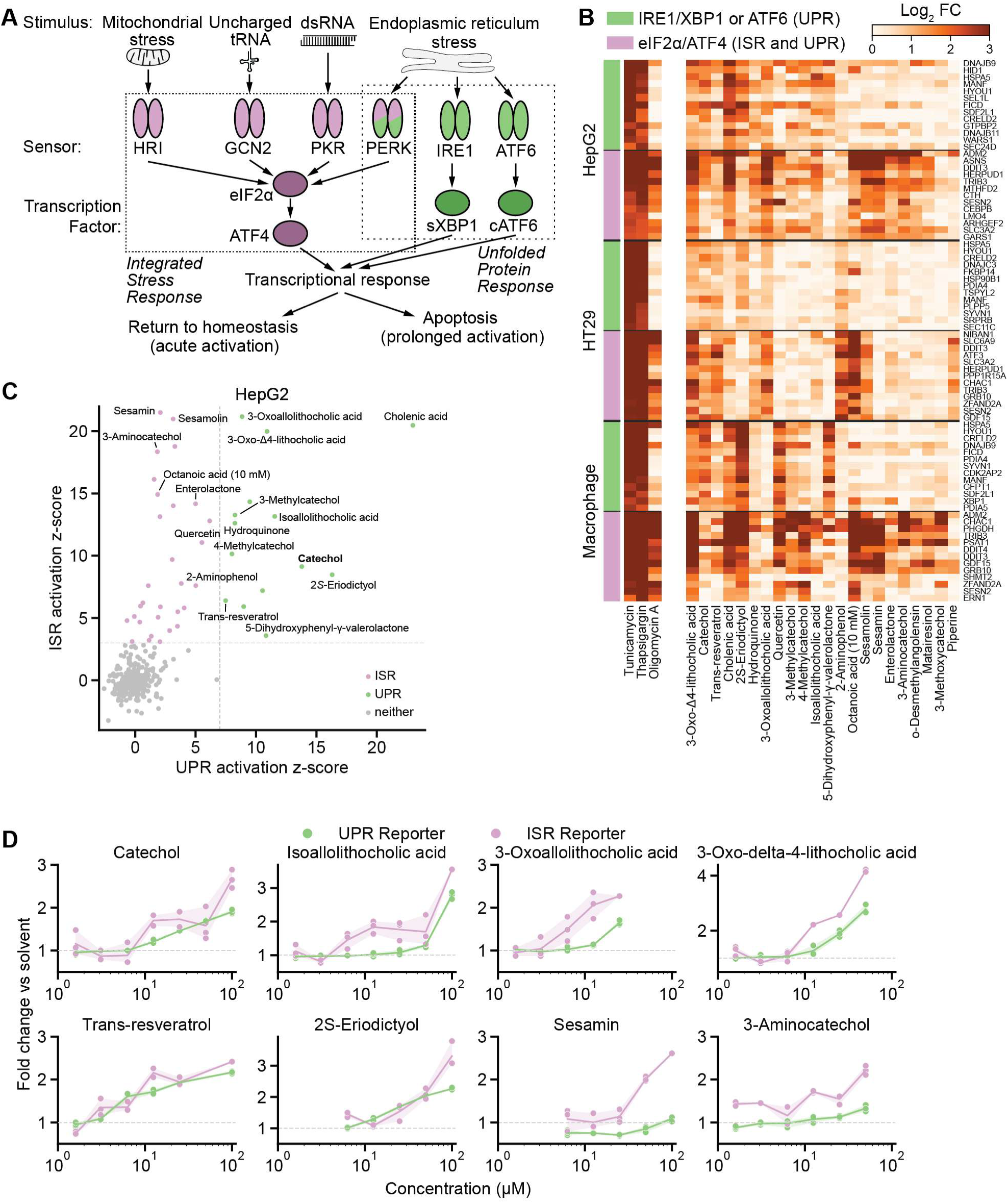
Identification of microbiome-derived small molecules that modulate stress responses. **A:** Organization of the unfolded protein response (UPR) and integrated stress response (ISR). **B:** Log2 fold changes in expression of UPR and ISR target genes in the presence of known inducers of the UPR (tunicamycin, thapsigargin) or the ISR (oligomycin A) or microbiome-derived small molecules (22 small molecules with the strongest effects). For each cell type, 13 genes for each branch with the strongest induction by positive control compounds and known annotations in the UPR or ISR are shown. **C:** z-scores for activation of the UPR and the ISR for all tested microbiome-derived small molecules in HepG2 cells. **D:** Activities of luciferase-based UPR and ISR reporters after treatment of HepG2 cells with small molecules at the indicated concentration for 14 h. Data represent mean with 95% CI and individual values for *n* = 3 replicate treatments. Any sample with Renilla luminescence < 50% of the solvent control was excluded.

To more specifically define roles of microbiome-derived small molecules in modulating one or both responses, we further examined the response profiles (**Figure 4B**). The trigger for activation of the ISR is phosphorylation of the α subunit of eukaryotic translation initiation factor 2 (eIF2α) by one of four sensor kinases: HRI, activated upon mitochondrial stress; GCN2, activated by decreases in tRNA charging; PKR, activated by double-stranded RNA in the cytosol; and PERK, activated upon ER stress^76^. In each case, phosphorylation of eIF2α causes a reduction in global protein synthesis concomitant with increased translation of the mRNA encoding the transcription factor ATF4^76^. ER stress, in addition to activating PERK and triggering eIF2α phosphorylation, also activates the kinase IRE1α, which induces synthesis of the transcription factor XBP1, and promotes processing of ATF6 to liberate a transcription factor domain^80^. Thus, activation of the UPR generally results in activation of the ISR, but the ISR can be activated without activation of the UPR (**Figure 4A**). This pattern was readily apparent in the responses to positive control compounds. In all cell types, tunicamycin and thapsigargin, which cause ER stress, induced expression of known targets of ATF4, XBP1, and ATF6, whereas oligomycin A, which causes mitochondrial stress, specifically induced expression of ATF4 targets (**Figure 4B**). The induced genes differed across cell types; for example, *SRPRB* was strongly induced as part of the UPR in HT29 cells, modestly in HepG2 cells, and weakly in macrophages, whereas *PHGDH* was induced >50-fold as part of the ISR in macrophages and only ∼2-fold in HT29 and HepG2 cells. These patterns reflect cell type-specific regulation and highlight the value of empirically defining responses using positive controls.

We used these patterns to categorize microbiome-derived small molecules into those that activate the UPR and those that activate the ISR (**Figure 4B-C and S4A-B**). We orthogonally confirmed activation of the UPR and ISR using luciferase-based reporters, which recapitulated the patterns observed in our RNA-seq data: some microbial compounds induce both the UPR and ISR, such as catechol, trans-resveratrol, and 3-oxo-allolithocholic acid, and others activate only the ISR, such as sesamin and 3-aminocatechol (**Figure 4D and S4C-D**). Many of these small molecules activate the UPR or the ISR at low micromolar concentrations, which are consistent with the micromolar fecal or intestinal concentrations that have been measured for secondary bile acids and additional microbiome-derived small molecules^20,38,55,81^ or estimated for bacterial metabolites of dietary phytochemicals^82^. Collectively, these experiments describe a broad set of microbiome-derived small molecules that activate stress response pathways in human cells.

### Catechol, a prominent microbiome-derived small molecule, induces ER stress

We focused further on catechol, one of the most potent inducers of the UPR in our dataset (**Figure 4B**). Catechol activated a transcriptional reporter of the UPR at micromolar concentrations (**Figure 4D**), matching the micromolar levels at which catechol is found in feces and in systemic circulation of mice and humans (**Figure 5A**, ^21,29^). Importantly, catechol becomes undetectable in serum of mice upon treatment with antibiotics, suggesting that catechol is microbially derived^29^. Catechol induced a strong transcriptional response in all three cell types (Figure 2), with upregulation of multiple UPR marker genes and NRF2 targets (Figure 5B). We first confirmed that catechol induces expression of UPR target genes in multiple additional cell types, including mouse cells, by RT-qPCR (Figure 5C). Intraperitoneal injection of catechol into mice led to induction of UPR target genes in colon and liver tissue, establishing that catechol can activate the UPR in vivo (**Figure S5A**).

**Figure 5.**
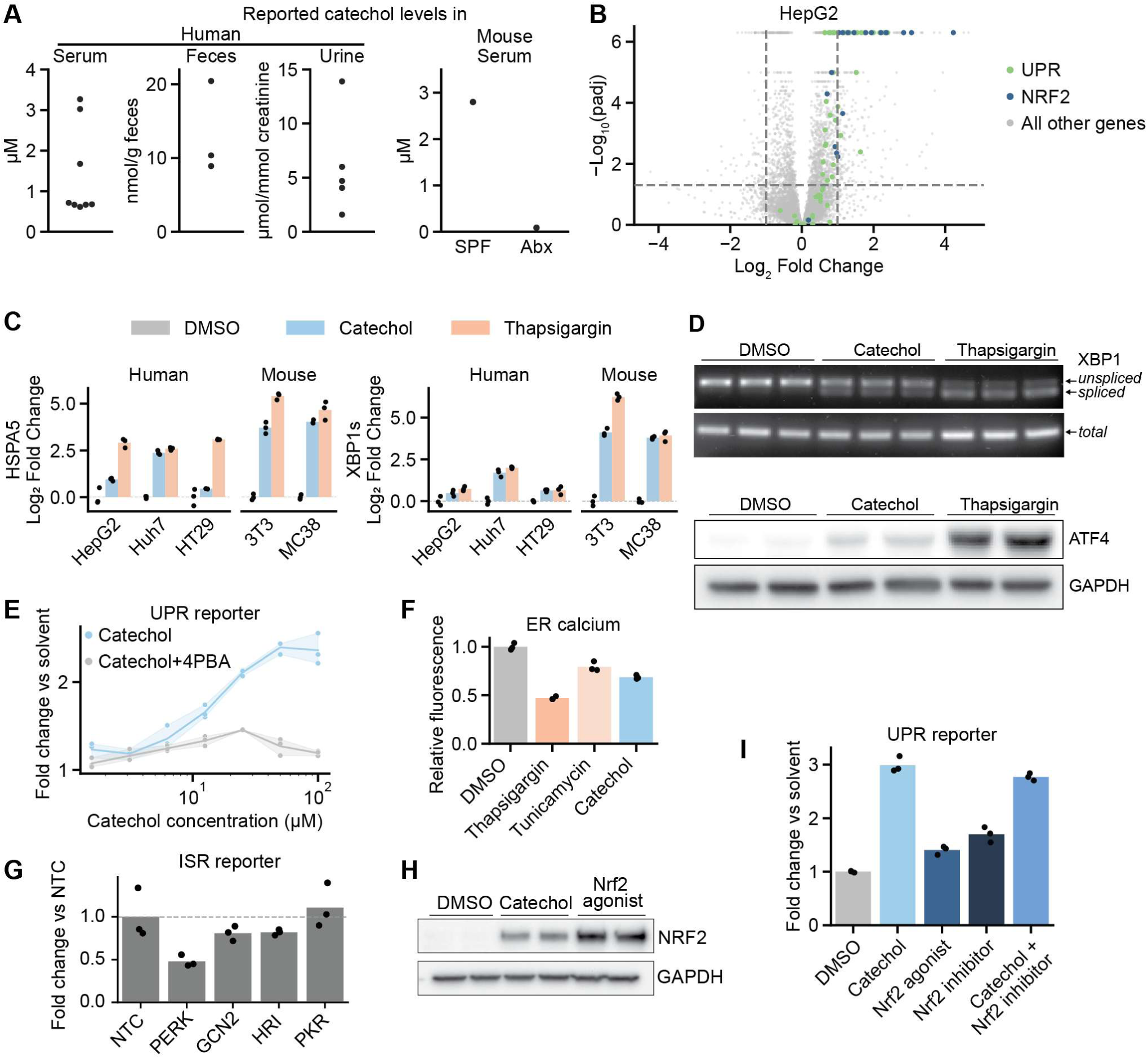
Catechol activates the UPR and NRF2. **A**: Catechol levels in human specimens as reported in HMDB^21^. Serum catechol levels in specific pathogen-free (SPF) and antibiotics-treated (Abx) mice, as reported previously^29^. **B**: Volcano plot of genes differentially expressed upon catechol treatment in HepG2 cells from Costco-seq data. Genes in the UPR and NRF2 modules are indicated. **C**: Catechol treatment (50 µM, 6 h) upregulates the UPR target gene *HSPA5* and splicing of *XBP1* in multiple human and mouse cell lines, as measured by RT-qPCR. Thapsigargin (5 nM) was used as a positive control. Data represent mean ± SD and individual values for *n* = 3 replicate treatments. **D**: Catechol treatment (100 µM, 5 h) induces splicing of XBP1 and translation of ATF4 as measured by semi-quantitative PCR and Western blot, respectively. Thapsigargin (500 nM) was used as a positive control. **E**: Co-treatment for 6 h with the chemical chaperone 4-phenylbutyric acid (4PBA) at 5 mM inhibited activation of a luciferase-based UPR reporter by catechol in HepG2 cells. Data represent mean with 95% CI and individual values for *n* = 3 replicate treatments. **F**: ER calcium levels, measured using MagFluo-4-AM, after 6 h treatment with catechol (100 µM) or the ER stress inducers thapsigargin (100 nM) and tunicamycin (10 µg/mL). Data represent mean and individual values for *n* = 3 replicate treatments. **G**: Activity of transcriptional reporter for the ISR in HepG2 CRISPRi cells expressing sgRNAs against the indicated ISR kinases or a non-targeting control (NTC) after treatment with catechol (50 µM). Data represent mean and individual values for *n* = 3 replicate treatments. Knockdown efficiency was measured by RT-qPCR (PERK: 88.4% knockdown, GCN2: 94.2% knockdown, HRI: 93.8% knockdown, PKR: 75.8% knockdown). **H**: Catechol treatment (100 µM, 4h) stabilizes NRF2, as measured by Western blot. The NRF2 agonist LH601A (100 µM) was used as a positive control. *n* = 2 replicate treatments. **I**: Activity of luciferase-based UPR reporter in HepG2 cells after treatment with catechol (100 µM) or Nrf2 agonist LH601A (100 µM) for 14 h. Pre-treatment with the Nrf2 inhibitor ML385 (10 µM) for 1 h did not affect UPR activation by catechol. Data represent mean and individual values for *n* = 3 replicate treatments.

To define structure-activity relationships for activation of the UPR, we examined UPR induction by all catechol-like compounds in our library. In our RNA-seq data, 3- and 4-methylcatechol activated the UPR, whereas other compounds bearing a catechol moiety, such as protocatechuic acid and pyrogallol, did not (**Figure 4C**). Evaluation of a larger panel of compounds for activation of a luciferase-based UPR reporter in HepG2 cells recapitulated this pattern (**Figure S5B**). All UPR-inducing compounds contained an ortho- or para-dihydroxybenzene structure, but additional substitution with a carboxylate or hydroxyl group abolished activity.

To determine if catechol activates the UPR through induction of ER stress or by direct activation of a UPR signaling pathway without ER stress, as some small molecules do^83,84^, we further characterized UPR activation by catechol. Treatment with catechol induced activation of multiple arms of the UPR, including splicing of XBP1 (IRE1 branch) and translation of ATF4 (PERK branch), consistent with the RNA-seq profile (**Figure 5D and S5C-D**). Catechol-induced UPR activity was ablated in the presence of 4-phenylbutyric acid (4PBA), a chemical chaperone that mitigates ER stress^85^ (**Figure 5E**). Treatment with catechol also led to a drop in calcium levels in the ER, a marker of ER stress^86^ to a similar extent as treatment with tunicamycin (**Figure 5F**). Finally, to confirm that activation of ATF4 signaling by catechol results specifically from activation of the UPR as opposed to additional activation of ISR kinases, we evaluated how CRISPR interference (CRISPRi)-mediated knockdown of the four ISR kinases affects activation of the ISR reporter by catechol. Knockdown of PERK (*EIF2AK3*), but not knockdown of HRI, GCN2, or PKR, reduced activation of the reporter by catechol (**Figure 5G and S5E**). Collectively, these data indicate that catechol activates the UPR by inducing ER stress.

The transcriptional response of cells to catechol also implicated activation of NRF2, including upregulation of genes involved in the xenobiotic and oxidative stress response^87^, consistent with the known redox activity of catechols^88^ (**Figure 5B)**. We confirmed that catechol increases NRF2 protein levels, consistent with stabilization and activation of NRF2 (**Figure 5H and S5F**). NRF2 activation has been reported to cause ER stress in select instances by inducing expression of ER-targeted proteins^89^, suggesting the possibility that catechol activates the UPR downstream of NRF2 activation. However, treatment with an inhibitor of NRF2 signaling did not inhibit activation of the UPR by catechol (**Figure 5I**). These results establish that catechol independently activates NRF2 signaling and UPR signaling in mammalian cells.

### Gut microbes efficiently convert protocatechuic acid into catechol

We next sought to define how microbial catechol production influences UPR signaling in an in vivo model. Addressing this question required a method to manipulate catechol production. Although catechol likely is a breakdown product of dietary compounds and several pathways for catechol production by gut bacteria had been proposed^90–95^, to the best of our knowledge, no pathway or precursor had been definitively identified.

In our efforts to detect catechol, we noticed that standard liquid chromatography–mass spectrometry (LC–MS) workflows have poor sensitivity for catechol and do not resolve catechol from the structural isomers resorcinol (1,3-dihydroxybenzene) and hydroquinone (1,4-dihydroxybenzene). We therefore optimized a method that incorporates dansylation, which resulted in high sensitivity for catechol and resolution from structural isomers (**Figure S6A**).

To identify a substrate for catechol production by gut bacteria, we assembled a panel of candidate compounds that contain catechol moieties and are found in the diet (**Figure S6B**), including polyphenols (cyanidin, catechin), tannic acid, gallic acid, and protocatechuic acid (PCA), incubated fecal slurries from specific pathogen-free (SPF) mice with these candidates under anaerobic conditions, and measured catechol production by LC–MS. PCA was efficiently converted to catechol under these conditions (**Figure 6A**). Multiple other candidate compounds yielded low but detectable levels of catechol, suggesting that they also serve as substrates for catechol production (**Figure 6A**).

**Figure 6.**
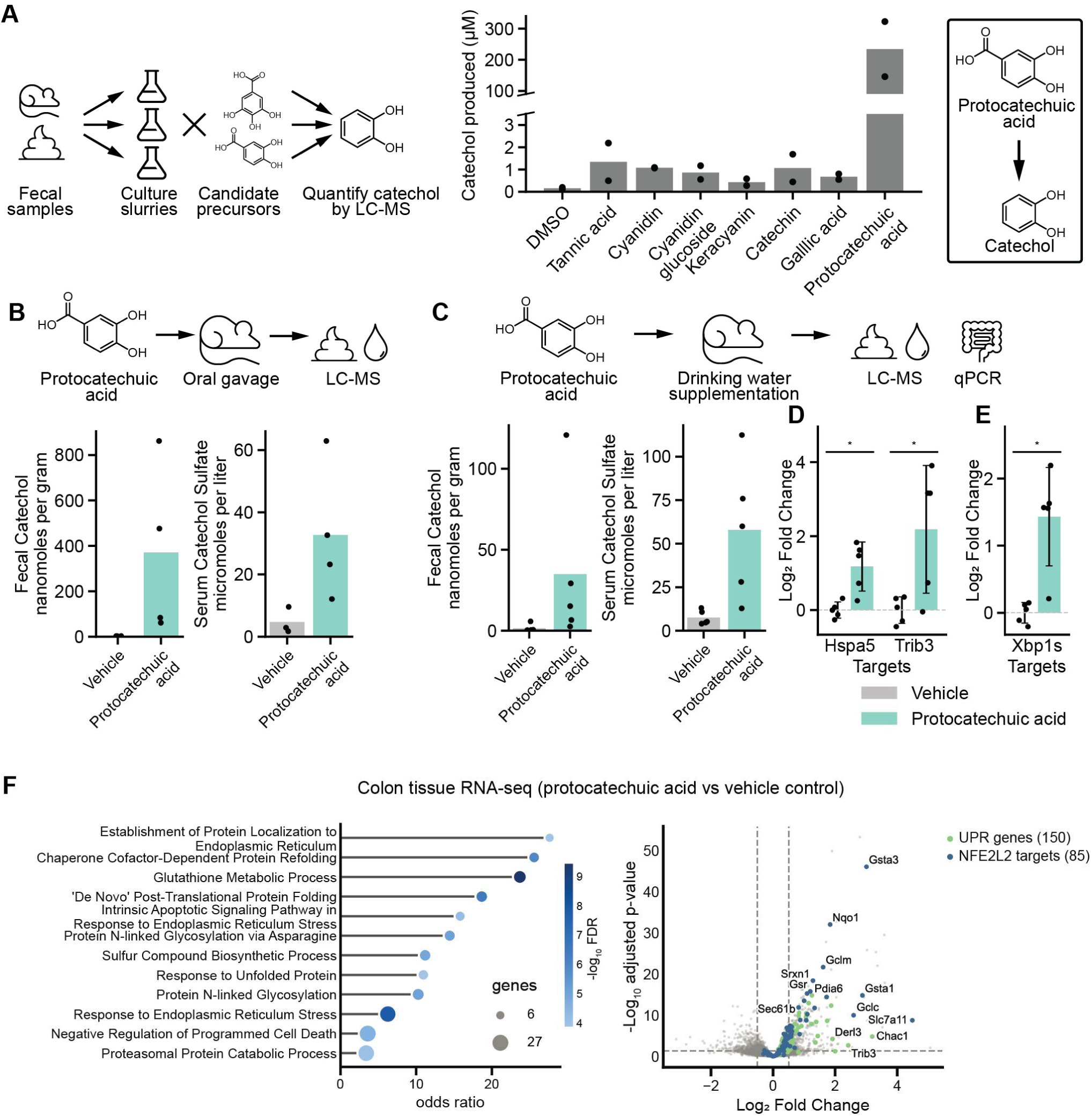
Elevated microbial production of catechol activates the UPR in vivo. **A:** LC–MS-based quantification of catechol in fecal slurries incubated anaerobically with 500 µM of indicated candidate precursors for 48 h. Catechol observed without bacteria in each condition was subtracted from the total. Data represent mean and individual values for *n* = 2 independent biological replicates. **B:** LC–MS-based quantification of catechol in feces and catechol sulfate in serum of mice 5 h after oral gavage of protocatechuic acid. Data represent mean and individual values for *n =* 3 (Vehicle) or *n* = 4 (Protocatechuic acid). **C**: LC–MS-based quantification of catechol in feces and catechol sulfate in serum of mice after 4 days of protocatechuic acid administration through drinking water. Data represent mean and individual values for *n =* 5 mice per condition. **D**: Expression levels of UPR target genes Hspa5 and Trib3 and **E**: levels of spliced Xbp1 in distal colon tissue of mice from (C), measured using RT-qPCR. Data represent mean ± SD and individual values for *n* = 5 mice per condition. **F**: Gene set enrichment analysis and volcano plot of genes differentially expressed in distal colon tissue of mice in (C). The GO Biological Process gene set was used for enrichment analysis. Genes corresponding to the UPR gene set and NFE2L2 (NRF2) target gene set are highlighted in the volcano plot.

We reasoned that administration of PCA to mice would be an excellent method to control catechol levels because of the efficient conversion of PCA to catechol and because PCA does not activate the UPR. Oral gavage of PCA to SPF C57BL/6 mice led to a 20-fold increase in catechol levels in feces and a 10-fold increase in catechol sulfate levels in serum (**Figure 6B**), consistent with increased production of catechol in the intestine followed by partial systemic absorption and sulfation in the liver. To enable continuous administration, we next supplemented PCA into drinking water, which similarly increased fecal catechol and serum catechol sulfate levels (**Figure 6C**). Mice that received PCA in drinking water had significantly increased expression of UPR target genes and spliced Xbp1 in colonic tissue compared to mice that received vehicle control, as measured by RT-qPCR (**Figure 6D-E**). RNA-seq of colon tissue of these mice further revealed broad upregulation of genes related to ER stress and of target genes of NRF2 (**Figure 6F**).

To confirm that induction of the UPR depends on microbial conversion of PCA to catechol, we next depleted gut bacteria with a previously reported 2-antibiotic cocktail (enrofloxacin + ampicillin, EA)^96^ that was more palatable to mice in our SPF facility than the commonly used VMNA cocktail. Mice administered EA in drinking water had a >30,000-fold reduction in microbial DNA in feces (**Figure S6C-D**), undetectable levels of catechol in feces and catechol sulfate in serum in the presence or absence of PCA (**Figure S6E**), and no evidence of UPR activation in the presence of PCA (**Figure S6F**). UPR activation in PCA-treated SPF mice was more modest in this experiment, but upregulation of multiple markers remained clearly detectable (**Figure S6F**). Collectively, these data demonstrate that microbial production of catechol is sufficient to induce stress responses in intestinal tissue of mice.

### Microbial catechol production is associated with inflammatory bowel disease

Finally, we sought to evaluate the role of microbial catechol production in human disease. We focused on IBD, for which ER stress is a well-characterized risk factor^16,97,98^. Hypomorphic mutations in several UPR components are genetic risk factors for IBD, and tissues of IBD patients have increased levels of ER stress markers^99,100^. In animal models, conditional deletion of UPR components in intestinal epithelial cells leads to spontaneous enteritis and increased susceptibility to dextran sodium sulfate (DSS)-induced colitis^100–102^, and conversely abrogation of ER stress via treatment with chemical chaperones that suppress protein folding stress protects from DSS-induced colitis^103^. Although multiple metabolomics datasets from cohorts of IBD patients have been reported, catechol was generally not resolved from structural isomers, precluding accurate quantification. We therefore focused on identifying gut bacterial enzymes that produce catechol to enable evaluation of associations at the metagenomic level.

Some bacterial protocatechuic acid decarboxylases (Pcd) had been previously characterized in pathogens and soil bacteria (*Klebsiella pneumoniae*^104^*, Sedimentibacter sp.*^105^, and *Enterobacter cloacae*^104^) as well as a gallic acid decarboxylase that can also decarboxylate PCA (LpdC from *Lactobacillus plantarum*)^93^. These enzymes all belong to the UbiD superfamily of enzymes, which catalyze non-oxidative decarboxylations of aromatic, acrylic, and heteroaromatic acids^106–108^. Using these references sequences as queries, we conducted a BLASTP search against the genomes of 1,045 gut bacterial type strains from the Joint Genome Institute (JGI) database^109^. This search identified 54 gut bacterial strains that encode a putative Pcd, including multiple abundant and prevalent species in the phylum Bacillota (**Figure S7A**). To confirm the ability of these strains to decarboxylate PCA, we tested three strains that encode a putative Pcd: *Blautia hydrogenotrophica* DSM 10507, *Enterocloster bolteae* ATCC BAA-613, and *Intestinibacter bartlettii* DSM 16795. All three efficiently produced catechol upon incubation with PCA, whereas a related strain that does not encode a candidate Pcd, *Lachnoclostridium symbiosum* WAL-14163, did not (**Figure 7A**). Expression of Pcds from these strains in *E. coli* K-12 MG1655 was sufficient to confer production of catechol upon incubation with PCA, confirming the activity of these Pcds (**Figure 7B**). To assess the prevalence and abundance of Pcd genes in the gut microbiome, we queried human metagenomic profiles from the Human Microbiome Project Inflammatory Bowel Disease Multi’omics Databases (HMP2 IBDMDB) cohort^45,110^ . Pcd genes were observed in 82.9% of samples (1,333 out of 1,607, **Figure 7C and S7B**). The distribution of Pcd in human metagenomes matched that in reference genomes (**Figure 7C**) and revealed that species from the pyhla Bacillota and Pseudomonadota contribute the most to Pcd abundance (**Figure 7C-D**). Thus, Pcd homologs are prevalent and abundant in human gut microbiomes and primarily carried by Bacillota species.

**Figure 7.**
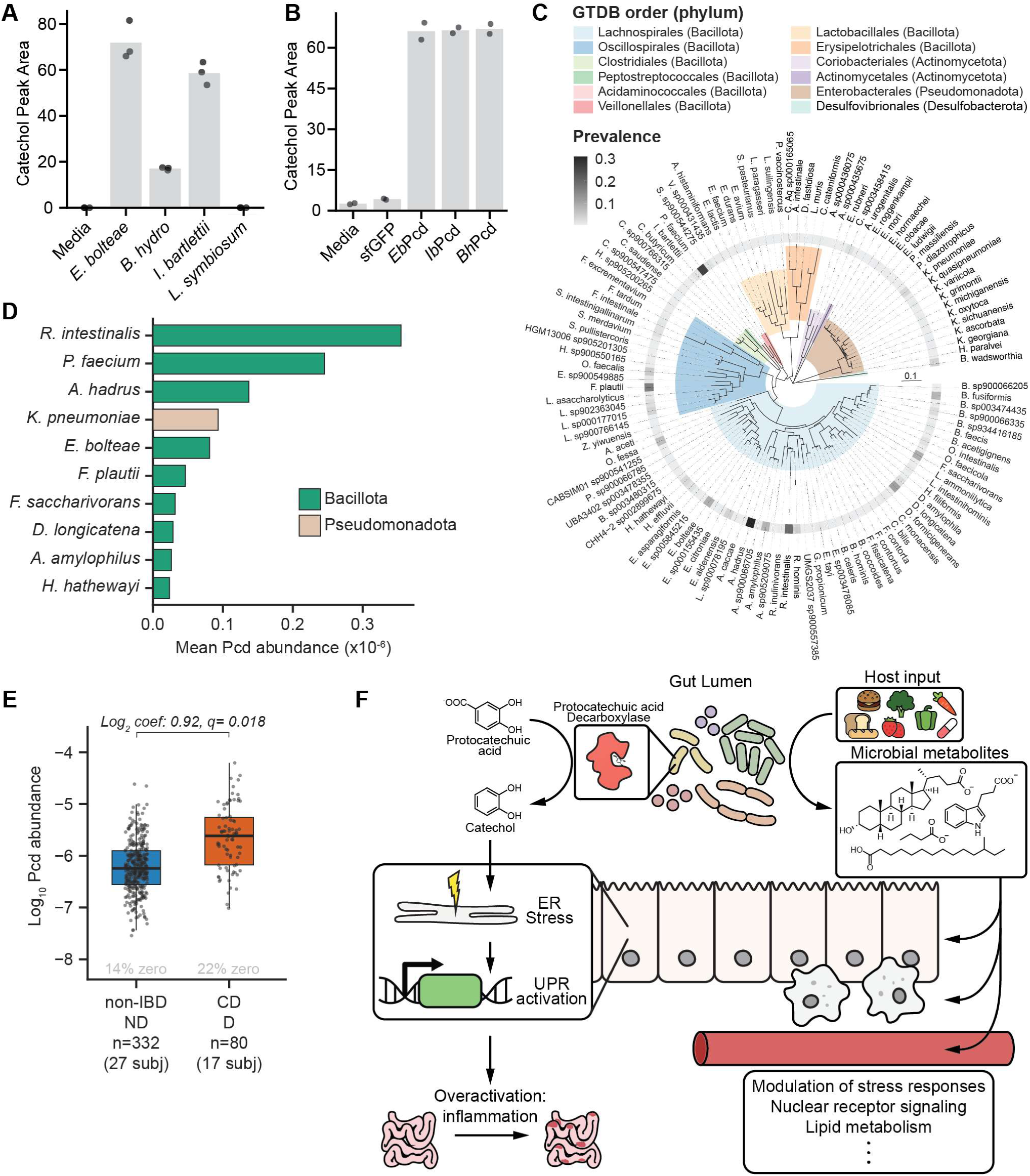
Abundance of a catechol-producing enzyme is associated with IBD. **A:** LC–MS-based quantification of catechol after 24 h incubation of native bacterial cultures with 250 µM PCA. Catechol peak area was normalized to ^13^C_6_-catechol internal standard (arbitrary units). Data represent mean and individual values for *n =* 3 independent colonies. **B:** LC–MS-based quantification of catechol after 24 h incubation of *E. coli* K-12 MG1655 expressing sfGFP (vector control), EbPcd (*E. bolteae* ATCC BAA-613), IbPcd (*I. bartlettii* DSM 16795), and BhPcd (*B. hydrogenotrophica* DSM 10507) in the presence of 250 µM PCA. Catechol peak area was normalized to ^13^C6-catechol internal standard (arbitrary units). Data represent mean and individual values for *n =* 2 independent colonies. **C:** Phylogenetic distribution of Pcd-encoding gut bacteria from human metagenomes. MetaPhlAn vOct22 SGB reference tree was pruned to the 114 SGB Pcd carriers from the HMP2 IBDMDB cohort. Clades are colored by GTDB R226 Order. Prevalence represents the fraction of all HMP2 IBDMDB samples in which the SGB with Pcd was detected. Scale bar, 0.1 substitutions per site. **D:** Species-level contributions to Pcd abundance across all samples in the HMP2 IBDMDB cohort. Bars show the mean taxon-stratified relative abundance of Pcd, summed across Pcd gene families within each species, for the top 10 species. Values are relative abundance and bars are colored by phylum. **E:** Log10 Pcd relative abundance in metagenomes from non-dysbiotic (ND) non-IBD controls and patients with CD and dysbiosis (D). Points are individual samples carrying Pcd. Boxes show the median and interquartile range (IQR), and whiskers extend to the most extreme point within 1.5 × IQR. The percentage of samples with zero Pcd abundance is shown for each group. Statistical analysis was performed using a linear mixed model and log2 coefficient and FDR-adjusted q-values are shown. **F:** Schematic representation of main findings of this work.

Finally, we investigated whether the abundance of Pcd is associated with IBD in the HMP2 cohort. The IBDMDB contains samples from subjects with Crohn’s disease (CD) or ulcerative colitis (UC) and from healthy controls (non-IBD), with samples classified as dysbiotic or non-dysbiotic. IBD entails alternating periods of active inflammation and remission, which are often accompanied by changes in taxonomic composition, or dysbiosis^110^. Dysbiosis has therefore been used as a proxy for disease activity^110^. Using differential abundance analyses, we found that Pcd genes were significantly more abundant in metagenomes from CD patients with dysbiosis compared to non-IBD controls (**Figure 7E**). This association remained significant after adjusting for the abundances of the top-20 Pcd-contributing species as covariates, suggesting the effect is not driven by the expansion of a few dominant Pcd-encoding species (**Figure S7C**). Pcd abundance was also significantly higher in CD patients with dysbiosis compared to CD patients without dysbiosis (**Figure S7D**). Pcd abundance did not differ significantly in UC patients, but the small number of samples from UC patients with dysbiosis in this dataset limits statistical power (**Figure S7D**). Together, these results are consistent with the hypothesis that elevated production of catechol by gut bacteria plays a role in driving inflammation in the context of IBD, particularly CD.

## Discussion

Our findings link the metabolic output of the gut microbiome to the activation of stress responses in the host, including the UPR, the ISR, and oxidative stress. A handful of microbial small molecules had been linked to activation of the UPR through targeted assays in cell models^44^, but the physiological roles of these effects had remained undefined. We arrived at this observation orthogonally. Using systematic transcriptomic screens in which modulation of stress responses was a hallmark signature, we uncovered a broad panel of molecules that modulate stress responses, and we demonstrated that elevated microbial production of a particularly prominent molecule, catechol, is sufficient to induce stress responses in vivo (**Figure 7F**). Activation of these responses is generally hormetic, with benefits from modest activation and negative effects from overactivation. For example, activation of the UPR is required for differentiation of Goblet cells and plasma cells^97,111–113^. Together with previous observations that germ-free and antibiotic-treated mice have fewer Goblet cells than SPF mice^113–115^, our findings therefore suggest the possibility that mammals rely on production of ER stress-inducing small molecules by gut microbes for development of the intestinal epithelium and potentially additional cell types. These beneficial effects may contribute to the reported health benefits of polyphenols, multiple metabolites of which we find to induce stress responses. Conversely, this reliance likely comes with the risk of inflammation when microbial production is too high, as evidenced by the association we find between elevated catechol production and active intestinal inflammation in predisposed individuals. More broadly, stress responses play central roles in numerous processes in mammals, including in pathogen defense in the intestine, regulation of central metabolism in the liver, and maintenance of neurons^16,76,116^. Our findings implicate modulation of stress responses as an important axis by which the microbiome influences these processes and enable precise experiments to mechanistically dissect this axis.

Catechol likely induces ER stress and NRF2 signaling as a consequence of its inherent chemical reactivity. Oxidation of catechols, spontaneously or by catechol oxidases, generates 1,2-orthoquinones, which readily form adducts with cysteine residues^117^ and can thereby activate NRF2, via reaction with cysteines in KEAP1, and induce ER stress, via reaction with cysteines in proteins with obligate disulfide bonds or in the active site of protein disulfide isomerases. Indeed, compounds containing catechol moieties, including catecholamines and polyphenols, have been linked to covalent modification of cysteine residues and induction of ER stress in cell models using chemical proteomics^118^. Our findings in mouse models further establish that catechol induces ER stress in vivo. These findings were enabled by our identification of a substrate and an enzyme for microbial catechol production, underscoring the importance of delineating metabolic pathways in gut bacteria. They also open the door to developing inhibitors for microbial catechol production, which would enable assessment of causality in humans, for example by measuring how inhibiting catechol production affects markers of ER stress in tissue biopsies, and in the future may be deployed to prevent production of catechol, for example in the context of IBD.

More broadly, our work establishes enabling resources and datasets for mechanistic interrogation of host-microbiome interactions. Our atlas of >1000 transcriptome-wide profiles induced by microbiome-derived small molecules nominates numerous additional activities of these small molecules (**Figure 7F**). We demonstrated that several responses occur at physiologically relevant concentrations and in vivo, motivating interrogation of additional effects, for example on regulation of lipid metabolism and immune responses. These findings also motivate further screens, in additional cell models, using Costco-seq or alternative technologies for high-content phenotyping, and using as chemical inputs our library, which we curated to be representative of the chemical output of the microbiome while remaining at an experimentally tractable scale, or expanded collections, based for example on recent discoveries of amino acid-conjugated microbial bile acids^119^. These types of efforts promise to uncover novel mechanisms by which the microbiome influences host biology.

## Materials and Methods

### EXPERIMENTAL MODEL AND STUDY PARTICIPANT DETAILS

#### CELL LINES

HepG2 cells were grown in EMEM (Corning #10009CV) supplemented with 10% (v/v) fetal bovine serum (FBS, GeminiBio #S12450) and antimicrobials (100 units/mL penicillin and 100 μg/mL streptomycin, Gibco #15140122). HEK293T, HT29, Huh7, MC38, and 3T3 cells were grown in in DMEM (Gibco #11965092) supplemented with FBS and antimicrobials. MC38 cells were a generous gift from Arlene Sharpe (Harvard Medical School). Huh7 cells were a generous gift from Arda Mizrak (Harvard Medical School). All other cell lines were purchased from ATCC. All cell lines were grown at 37°C in the presence of 5% CO_2_ on tissue culture-treated plates and routinely passaged by washing with phosphate buffered saline (Gibco #14190144) and detaching with Trypsin-EDTA (Gibco #25200056). All cell lines were periodically tested for Mycoplasma contamination using either the Mycoplasma PCR Detection Kit (Applied Biological Materials Inc) or the Universal Mycoplasma Detection Kit (ATCC).

#### PRIMARY MACROPHAGES

Leukapheresis collars were obtained from de-identified healthy human donors from Research Blood Components (Watertown, MA). Collection protocols were approved by the New England Independent Review Board. Peripheral blood mononuclear cells were purified using SepMate-50 tubes (StemCell Technologies #85450) filled with Ficoll-Paque Plus media (Cytiva #17144002). Remaining red blood cells were lysed by treatment with RBC Lysis Buffer (Invitrogen #00430054). Monocytes were enriched using the EasySep Human Monocyte Isolation Kit (StemCell Technologies #19359) and cultured in RPMI media (Gibco #22400089) supplemented with 10% heat-inactivated FBS in non-tissue culture-treated flasks. Monocytes were differentiated into macrophages by stimulation with 50 ng/mL MCSF (Biolegend #574804) for 7 days.

Macrophages were further activated into an M2 state by stimulation with 20 ng/mL IL4 (Biolegend #574002) for 2 days. M2 macrophages were detached using CellStripper (Corning #25056CI) and plated onto tissue culture-treated plates for experiments.

#### MICE

For all mouse experiments, 7-week-old female C57BL/6J mice were ordered from The Jackson Laboratory and housed for 2 weeks before experiments at the Veritas Science Center facility of the Harvard Center for Comparative Medicine, so that mice were 9 weeks old at the start of each experiment. All mice were used following animal care guidelines and protocols approved by the Harvard Medical Area Standing Committee on Animals (protocol #IS00003227-3).

#### INTRAPERITONEAL INJECTION

Nine-week-old mice (n = 4 per treatment) were injected intraperitoneally with 200 µL of PBS, catechol (90 mg/kg, Cayman #34791), or thapsigargin (0.6 mg/kg, Cayman #10522). After 6 h, fecal samples were collected from each mouse and sera were collected by submandibular bleed for metabolomics. Mice were then euthanized by CO₂ asphyxiation followed by cervical dislocation, and colon and liver tissues were dissected for transcriptional analysis.

#### PROTOCATECHUIC ACID ADMINISTRATION BY ORAL GAVAGE

Nine-week-old mice were gavaged with 200 µL of PBS containing 10% DMSO (n = 3) or 250 mg/kg protocatechuic acid (PCA, Cayman #14916) in PBS containing 10% DMSO (n = 4). After 5 h, fecal samples were collected from each mouse and serum samples were collected by submandibular bleed for metabolomics.

#### PROTOCATECHUIC ACID ADMINISTRATION IN DRINKING WATER

Nine-week-old mice (n = 5 per group) received control water (0.5 mg/mL sucralose (MilliporeSigma #1008940010), 50 mM NaCl) or PCA water (0.5 mg/mL sucralose, 50 mM PCA, 50 mM NaOH) for 4 days. Fecal samples were collected from each mouse, and serum was collected by cardiac puncture after CO₂ asphyxiation. Colon and liver tissues were dissected for transcriptional analysis.

#### ANTIBIOTIC TREATMENT

Initial fecal samples were collected from 9-week-old mice, which were then given control water (0.1 mM HCl; SPF) or water with antibiotics (4 mM HCl, 0.575 mg/mL enrofloxacin (ThermoFisher #AAJ6002306), 1 mg/mL ampicillin (ThermoFisher #BP17605); ABX) (n = 10 per treatment). After 8 days, fecal samples were collected from each mouse. The mice in each treatment were then divided into two subgroups (n = 5 per subgroup), which received the existing water supplemented with sucralose alone (vehicle) or sucralose and PCA for 4 days (days 8–12). This gave four water conditions: (1) SPF + vehicle: 0.1 mM HCl and 0.5 mg/mL sucralose; (2) SPF + PCA: 0.1 mM HCl, 0.5 mg/mL sucralose and 50 mM PCA; (3) ABX + vehicle: 4 mM HCl, 0.575 mg/mL enrofloxacin, 1 mg/mL ampicillin and 0.5 mg/mL sucralose; (4) ABX + PCA: 4 mM HCl, 0.575 mg/mL enrofloxacin, 1 mg/mL ampicillin, 0.5 mg/mL sucralose and 50 mM PCA. On day 12, fecal samples were collected from each mouse, and serum was collected by cardiac puncture after CO₂ asphyxiation. Distal colon and liver tissues were dissected for transcriptional analysis. Fecal bacterial load was quantified by 16S rRNA gene qPCR, and catechol and catechol sulfate levels were quantified by LC-MS.

#### BACTERIAL CULTURE

Culturing of human gut bacteria (*E. bolteae* ATCC BAA-613, *B. hydrogenotrophica* DSM 10507, and *I. bartlettii* DSM 16795, *L. symbiosum* WAL-14163) was performed in an anaerobic chamber (Coy Laboratory Products) containing a gas mixture of 5% hydrogen and 10% carbon dioxide balanced with nitrogen. Strains were streaked from glycerol stocks onto degassed tryptic soy agar (TSA) supplemented with 5% (v/v) horse blood (HemoStat DHB), 5 mg/mL L-Cysteine hydrochloride (MilliporeSigma #C1276), and 1 µg/ml Vitamin K3 (MilliporeSigma #M5625) and grown for 24-72 hours at 37°C. Single colony isolates were then used to inoculate degassed brain heart infusion (BHI, VWR #90003-032) media supplemented with 5 mg/L hemin and 5 mg/mL L-Cysteine hydrochloride for downstream experimentation.

*E. coli* HST08 Stellar competent cells (Takara #636763) were routinely grown aerobically at 37°C in liquid and on solid Luria–Bertani (LB) media supplemented with 100 µg/ml carbenicillin for plasmid cloning and maintenance. *E. coli* K-12 MG155 cells were used for heterologous expression of Pcd genes and PCA conversion assays published in this study.

#### BACTERIAL ENGINEERING

Putative Pcd genes were PCR-amplified from *E. bolteae* ATCC BAA-613, *B. hydrogenotrophica* DSM 10507, and *I. bartlettii* DSM 16795 using the species-specific primers listed in **Table S3**. Each amplicon was cloned into an arabinose-inducible pBAD vector (pBAD03) using Gibson Assembly Master Mix (NEB #E2611) and transformed into *E. coli* HST08 Stellar competent cells. Constructs were confirmed using Nanopore sequencing (Plasmidsaurus).

The resulting constructs were then transformed into chemically competent *E. coli* K-12 MG1655 and transformants were selected on LB plates containing 100 µg/ml carbenicillin and grown overnight at 37°C. For each replicate, single colonies were used to inoculate LB broth with 100 µg/ml carbenicillin, and cultures were grown overnight at 37°C for downstream experimentation.

### METHOD DETAILS

#### CURATION AND ASSEMBLY OF LIBRARY OF MICROBIOME-DERIVED SMALL MOLECULES

The main goals in curating the library of microbiome-derived small molecules were 1) to prioritize compounds that are strong candidates for mediating effects on host biology, and 2) to profile the chemical diversity of these compounds in a representative but not exhaustive manner to maintain experimental tractability. Priorities included compounds that have been detected at high absolute concentrations in human or murine biospecimens (blood, feces, urine), compounds that are prevalent in the human population, and compounds for which variations in abundance had been linked to disease. We curated a list of candidate compounds from metabolomics databases and datasets and previous publications (**Table S1**)^18–57^. We placed particular emphasis on products of bacterial energy metabolism, such as catabolites of carbohydrates, aromatic and non-aromatic amino acids, dietary phytochemicals (polyphenols, alkaloids, terpenes, lignans, glucosinolates), nucleotides, sterols, bilirubin, bile acids, and select pharmaceuticals. Owing to the relatively low ATP yield of anaerobic metabolism, many of these compounds are produced in high quantities. We also included compounds for which concentrations have not been reported but that are predicted products of catabolism, for example from breakdown of phytochemicals or pharmaceuticals. Finally, we included products of biosynthetic pathways that are produced by many different bacterial species and therefore present in large quantities, particularly bacterial fatty acids, sphingolipids, and envelope components. Where appropriate, substrates (e.g. primary bile acids) or chemically related host-derived compounds (e.g. sphingolipids) were included. The list of compounds was subset to ones that were commercially available.

The physical library of small molecules was assembled in 96-well plates from commercially available chemical stocks, excluding bile acids, which were handled separately as outlined below. For all plates, columns 1 and 12 were kept empty to mitigate evaporation effects in corner wells. All plates contained at least two independent wells of all solvent controls used on that plate. For each plate, wells used by solvent controls were randomized to wells in rows B-G. A subset of the library containing ∼140 compounds pre-dissolved in DMSO and aliquoted in 96-well Matrix tube racks (distributed over three plates, 250 µL per well) was assembled by Cayman Chemical (catalog number 36305). Most compounds were dissolved at a stock concentration of 10 mM such that a 1:100 dilution onto cells results in treatment at 100 µM, a concentration at the upper end of physiological concentrations for most molecules; a panel of short-chain fatty acids was included at a second concentration of 0.1–1 (treatment at 1–10 mM) M. Additional compounds were procured individually, weighed out in Eppendorf tubes, dissolved in corresponding solvents at the stock concentrations listed in **Table S1**, and frozen at –80°C until use. Tubes of corresponding solvent controls were handled equivalently. The individually prepared compound solutions and solvent controls and the stock plates from Cayman Chemical were transferred to the ICCB-Longwood Screening Facility at Harvard Medical School for final assembly and aliquoting. 250 µL of each individually prepared stock was transferred into an empty well of the Cayman stock plates (plates 1-3) or into an empty well of a Nunc 96-well round bottom polypropylene plate (additional plates) using a Tecan Evo75 robotic liquid handler. Solvent controls were incorporated for additional plates in the same manner. Each assembled plate was aliquoted into 50 replicate plates of 5 µL per well using an Agilent Bravo automated liquid handling platform in Nunc™ 96-Well Polypropylene Sample Processing & Storage Microplates (ThermoFisher #267245). Plates were heat-sealed and stored at –80°C in closed boxes with desiccant packs.

Bile acids were handled and stored separately to prevent leaching of plastic components. Bile acids were procured as solid stocks, dissolved in DMSO, aliquoted in glass vessels (Supelco #29651-U), and stored at –80°C. Aliquots of DMSO were stored equivalently.

For experiments, individual plates of the library and tubes of bile acids were thawed. Bile acids were integrated based on predefined plate layouts. Any unused volume was discarded.

#### COSTCO-SEQ HIGH-THROUGHPUT RNA-SEQ

For metabolite library screens, cells were seeded in 96-well plates at 30,000-40,000 cells per well in 80 µL of culture media 12-16 h before treatment. Plates containing 5 µL of pre-aliquoted metabolites were thawed and diluted with 95 µL of culture media.

Additional metabolites and control compounds were similarly diluted and added to the metabolite plates. 20 µL of diluted metabolite was added to the cells and incubated for 14 h. Three biological replicates were treated for generation of COSTCO-seq libraries (detailed below). To reduce systematic positional effects due to particular barcode combinations or barcode hopping, each replicate was oriented differently from the others. Metabolites were re-arranged into 8×8 grids. One replicate was transferred directly onto cells without a change in orientation. One replicate was rotated ninety-degrees before addition to cells. The final replicate was transferred in a staggered pattern in which rows were sequentially offset by one column. Two additional replicates were treated for determination of cell viability using the Celltiter Glo assay system (Promega #G7570) according to manufacturer instructions and measured on a Perkin Elmer EnSight plate reader.

For generation of Costco-seq libraries, treated cells in 96-well tissue culture plates were washed once with 100 µL PBS and lysed in 10 µL Lysis Buffer (Takara #635013) with Yellow Dye (ThermoFisher #R1381). 2.5 µL of lysate was mixed with 2.5 µL of indexed fragmentation buffer (0.5 µL 1M Tris-HCl pH8.3 (Bioworld #401211132), 0.75 µL 1M KCl (Invitrogen #AM9640G), 0.2 µL 500mM MgCl2 (Invitrogen #AM9530G), 0.4 µL 25 mM dNTP mix (ThermoFisher #R1121), 0.4 µL 100 mM dCTP (ThermoFisher #R0151), 0.25 µL 20 µM indexed oligo-dT) in a 384-well PCR plate. RNA was fragmented by incubation at 80°C for 5 min then transferred to ice. 5 µL of indexed RT buffer (1.95 µL 5M Betaine (ThermoFisher J77507.VCR), 1.0 µL 100 mM DTT (NEB #M0368), 0.5 µL 20X SUPERase-IN RNase inhibitor (Invitrogen #AM2696), 0.5 µL Protoscript (NEB #M0368), 1.0 µL 20 µM indexed template-switching oligo (TSO), 0.05 µL 200X Blue Dye (BioRad #1725555)) was added to each well. Reverse transcription was performed at 42°C for 60 min followed by enzyme inactivation at 85°C for 5 min. Each replicate was pooled separately and cDNA purified using AMPure XP SPRI beads (Beckman Coulter #A63881). Remaining primers were removed by digestion with ExoI (NEB #M0293) and RNaseH (Takara #2150B) in NEBuffer2 (NEB #B7002) for 30 min at 37°C followed by enzyme inactivation at 80°C for 20 min. cDNA was again purified using AMPure XP beads. For select optimization experiments, cDNA was quantified by qPCR using adapter specific primers (oNM1573-CAAGCAGAAGACGGCATACGA, oNM1574-CTACACGACGCTCTTCCGATCT) with PowerUp Sybr Green Master Mix (Applied Biosystems #A25741) in a QuantStudio 6 Pro qPCR machine. Cq values were determined using the Design and Analysis software package (v3.1.0, Applied Biosystems).

Sequencing libraries were generated by PCR with Kapa HiFi Hot Start Master Mix (Roche #KK2602) with 2 µM of P7 primer and 2 µM of indexed P5 primer. Libraries were purified and concentrated by two rounds of AMPure XP beads. A detailed protocol is available in **File S1**. Libraries were sequenced on Illumina NextSeq-2000 or NovaSeq-X instruments with 15% PhiX (Illumina #FC1103002). Read 1 was set to 120 cycles with Index 1 and Index 2 each set to 8 cycles. All primers used for Costco-seq were synthesized by Integrated DNA Technologies and the sequences are available in **Table S4**.

#### COLLIBRI 3’-SEQ

To compare Costco-seq to a commercially available medium-throughput bulk RNA-seq method, HepG2 cells were treated with selected control compounds for 24 h. Cells treated in 96-well plates were used to generate Costco-seq libraries as above. Cells treated in 24-well plates had total RNA extracted using the Zymo Direct-zol RNA miniprep kit (Zymo Research #11-330) as per the manufacturer’s instructions. 450 ng of total RNA from each sample was used as input to the Collibri 3’ mRNA Library Prep Kit (Invitrogen #A38110024), and sequencing libraries were generated according to the manufacturer’s instructions.

#### WESTERN BLOTTING

Cells were lysed using 1X RIPA buffer (MilliporeSigma #20-188) supplemented with a protease inhibitor cocktail (MilliporeSigma #P8340). Protein concentration was determined using the Pierce™ BCA Protein Assay Kits (ThermoFisher #23225) and normalized. Protein samples were boiled in Laemmli Sample Buffer (BioRad #1610747) supplemented with 2-mercaptoethanol and ∼20 µg of protein was separated on a 10% TGX gel (BioRad #4561036) with the Color Prestained Protein Standard (NEB #P7719S). Proteins were transferred to a PVDF membrane (ThermoFisher #88518) using wet transfer electrophoresis. Membranes were blocked in 5% non-fat milk in TBST and probed with appropriate primary (ATF4: #11815, NRF2: #12721, GAPDH: #5174, Cell Signaling Technology) and secondary antibodies (anti-rabbit horseradish peroxidase-conjugated secondary antibody #7074, Cell Signaling Technology). The membrane was incubated in Clarity Max Western ECL Blotting Substrate (BioRad, #1705062) and proteins bound by both primary and secondary antibodies were visualized by chemiluminescence on a ChemiDoc gel imaging system (BioRad) and quantified in ImageJ using the Band/Peak Quantification Tool^120^.

#### RNA EXTRACTION, RT-PCR, RT-qPCR

Tissue samples were homogenized in 1.6 mL of Tri reagent (Zymo Research, #R2050) using soft-tissue homogenizing ceramic bead tubes (Revvity #19-627) and a Retsch MM400 bead mill. Liver samples were homogenized for one 10-minute cycle at 30 Hz, whereas intestinal samples were homogenized for two consecutive 10-minute cycles at 30 Hz.

Total RNA was extracted using the Direct-zol RNA miniprep kit (Zymo Research, #11-330) or the Luna Cell Lysis Module (NEB #E3032) as per the manufacturer’s instructions. RT-qPCR analysis was conducted using the Luna® Universal One-Step RT-qPCR Kit (NEB #E3005) on an Applied Biosystems QuantStudio 6 Pro qPCR machine. Cq values were determined using the Design and Analysis software package (v3.1.0, Applied Biosystems). The input RNA per reaction was 20 ng. Fold change values were calculated using the 2^−ΔΔCt^ method, with β-actin as the housekeeping gene. RT-qPCR oligos used in this study are listed in **Table S3**.

For analysis of XBP1 splicing, 200 ng of total RNA was reverse transcribed using SmartScribe reverse transcriptase (Takara #639536) in a 10 µL reaction with oligo-dT primer (Invitrogen #18418020) according to manufacturer instructions. 1 µL of cDNA was mixed with primers that spanned the XBP1 splice site (oSM021-ggtctgctgagtccgcagca, oSM022-aAgggaggcTggtaaggaac) or a downstream exon (oSM019-tgaaaaacagagtagcagcTcaga, oSM023-CCCAAGCGCTGTCTTAACTC)^121^ and 29 cycles of PCR were performed with Quick-Load Taq 2X Master Mix (NEB #M0271) according to manufacturer instructions. PCR products were separated on a 2.5% Tris-acetate-EDTA agarose gel with a Low Molecular Weight DNA Ladder (NEB #N3233) and stained with Sybr-Safe (Invitrogen #S33102). Bands were visualized with a ChemiDoc gel imaging system (BioRad) and quantified in ImageJ using the Band/Peak Quantification Tool^120^.

For select experiments, total RNA from colon tissue was sent to Plasmidsaurus, for library preparation, sequencing, and alignment. The gene-count table was further analyzed by pyDESeq2^122^ v.0.5.4 to identify differentially expressed genes.

#### CELLULAR ASSAYS

Dual-luciferase reporter plasmids were cloned into a previously published backbone^123^ that incorporates a Firefly luciferase gene under control of a target transcription factor binding site and a Renilla luciferase gene co-translated with EGFP constitutively expressed. The SREBP reporter contains 7 copies of the Sterol Regulatory Element (SRE) (ATCACCCCAC)^124^ that was synthesized and cloned upstream of a minimal promoter. The UPR reporter contains 5 copies of the Unfolded Protein Response Element (UPRE) that was subcloned from pBA407 (Addgene #85970)^125^ upstream of a minimal promoter. The ISR reporter contains the 5’ untranslated region and N-terminus of ATF4 subcloned from pLVX-ATF4-mScarlet-NLS (Addgene #115969)^126^ downstream of a constitutive promoter and in-frame with the Firefly luciferase gene.

Dual-luciferase reporter plasmids were co-transfected with packaging plasmids (for expression of VSV-G, Gag/Pol, Rev, and Tat) using TransIT-LT1 Transfection Reagent (Mirus Bio #2304) into HEK293T cells. Viral supernatant was harvested two days post transfection and filtered through 0.44 µM polyethersulfone (PES) filters or frozen at –80°C before transduction. HepG2 or HT29 cells were transduced with lentivirus at low multiplicities of infection. Polyclonal populations of GFP+ cells were selected using fluorescence-activated cell sorting on a FACSAria II Cell Sorter (BD Biosciences). Dual-luciferase assays were performed with the Dual-Glo Luciferase assay system (Promega #E2980) and measured on a Perkin Elmer EnSight plate reader.

To measure endoplasmic reticulum specific calcium levels, cells were incubated in staining buffer (Hank’s Balanced Salt Solution (HBSS, Gibco #14175095), 20 mM HEPES (Gibco #15630080), 3 µM Mag-Fluo-4 AM Ester (Biotium #50048), 0.06% pluronic F127 (Biotium #59004)) for 45 min, then washed in HBSS, and the fluorescence measured on a Perkin Elmer EnSight plate reader (495 nm excitation, 515 nm emission).

The following compounds and inhibitors were obtained for cellular assays: thapsigargin (Cayman #10522), alvespimycin (Cayman #11036), phorbol-12-myristate 13 acetate (Cayman #10008014), vorinostat (Cayman #10009929), myristic acid (Cayman #13351), pentadecanoic acid (Cayman #17399), 12-methyl myristic acid (Cayman #24817), 13-methyl myristic acid (Cayman #24811), palmitic acid (Cayman #10006627), heptadecanoic acid (Cayman #19722), 14-methyl palmitic acid (Cayman #24820), 15-methyl palmitic acid (Cayman #24814), stearic acid (Cayman # 10011298), nonadecanoic acid (Cayman #19723), 16-methyl stearic acid (Cayman #36476), 17-methyl stearic acid (Cayman #26766), catechol (Cayman #34791), isoallolithocholic acid (Cayman #29542), 3-oxoallolithocholic acid (Steraloids #C0740), 3-oxo-delta-4-lithocholic acid (Steraloids #C2270), trans-resveratrol (Cayman #70675), 2S-eriodictyol (Cayman #26803), sesamin (Cayman #70310), 4-phenylbutyic acid (Cayman #11323), tunicamycin (MilliporeSigma #T7765), LH601A (MedChemExpress #HY110258), ML385 (MedChemExpress #HY100523), cholenic acid (Cayman #29543), isolithocholic acid (Toronto Research Chemicals #H824865), apigenin (Cayman #10010275), genistein (Cayman #10005167), 3-methylcatechol (MilliporeSigma #M34006), 4-methylcatechol (Cayman #36429), hydroquinone (MilliporeSigma #H9003), quercetin (Cayman #10005169), lithocholic acid (MilliporeSigma #L6250), sesamolin (Cayman #11754), histinidol (MilliporeSigma #H6647), oligomycin A (Cayman #11342), resorcinol (MilliporeSigma #R5645), 3-aminocatechol (Cayman #36366), 4-aminocatechol (Toronto Research Chemicals #A603284), guaiacol (Cayman #70430), 3-methoxycatechol (Cayman #36535), 4-methoxycatechol (MedChemExpress #CS0160866), phenol (MilliporeSigma #242322), o-cresol (Aladdin Scientific #C108234), p-cresol (MilliporeSigma #C85751), pyrogallol (MilliporeSigma #P0381), 1,2,4-benzenetriol (Aladdin Scientific #B107437), salicylic acid (ThermoFisher #A12253), 2,3-dihydroxy benzoic acid (MilliporeSigma #126209), protocatechuic acid (Cayman #14916), gallic acid (Cayman #11846), catechol sulfate (MilliporeSigma #SMB00935).

#### CRISPRi-MEDIATED KNOCKDOWN

The HepG2 ISR reporter CRISPRi cells were constructed in the background of a previously described HepG2 CRISPRi cell line^127^ stably expressing Zim3-dCas9-P2A-mCherry under the control of the EF1α promoter. The dual-luciferase ISR reporter plasmid was packaged into lentivirus, transduced into HepG2 CRISPRi cells, and selected as described above.

Guides for each ISR kinase (PERK, GCN2, HRI, and PKR) were cloned into pCRISPRia-v2 (Addgene #84832)^128^ and packaged into lentivirus as described previously^123^. All sgRNA sequences used are listed in **Table S3**. HepG2 ISR reporter CRISPRi cells were seeded and transduced with the sgRNA of interest at MOI < 1.

Transduced cells were then allowed to grow and selected with 2 µg/mL puromycin until the population of BFP+ cells was ≥98%. Knockdown was allowed to occur for 10-24 days before cells were treated with 50 µM catechol, 1.5 nM oligomycin A, 5 nM thapsigargin, or 750 µM L-Histidinol dihydrochloride (Sigma #H6647) for 14 h, and ISR reporter luciferase activity was measured with the Dual-Glo Luciferase assay system. To calculate the level of knockdown, RNA was extracted and mRNA levels of the ISR kinase of interest were determined by RT-qPCR as described above. All RT-qPCR primers used are listed in **Table S3**.

#### FECAL SLURRY ASSAYS

Stool was collected from twelve-week-old mice (n = 4), pooled, and immediately moved into an anaerobic chamber. Degassed PBS was added to 5 mg/mL. Samples were vortexed until homogenous and then centrifuged at 300 x g to settle debris. The supernatant was transferred to culture tubes and individual replicates were supplemented with 500 µM tannic acid (Cayman #21421), cyanidin (Cayman #14803), cyanidin-3-O-glucoside (Cayman #16406), keracyanin (Cayman #15778), catechin (Cayman #70940), gallic acid (Cayman #11846), and protocatechuic acid (Cayman #14916) and incubated anaerobically at 37°C for 48 h.

#### ASSAYS FOR CONVERSION OF PROTOCATECHUIC ACID TO CATECHOL IN MONOCULTURES

Overnight cultures of anaerobic bacteria were measured at OD600 using an Epoch2 spectrophotometer (BioTek Instruments). Overnight cultures of aerobic bacteria were measured at OD600 using a Nanodrop One Spectrophotometer (Thermo Scientific). Cultures were then normalized to a final OD600 of 0.05 in fresh culture tubes. *E. bolteae* ATCC BAA-613, *B. hydrogenotrophica* DSM 10507, and *I. bartlettii* DSM 16795 cultures were incubated with 250 µM PCA. *E. coli* K-12 MG1655 transformant cultures were incubated with 250 µM PCA, 0.2% L-arabinose, and 100 µg/mL carbenicillin to induce Pcd expression. All bacterial cultures were incubated at 37°C for 24 h.

#### METABOLITE EXTRACTION AND LC–MS

Stool samples were suspended in 80% MS grade methanol (ThermoFisher #047192.K2) at a concentration of 50 mg/mL. Samples were then homogenized with chrome steel disruption beads (ThermoFisher #50-136-7618), vortexed at max-speed for 10-20 min, and centrifuged at 16,000 x g for 10 minutes at 4°C to pellet debris. For serum, whole blood was allowed to clot at room temperature for 10 minutes and then centrifuged at 1000 x g for 10 minutes at 4°C to separate serum from the clotted fraction. For bacterial cultures, cells were pelleted at 16,000 x g for 10 minutes at 4°C.

For all metabolite extractions, supernatants of prepared samples were added to microcentrifuge tubes containing MS grade methanol and 1 µM 13C6-catechol internal standard (Toronto Research Chemicals #C215177) at a ratio of 1:3. Tubes were vortexed for 1 minute and incubated at –20°C for 30 mins and then centrifuged 16,000 x g for 10 minutes at 4°C to pellet proteins. Samples were then dried down using a vacufuge (Eppendorf) and either stored at –80°C or immediately derivatized and run on LC–MS.

All extracted metabolites were derivatized using dansyl chloride (Sigma #39220). Dried down metabolites were resuspended in 193 mM carbonate buffer (193 mM Na_2_CO_3_, 193 mM NaHCO_3_) and incubated with 50 mM dansyl chloride at 40°C for 45 minutes. The dansylation reaction was quenched by adding 250 mM NaOH and incubating at 40°C for 10 minutes. Finally, 425 mM formic acid was added to consume excess NaOH. Samples were then centrifuged at 16,000 x g for 10 minutes and then transferred to MS vials (MilliporeSigma #29391-U) and immediately run on LC–MS.

Target compounds were detected by liquid chromatography–mass spectrometry using a Thermo Vanquish – Exploris 240 LCMS system. Samples were injected and separated on a Waters HSS T3 C18 2.1 x 100 mm column using 0.1% formic acid (A) and acetonitrile with 0.1% formic acid (B) as liquid phases and a gradient from 40% to 98% B over 2 minutes followed by a 6 minute 98% B hold and re-equilibration steps at 0.3 mL/min and 40 °C. Analytes were detected in electrospray ionization in positive detection mode over a scan range from 300-900 m/z.

Mass-spec RAW files were converted to mzML files using Proteowizard msconvert^129^ v4. Centroided peak areas of select metabolites were quantified with a custom Python pipeline using pyOpenMS^130^ v.3.5.0 with a mass tolerance of ±10 parts per million. Absolute quantifications were obtained by comparison to commercially available standards. For catechol, a 13C6-catechol standard (Toronto Research Chemicals #C215177) was spiked-in (except for fecal slurry experiment where an external standard was used). For catechol sulfate, a commercial standard (MilliporeSigma #SMB00935) was run during the same mass-spec session.

#### FECAL DNA ISOLATION AND 16S QUANTIFICATION

Microbial DNA was isolated from mouse fecal pellets using the PowerFecal Pro DNA kit (Qiagen #51804) according to manufacturer instructions. 16S copies were quantified by qPCR using universal 16S primers^131^ (oNM2029-TCCTACGGGAGGCAGCAGT and oNM2030-GGACTACCAGGGTATCTAATCCTGTT) with PowerUp Master Mix (Applied Biosystems #A25741) in a QuantStudio 6 Pro qPCR machine. Cq values were determined using the Design and Analysis software package (v3.1.0, Applied Biosystems). A dilution series of 16S plasmid standard (Addgene #218519)^132^ was used to calculate absolute 16S copies per milligram of input feces.

#### PCD BIOINFORMATICS

Protocatechuic acid decarboxylase (Pcd) sequences from *Sedimentibacter sp.* (UniParc ID: UPI0028972A0D), *Klebsiella pneumoniae* (UniParc ID: UPI0001927B55), *Enterobacter cloacae* (UPI000172CF60) and a gallic acid decarboxylase sequence from *Lactiplantibacillus plantarum* (UniParc ID: UPI00000110E5) were used to search a custom database of genomes containing representative type strains found in the microbiome with deposited genomes on Integrated Microbial Genomes and Microbiomes hosted by the Joint Genome Institute (BLASTP, E-value cutoff = 1e^-5^)^109^. Strains with at least one high confidence hit (≥50% sequence identity and ≥90% query coverage) were then input into NCBI Common Tree.

For the evaluation of Pcd in human metagenomes, three validated Pcd sequences from *Enterocloster bolteae* ATCC BAA-613 (RefSeq ID: ZP_02088604.1), *Blautia hydrogenotrophica* DSM 10507 (RefSeq ID: ZP_03781730.1), and *Intestinibacter bartlettii* DSM 16795 (RefSeq ID: ZP_02210910.1), along with the four original reference Pcd sequences were used to search the ChocoPhlAn database (tBLASTn, E-value cutoff: 1e^-3^). This resulted in 1,096 high confidence hits (≥50% sequence identity, ≥80% query coverage, ≥80% subject coverage), which were then mapped to 579 unique UniRef90/UniClust90 gene families. To assess hit specificity, we used two decoy UbiD-family decarboxylases from *Escherichia coli* K-12 (RefSeq ID: NP_418285.1) and *Lachnoclostridium symbiosum* (RefSeq ID: WP_118008117.1) that lack protocatechuic acid decarboxylase activity and ran them through the same pipeline. The decoy hits separated cleanly from the validated Pcd hits, separating putative Pcd homologs from other UbiD-family decarboxylases.

Pcd homologs were then quantified in samples from the Human Microbiome Project Inflammatory Bowel Disease Multi’omics Databases (HMP2 IBDMDB) cohort. The HMP2 IBDMDB is a longitudinal cohort containing 1,638 stool metagenomes from 130 participants with CD (n=65), UC (n=38), and non-IBD controls (n=27) followed for up to 1 year. Taxonomic profiles were generated with MetaPhlAn^133^ v4.0.6 using the mpa_vOct22_CHOCOPhlAnSGB_202403 database^134^, and functional profiles were generated with HUMAnN v4.0.alpha.1. We identified 81 Pcd gene families carried across 114 species-level genome bins (SGB). Gene families are quantified in RPK (reads per kilobase) and normalized for sample sequencing depth to yield relative abundance (sum = 1). For each sample, Pcd abundance was calculated as the sum of the community-level (unstratified) relative abundance of all Pcd gene family rows. To determine species-level contributions, taxon-stratified relative abundance was summed across Pcd gene families within each SGB for every sample. SGBs were mapped to GTDB R226 lineages, and the MetaPhlAn vOct22 SGB reference tree was pruned to the 114 carriers and annotated by Pcd prevalence across the HMP2 IBDMDB cohort.

Aggregate Pcd abundance was log_2_ transformed and tested using MaAsLin3 v1.5.3 on the 1,607 samples with complete covariate data. Separate prevalence and abundance models were fit as:

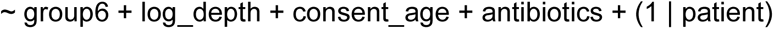

Dysbiosis status (dysbiotic or non-dysbiotic) and diagnosis (non-IBD, CD, UC) were encoded as a single six-level factor (group6), which served as the primary fixed effect, with non-dysbiotic non-IBD as the reference state. The effect of carrier abundance was assessed by refitting the model with log_10_ summed MetaPhlAn abundance of the top 20 and of all 114 carrier SGBs (pseudocount 1 × 10^-7^) as an additional covariate. To assess the effect of dysbiosis within each diagnosis, we recoded the model as:

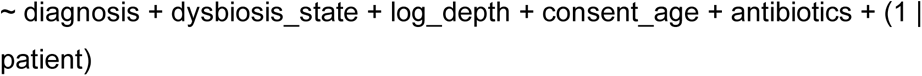

Dysbiosis status was encoded as four levels (non-dysbiotic, dysbiotic CD, dysbiotic_UC, or dysbiotic non-IBD), with non-dysbiotic as the reference state. The fit is the identical to the group6 model, but the dysbiosis coefficients compare dysbiotic and non-dysbiotic samples within each diagnosis. For both models, sequencing depth, consent age, antibiotic exposure were included as covariates. A per-subject random effect was used to control for repeated measurements. Results are reported as Benjamini-Hochberg FDR-adjusted q-values computed across the model coefficients, with significance at q < 0.10.

Analyses used: R 4.6.0 (MaAsLin3 1.5.3, lme4 2.0-1); figures used ggplot2 4.0.3, ggtree 4.2.0, ggtreeExtra 1.22.1, ggnewscale 0.5.2, patchwork 1.3.2 and svglite 2.2.2.

### QUANTIFICATION AND STATISTICAL ANALYSIS

#### RNA-seq data processing, alignment, and quantification of differential expression

Following Illumina sequencing, on-instrument BCL Convert was used to generate a FASTQ file for each replicate/oligo-dT pair. FASTQ files were further demultiplexed by TSO barcode using Cutadapt^135^ v5.1. Cutadapt was also used to remove 5’ adapter sequences, 3’ poly-A sequences, and move the UMI into the read header. Reads were then aligned to the genome using STAR^136^ v2.7.11b. Genome sequence and annotation files for human (GRCh38.primary_assembly.genome.fa, gencode.v44.primary_assembly.annotation.gtf) and mouse (GRCm39.primary_assembly.genome.fa, gencode.vM33.primary_assembly.annotation.gtf) were downloaded from Gencode. For zoo barcode hopping experiments, the mouse genome was appended to the human genome. The resulting BAM files had UMIs demultiplexed using UMItools^137^ v1.1.6. subread featureCounts^138^ v2.1.1 was used to produce a summary counts file for each sample. A detailed protocol is provided in **Additional File S1**. The barcoded oligo sequences used with Costco-seq are listed in **Table S4**. The post-sequencing read processing pipeline is available on Github [github.com/nolanmaier/Costco-seq-Read-Processing].

All additional processing was performed using python 3.11 and packages numpy v1.26.4, pandas v2.2.2, scipy v1.14.0, scikit-learn v1.9.1, and gseapy 1.3.1.

Compounds that caused a 50% decrease in cell viability as determined by CellTiter Glo analysis were excluded. Samples that did not obtain at least 100,000 UMIs or 7500 genes were excluded. Genes that were expressed at a low-level were excluded based on a strategy similar to that implemented in edgeR filterByExpr^139^. Excluded genes were expressed at less than 10/L UMI per million in at least 3 samples where L is the size of the 20% smallest sample in millions. Log_2_ fold change and p_adj_ values were obtained using pyDESeq2^122^ v0.5.4. A single DESeq object was generated for all samples that had identical solvent and metabolite plate (along with matched solvent controls) with a design condition of “∼treatment+replicate” to control for batch-based covariation.

Matrices of variance-stabilizing transformed counts for each cell type were generated with pyDESeq2 and used for calculations of pairwise Pearson correlation between each replicate of a given compound and for principal component analysis.

#### Identification of co-expression modules

Co-expression modules were identified by hierarchical clustering of the log_2_ fold changes (log_2_ FCs) calculated by pyDESeq2. This process was performed for data from each cell type individually. All gene ontology annotations were derived from the libraries Biological Process 2023 and 2026, KEGG 2021, Reactome 2022, and WikiPathways 2024 within Enrichr^140^.

First, additional compounds with large variance or low reproducibility were excluded. Specifically, compounds were excluded that either (i) had variance > 0.8 in their log_2_ FC values and mean correlation with log_2_ FCs of all other compounds < 0.015 or (ii) had variance > 0.5 and were represented by fewer than 3 wells after initial filtering (compounds excluded from this workflow were HepG2: luteolin, alpha-ketoglutaric acid (10 mM), sulforaphane; HT29: luteolin, sphingosine d17:1; Macrophage: 2-methoxyhydroquinone and positive control compounds obeticholic acid, ionomycin, and STATTIC).

Second, the matrix of log_2_ FCs for all non-excluded compounds in the experiment (library compounds and positive control compounds) was subset to genes annotated as protein-coding genes and clipped to boundaries of [–5:5] to stabilize against massive effects. Log_2_ FCs not reported by DESeq2 were replaced by 0 (HepG2: 92 values; HT29: 490 values; Macrophage: 957 values). The resulting matrix was clustered using average linkage with signed Pearson correlation distance (d = 1–r) and cut at a distance of 0.6. This threshold allowed for clear segregation of functionally recognizable modules. Clusters with 15 or more genes were retained for further analysis.

Third, some of the resulting clusters had evidence of within-plate effects, which likely arise from interactions between factors that influence capture in an mRNA-specific manner and variations in experimental conditions in rows or columns of a plate.

Examples include influences of variations in lysis buffer volumes on efficiency of release of mRNAs from organelle membranes and influences of differences in oligo-dT or TSO concentrations on efficiency of capture of specific sequences. The majority of clusters and genes did not exhibit evidence of plate effects, such that these effects are specific to subsets of genes and do not influence the dataset overall. To identify clusters of genes that are subject to plate effects, mean expression of each cluster was scored on the raw counts for each treatment well, prior to averaging of replicates, as the fraction of reads assigned to the cluster over total read count. Log_2_ ratios of this score relative to solvent control wells on the same compound plate were examined for systematic row- or column-wise deviations within a replicate plate, and concordance of these scores across replicate treatment wells was compared against that of size-matched random gene sets. Because replicate wells occupied different plate positions owing to the rotation and staggering of wells during treatment, these tests effectively isolated plate effects from treatment effects. Genes in clusters with strong row-wise or column-wise patterns and/or with low replicate concordance and with no coherent functional enrichment were excluded from further analysis (total numbers of genes excluded were HepG2: 915; HT29: 1259; Macrophage: 1295) to avoid influences on identification of DEGs and inference of compound bioactivities.

Fourth, to derive final co-expression module, the matrices of log_2_ FCs of the 5,000 remaining genes with the highest variance within each cell type were clustered using average linkage with signed Pearson correlation distance (d = 1–*r*) and cut at a distance of 0.6. The resulting clusters largely contained the same genes as in the initial clustering. Clusters with 15 or more genes were retained for further analyses. For visualization in Figure 2, up to 40 genes ranked by correlation with the cluster eigengene were selected. The heatmap was generated for compounds with ≥25 differentially expressed genes (adjusted *p*-value < 0.05) in at least one cell type.

Cluster-cluster correlations were calculated using the z-scored per-compound scores for each cluster, defined as the mean of the log_2_ FCs for all genes in the cluster. Clusters were reordered for visualization by hierarchical clustering using average linkage with squared Pearson correlation distance (d = 1–*r*^2^).

Calculations of numbers of DEGs with each compound were performed on the gene sets after excluding clusters subject to plate effects.

#### Chemical similarity analysis

To assess whether chemically similar compounds elicit similar transcriptional responses, chemical structures were encoded as Morgan count fingerprints (radius 2, 2,048 bits, ECFP4-like^141^) including stereochemistry, computed with RDKit Release_2026.03.5^142^. Chemical similarity was calculated as the Tanimoto similarity of the fingerprints. Transcriptional similarity was calculated using the matrix of log_2_ FCs for all non-excluded, microbiome-derived small molecules, subset to genes annotated as protein-coding genes and clipped to boundaries of [–5:5]. For each pair of compounds, transcriptional similarity was calculated as the Pearson correlation of the log_2_ FCs across the union of the top 200 genes with the largest absolute Wald statistics, as calculated by pyDESeq2, for each compound. For visualization in Figure S2E, pairs of compounds were included if both compounds had ≥25 DEGs (adjusted p-value < 0.05) in that cell type.

#### Module scoring

To compare effects of compounds on biological processes across cell types, activities of the corresponding transcriptional programs were scored in each cell type using cell type-specific gene sets. Gene sets for each program were selected as follows. (i) For processes for which clustering identified a single corresponding cluster, all genes in the cluster were used (NRF2 and SREBP in all cell types; UPR in HepG2 and macrophages; IEG/AP-1 and interferon signaling in HT29 cells). (ii) For clusters that represented multiple transcriptional programs, matrices of the log_2_ FCs of the contained genes were subclustered using average linkage with signed Pearson correlation distance (d = 1–*r*) and cut at distance thresholds that yielded robust splits into programs with functional enrichment and expected responses to positive control compounds (thresholds were HT29 UPR+ISR cluster: 0.45; HepG2 ISR+IEG/AP-1 cluster: 0.45; Macrophage ISR+IEG/AP-1 cluster: 0.55; Macrophage IFN cluster: 0.50; Macrophage LPS response cluster [largely NF-κB]: 0.45). Subclusters were assigned to functional programs using reference gene sets and responses to positive control compounds (ISR, UPR, IFN, NF-κB: subcluster with the largest number of genes annotated to be targets of ATF4 [ISR], targets of XBP1 or ATF6 [UPR]^125^, interferon-stimulated [IFN], or targets of NF-κB; IEG/AP-1: subclusters that contained known IEGs^143^ and were most strongly decreased by the MEK inhibitor AZD-6244). All genes in the subclusters were used for further scoring. (iii) For programs not contained in a cluster, gene sets were defined as genes induced by positive control compounds (generally log_2_ FC > 1, adjusted p-value < 0.05, median DESeq2-calculated baseMean ≥ 5; exceptions noted below), not included in any other clusters, and annotated as genes involved in the process or as target genes of the driver transcription factor (IFN program in HepG2 cells: genes induced by IFNγ and annotated as interferon-stimulated genes; NF-κB program in HepG2 cells: genes induced by TNF-α and annotated as canonical NF-κB targets [NFKBIA, TNFAIP3, NFKBIE, NFKBIZ, IKBKE, CD83 and IRF1]; NF-κB program in HT29 cells: because the response to TNF-α was weaker than in other cell types, genes were selected as those induced by TNF-α at a lower threshold of log_2_ FC > 0.4 and induced by TNFα in at least one other cell type; AHR in all three cell types: known target genes of AHR, upregulated by the known AHR agonists ITE and/or FICZ in that cell type, median DESeq2-calculated baseMean ≥ 3; FXR: known target genes of FXR, upregulated by the known FXR agonists CDCA and/or obeticholic acid; LXR: known target genes of LXR, upregulated by the known LXR agonist T0901317). FXR in HT29 cells and macrophages was considered not measurable because FXR and FXR target genes were not expressed.

For each program and cell type, per-compound scores were calculated as the mean of the log_2_ FCs for all genes in the program and converted into robust z-scores. z-scores and ranks of positive control compounds were used as validation (Figure S3A). A compound generally was considered to activate a program if robust z ≥ 3 and to repress a program if robust z ≤ –3. The only exception was for the IFN program in HepG2 cells, for which genes had large log_2_ FCs in an incoherent manner. Here, a compound was considered to be active at the robust z thresholds noted above and if more genes changed in expression than expected by chance (one-sided binomial test against 0.5, p < 0.05). Robust z-scores for compounds and programs were compared across cell types to identify shared and distinct responses. For visualization in Figure 3A, compounds were included if they had |robust z| ≥ 4 in at least one cell type.

#### Analysis of UPR and ISR activation

Effects of compounds on UPR and ISR activation were visualized and scored for Figure 4 after further interrogation of the UPR and ISR clusters derived above and guided by responses to the positive control compounds tunicamycin (Tm, activates the UPR and the ISR), thapsigargin (Tg, activates the UPR and the ISR), and oligomycin A (activates only the ISR). In HT29 cells, a UPR+ISR supercluster had been subclustered into those representing the ISR and the UPR. Some genes originally in the supercluster and annotated to be part of the UPR or ISR did not end up in either of the subclusters.

These genes were assigned to the UPR or ISR by the ratio of their response to oligomycin A to the mean of their response to Tg and Tm. Genes with a ratio ≥0.3 were assigned to the ISR and genes with a ratio <0.3 to the UPR. This threshold was selected as the one that yielded the highest accuracy in segregating known target genes of IRE1/XBP1 and ATF6 from target genes of ATF4. In HepG2 cells, the initial UPR cluster also contained genes that were induced by oligomycin A and that co-varied with ISR genes. To accurately score compounds for UPR activation, the module was subclustered using average linkage with signed Pearson correlation distance (d = 1–*r*) and cut at a distance of 0.55. The subcluster containing the most genes known to be targets of the IRE1/XBP1 or ATF6 branches of the UPR was retained^125^. Genes in this subcluster and in the UPR subclusters for HT29 cells and Macrophages were subset to annotated targets of the IRE1/XBP1 or ATF6 branches to restrict scoring to bona fide UPR target genes^125^. Scores of compounds on the UPR and ISR gene sets were calculated as the mean log_2_ FC of the genes in each set and converted to robust z-scores across all non-excluded compounds of the cell type as described above.

Compounds were considered to activate the ISR at robust z ≥ 3 and to activate the UPR at robust z ≥ 4. At these thresholds, oligomycin A did not score as an activator of the UPR in any cell type.

Compounds were selected for visualization in Figure 4B using the following criteria: (i) compounds were not excluded in any cell type and (ii) scored as activating the UPR or ISR at least four times across the three cell types (UPR) or scored as activating the ISR in at least two cell types without activating the UPR in any cell type (ISR). Tg, Tm, and oligomycin A were included as positive control references.

Compounds were ordered by the number of times they scored as a hit for the UPR or the ISR and then by mean z-score. For each cell type and pathway, up to 13 genes that were annotated to be part of the UPR or the ISR are shown^125,144^, ranked by the mean log_2_ FC with Tg and Tm.

## Acknowledgements

We thank Andie Kim for help with maintaining bile acid stocks, Alexander Hall for help with Costco-seq experiments, Chun-jun Guo for sharing strains of human gut bacteria, Kelsey Hickey for reagents for cell biological experiments, Arda Mizrak for sharing the Huh-7 cell line, the Sharpe lab for sharing murine cell lines, Cecilia Kim, Coco Duizer, Ruaidhrí Jackson, Wayne Lencer, Philip Kranzusch, and all members of the Jost lab for helpful discussions, the Analytical Chemistry Core at Harvard Medical School for access to LC–MS instruments and expertise, the Biopolymers Facility at Harvard Medical School for assistance with Illumina sequencing, and the Harvard ICCB-Longwood Screening Facility for access to robotic liquid handlers and expertise. This work was supported in part by the National Institutes of Health (grants R00 GM130964, DP2 GM154152, and R01 DK14559 to MJ, F32 GM149112 to NKM, R01 DK101674 and P01 HL147823 to MAF, R01HG014186 to TMN, R24DK110499 and P30DK043351 to CH), the Kenneth Rainin Foundation, the G. Harold & Leila Y. Mathers Foundation, the Charles Hood Foundation, the William F. Milton Fund at Harvard University, the Cranberry Institute, the Harvard Medical School Foundry (all to MJ), and a Vannevar Bush Faculty Fellowship (MAF). SEM was supported in part by NIH grant T32 AI179604. We acknowledge support from the NIH Office of the Director (OD)/Office of Dietary Supplements (ODS) to grant 1R01 DK14559-01A1. We acknowledge Core A and the community of the Harvard Digestive Diseases Center, which is supported by NIH grant P30 DK034854.

## Author Contributions

NKM, TMN, and MJ developed Costco-seq. NKM and HL benchmarked Costco-seq against commercial kits. MJ, MAF, YD, and JR curated the library of microbiome-derived small molecules. YD, XW, and NKM assembled the library. NKM, HL, and SEM conducted chemical transcriptomics and analyzed the datasets with MJ. NKM, HL, SEM, XW, and JMC evaluated compounds for activation of stress responses in cell models. HL evaluated activation of SREBP. NKM, HL, and BJR developed methods to detect catechol by LC–MS, with help from MJJ, and identified substrates for microbial catechol production. NKM and HL evaluated catechol levels and induction of ER stress in mouse models. SEM and BJR identified putative Pcds in type strains of human gut bacteria. SEM established activities of Pcds. NHD, KNT, and SEM mapped Pcd genes in HMP2 data under supervision of CH. MJ supervised all work. NKM, HL, SEM, and MJ drafted the manuscript. All authors provided feedback on the manuscript.

---

**Figure S1.**
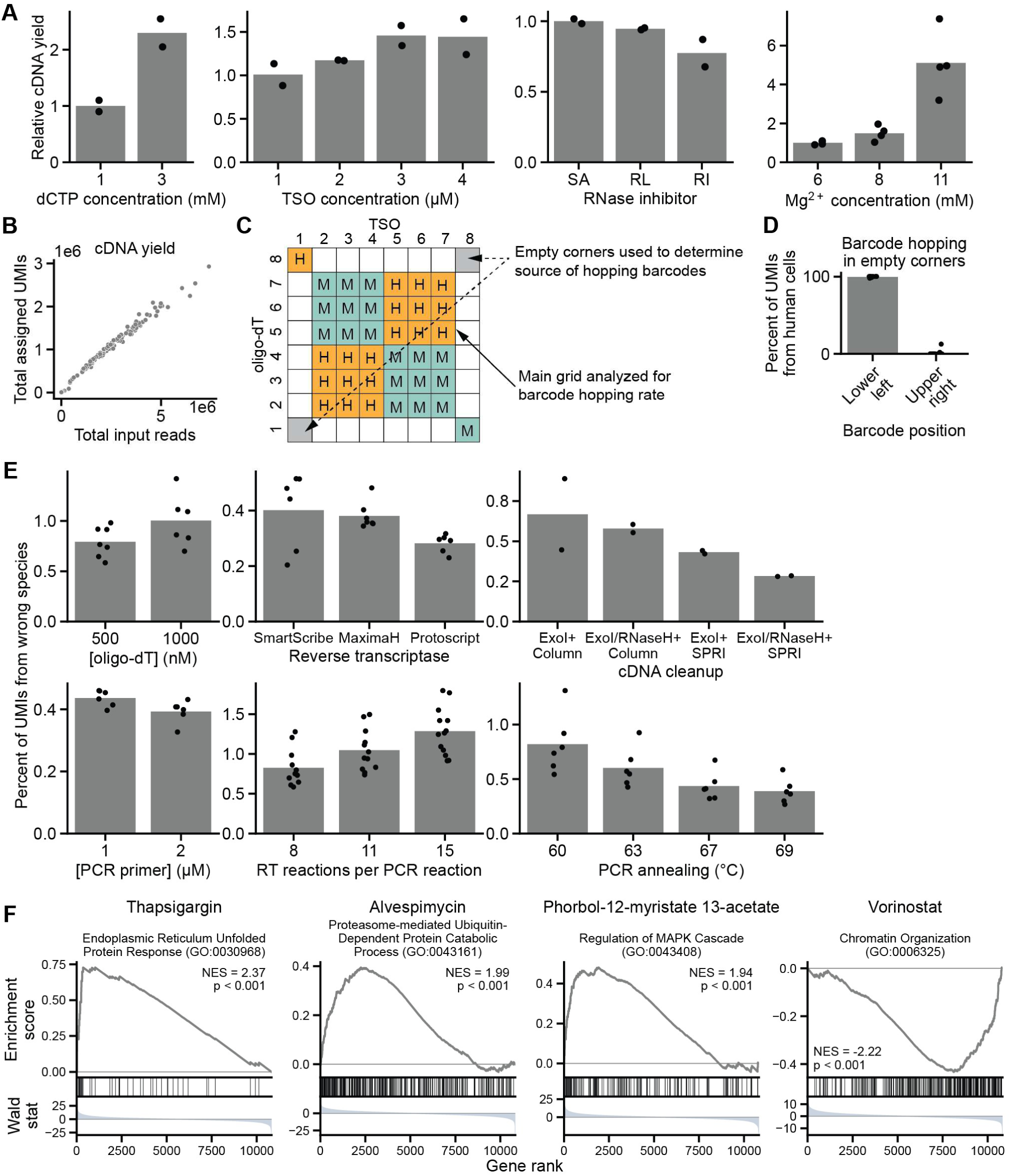
Optimization of yield and barcode hopping rates of Costco-seq. **A:** Experimental parameters of the Costco-seq protocol were varied systematically to examine effects on cDNA yield in HepG2 cells, as quantified by qPCR. Select parameters that affected yield are shown. **B**: UMI yield as a function of sequencing depth in Costco-seq libraries. **C:** Schematic of the barcode layout used in mixed-species experiments to quantify barcode hopping. Costco-seq libraries were prepared from human (H) or mouse (M) cells with the indicated oligo-dT and TSO barcodes. The center grid was analyzed for overall barcode hopping rate (see panel E). The empty corner barcode combinations were used to determine the source of barcode hopping. If transcripts from human cells predominated in the lower left combination, the most likely source was transcripts from the upper left barcode combination that obtained an incorrect oligo-dT barcode. **D**: Percent of UMIs mapping to human transcripts in the empty corner barcode combinations (see panel C). The predominance of human transcripts in the lower left barcode combination and of mouse transcripts in the upper right barcoded combination suggest that carryover of excess barcoded oligo-dTs is a major source of barcode hopping. **E:** Experimental parameters were varied systematically to examine effects on barcode hopping in Costco-seq, using human HepG2 cells and mouse MC38 cells seeded into the grids described in panel C. After sequencing and alignment to a combined mouse and human genome, the fraction of UMIs in a sample that came from the wrong species was calculated. Plots show the misassignment/barcode hopping rates for all samples with the specific value of a parameter, independent of changes to other parameters. The final protocol used the value for each parameter that resulted in the lowest barcode hopping rate and had a barcode hopping rate below 0.5%. **F:** Gene set enrichment analysis of transcriptional profiles obtained by Costco-seq libraries from HepG2 cells treated with the indicated molecules. The signed Wald statistic was calculated with pyDESeq2 and used to calculate a preranked gene set enrichment analysis for the indicated term from GO Biological Process using gseapy.

**Figure S2.**
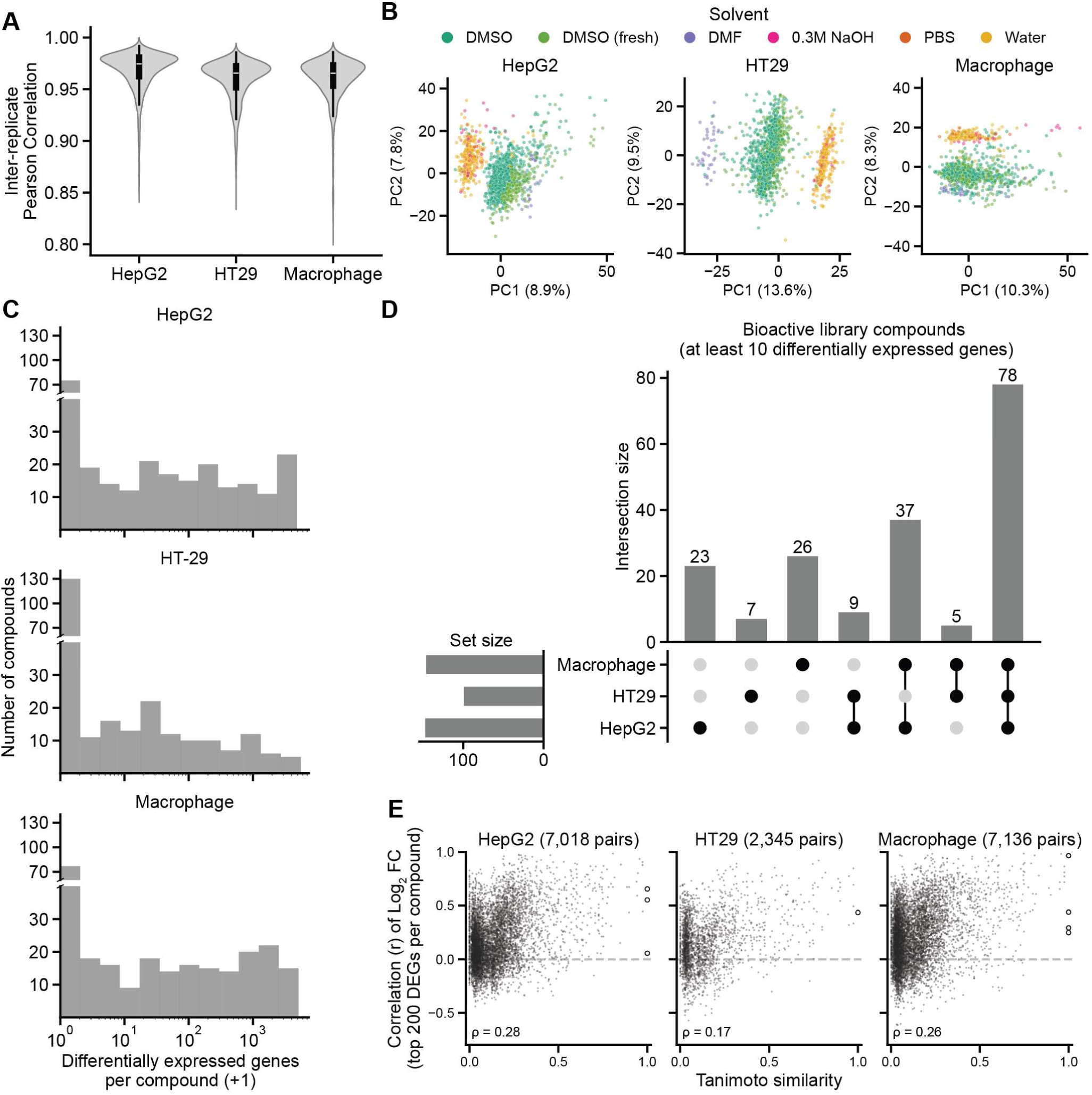
Quality control and overview of atlas of transcriptional responses to microbiome-derived small molecules. **A:** Pairwise inter-replicate Pearson correlation calculated using variance stabilizing transformed counts for each compound in the dataset. Replicates show high correlation across all three cell types. **B:** Principal component analysis of variance stabilizing transformed counts for each sample in the dataset. Samples are colored by solvent. **C:** Histogram of library compounds with the indicated number of differentially expressed genes, defined as p_adj_ < 0.05, in each cell type. **D:** UpSet plot showing intersection of bioactive library compounds. Bioactive compounds were defined as having at least 10 differentially expressed genes. **E:** Relationship between chemical similarity (Tanimoto similarity) and Pearson correlation of log_2_ FCs for pairs of compounds with ≥25 DEGs in a given cell type. Open circles at Tanimoto similarity = 1 are for identical compounds that were profiled independently as part of generating the dataset. ρ is Spearman correlation coefficient.

**Figure S3.**
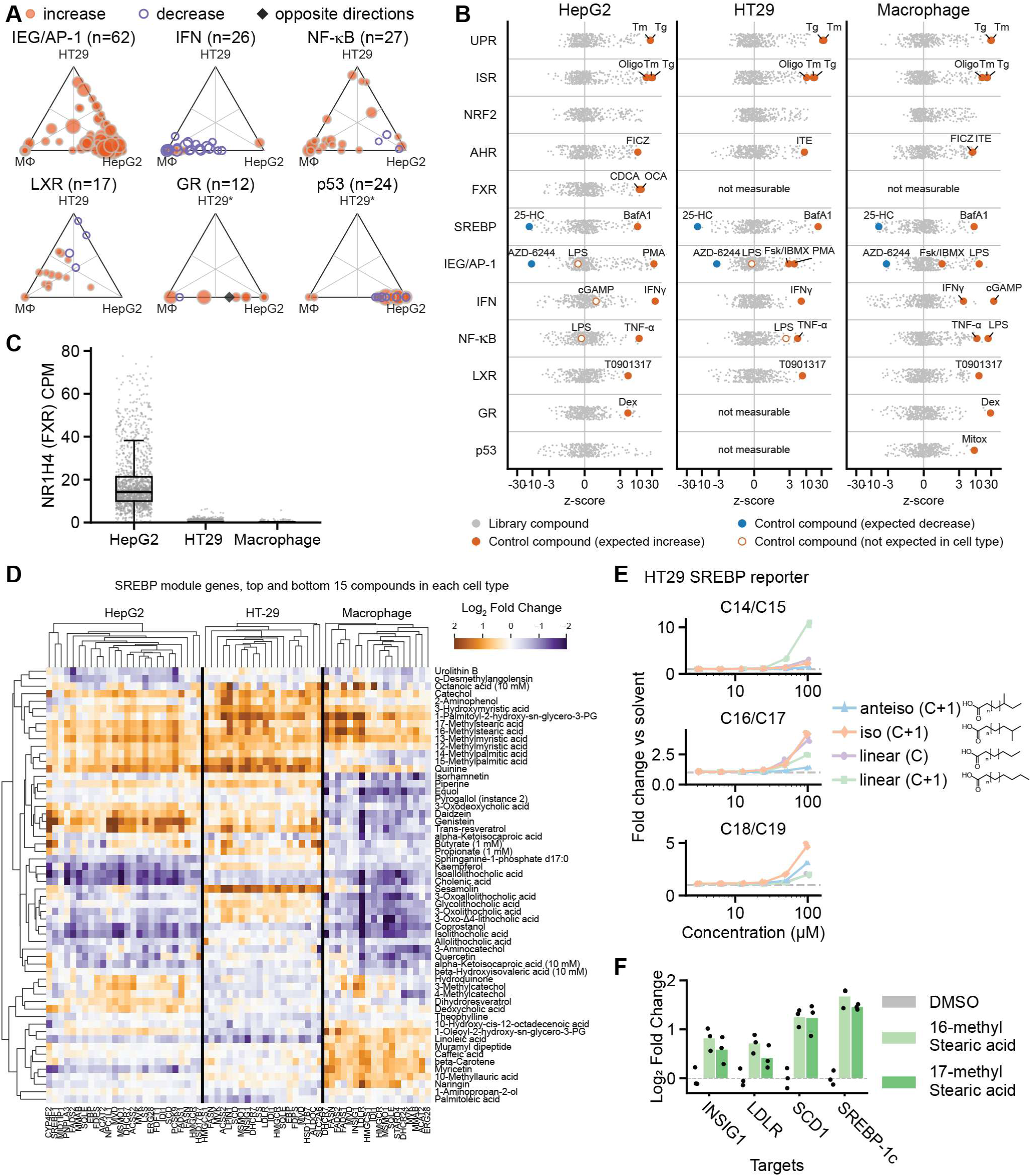
Effects of microbiome-derived small molecules on co-expression modules. **A:** Visualization of effects of small molecules across cell types for additional co-expression modules not shown in Figure 3A. Small molecules are included for a module if they had |robust z| ≥ 4 in at least one cell type. **B:** Distributions of z-scores for each module in each cell type across all compounds included in the experiment (microbiome-derived small molecules and positive control compounds). Control compounds expected to activate or inhibit specific pathways are annotated. Responses to lipopolysaccharide (LPS) are not expected in HepG2 and HT29 cells because TLR4 is not expressed. HepG2 cells are also known to be insensitive to 2′3′-cGAMP (cGAMP) because of low STING expression. Other positive control compounds shown are: Thapsigargin (Tg), Tunicamycin (Tm), Oligomycin A (Oligo), 6-formylindolo[3,2-b]carbazole (FICZ), 2-(1H-indol-3-ylcarbonyl)-4-thiazolecarboxylic acid methyl ester (ITE), chenodeoxycholic acid (CDCA), obeticholic acid (OCA), 25-hydroxycholesterol (25-HC), bafilomycin A1 (BafA1), Phorbol 12-myristate 13-acetate (PMA), Forskolin/3-isobutyl-1-methylxanthine (Fsk/IBMX), selumetinib (AZD-6244), interferon γ (IFNγ), Dexamethasone (Dex), mitoxantrone (Mitox). **C:** Read counts for *NR1H4* (encodes FXR) in the dataset. **D:** Log_2_ fold changes in expression of SREBP module genes in HepG2 cells, HT29 cells, and macrophages in the presence of small molecules with the strongest effects on the module. Shown is the union of the 15 compounds with the strongest positive and the 15 compounds with the strongest negative effects in each cell type (58 compounds in total). Genes are hierarchically clustered within each cell type, and compounds are clustered overall. Many compounds with strong effects in one cell type had weaker or opposite effects in the others. **E:** Dose-response of SREBP transcriptional reporter in HT29 cells treated with iso- and anteiso-branched chain fatty acids and corresponding straight-chain fatty acids for 14 h. Data represent mean ± SD and individual values for *n =* 3 replicate treatments. **F:** Expression levels of SREBP target genes in M2-polarized macrophages treated with DMSO, 100 µM 16-methyl stearic acid, or 100 µM 17-methyl stearic acid, as measured by RT-qPCR. Data represent mean and individual values for *n =* 3 replicate treatments.

**Figure S4.**
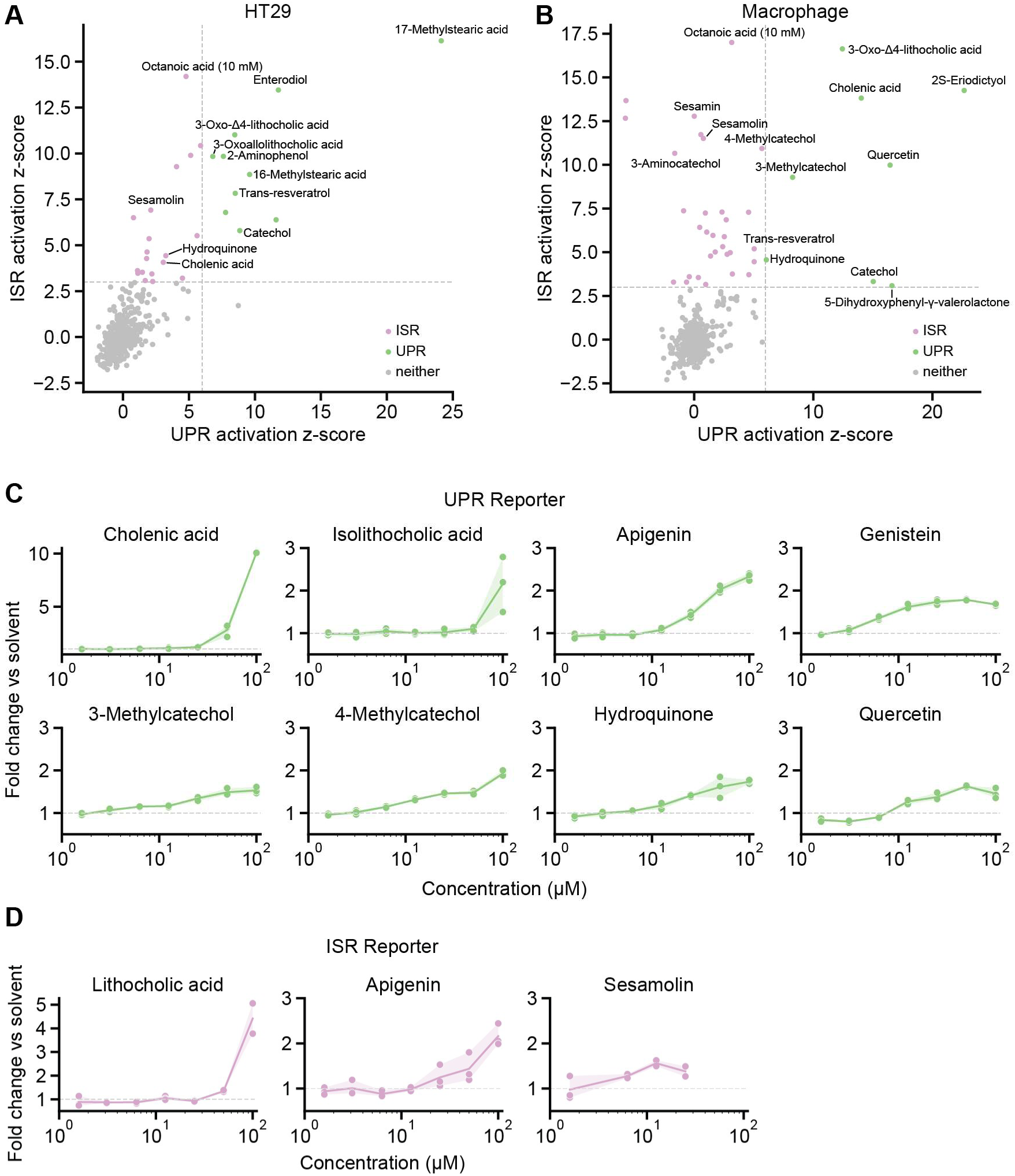
Diverse microbiome-derived molecules activate the UPR and ISR across cell types. **A**: z-scores for activation of the UPR and the ISR for all tested microbiome-derived small molecules in HT29 cells. **B**: z-scores for activation of the UPR and the ISR for all tested microbiome-derived small molecules in Macrophages cells. **C**: UPR activity measured in HepG2 UPR-luciferase reporter cells after 14 h of treatment with the indicated molecules. Data represent mean with 95% CI and individual values for *n* = 3 replicate treatments. **D**: ISR activity measured in HepG2 ISR-luciferase reporter cells after 14 h of treatment with the indicated molecules. Data represent mean with 95% CI and individual values for *n* = 3 replicate treatments. For **C** and **D**, samples with Renilla luminescence < 50% of the solvent control were excluded.

**Figure S5.**
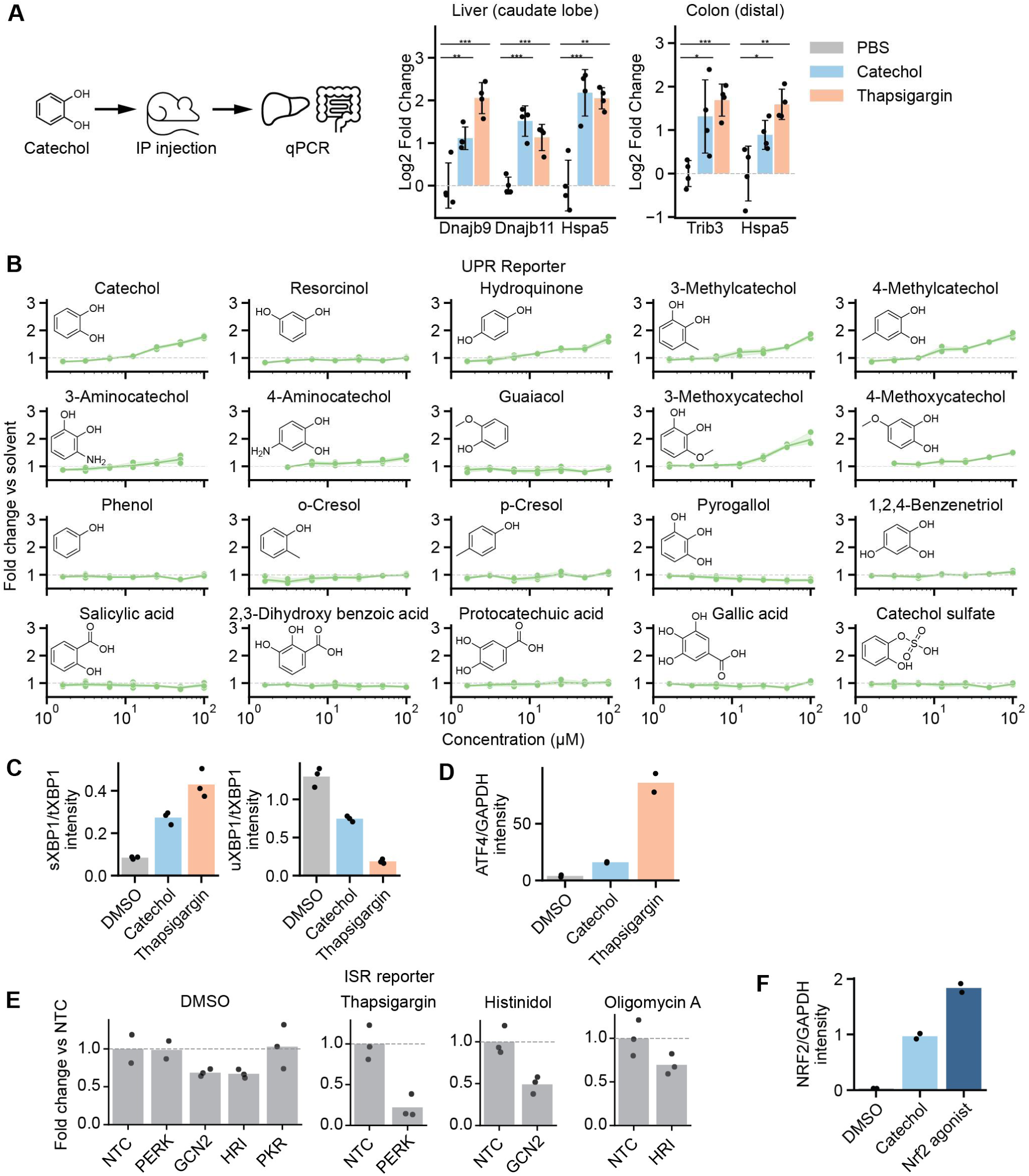
Catechol induces ER stress in vitro and in vivo. **A**: RT-qPCR analysis of UPR target genes in livers and distals colon of mice 6 h after intraperitoneal injection of PBS, catechol (90 mg/kg), or thapsigargin (0.6 mg/kg). Data represent mean ± SD and individual values for *n =* 4 mice per group. **B**: Activity of transcriptional reporter for the UPR in HepG2 cells after treatment with the indicated molecules for 14 h. Data represent mean with 95% CI and individual values for *n* = 3 replicate treatments. **C**: Quantification of spliced and unspliced XBP1 normalized to total XBP1 from semi-quantitative PCR in Figure 5D. Data represent mean and individual values for *n* = 3 replicate treatments. **D**: Quantification of ATF4 normalized to GAPDH from Western blot in Figure 5D. Data represent mean and individual values for *n* = 2 replicate treatments. **E**: Activity of transcriptional reporter for the ISR in HepG2 CRISPRi cells expressing sgRNAs against the indicated ISR kinases or a non-targeting control (NTC) after treatment with DMSO, 5 nM thapsigargin (induces ISR via PERK), 750 μM L-Histidinol dihydrochloride (induces ISR via GCN2), or 1.5 nM oligomycin A (induces ISR via HRI). Data represent mean and individual values for *n* = 3 replicate treatments. Knockdown efficiency was measured by RT-qPCR (PERK: 88.4% knockdown, GCN2: 94.2% knockdown, HRI: 93.8% knockdown, PKR: 75.8% knockdown). **F**: Quantification of NRF2 normalized to GAPDH from Western blot in Figure 5. Data represent mean and individual values for *n* = 2 replicate treatments.

**Figure S6.**
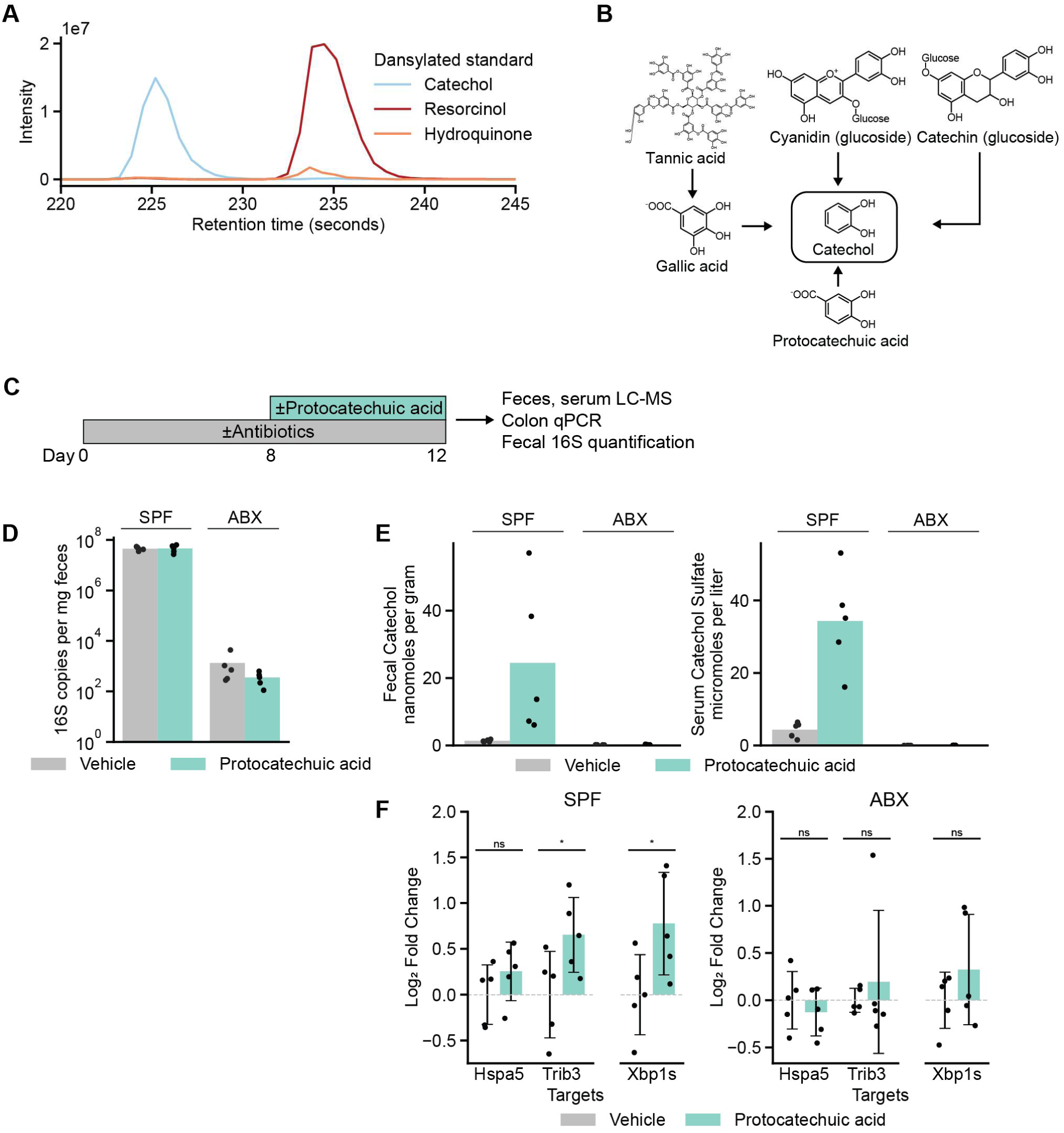
Elevated microbial production of catechol induces ER stress in mice. **A:** Extracted ion chromatogram of dansylated catechol, resorcinol, and hydroquinone (each at 1 µM) run on LC–MS using a custom method (see Methods). Catechol is clearly separated from its isomers. **B:** Putative substrates for microbial production of catechol. **C:** Schematic for microbiome depletion with antibiotics followed by protocatechuic acid administration in drinking water. Mice received either regular drinking water (SPF) or drinking water containing antibiotics (ABX; 0.575 mg/mL enrofloxacin and 1 mg/mL ampicillin) from day 0 to day 12. From day 8 to day 12, each of these groups was further divided to receive protocatechuic acid (50 mM) or vehicle in drinking water. **D**: Quantification of fecal microbial DNA by 16S RT-qPCR in specific-pathogen free (SPF) or antibiotic-treated mice (ABX) after protocatechuic acid administration. Data represent mean and individual values for *n* = 5 mice per group. **E:** LC–MS-based quantification of catechol in feces and catechol sulfate in serum of mice from panel S6D after antibiotic depletion and protocatechuic acid administration. Data represent mean and individual values. **F:** Expression levels of UPR target genes Hspa5 and Trib3 and levels of spliced Xbp1 in distal colon tissue of mice from panel S6D, measured using RT-qPCR. Data represent mean ± SD and individual values.

**Figure S7.**
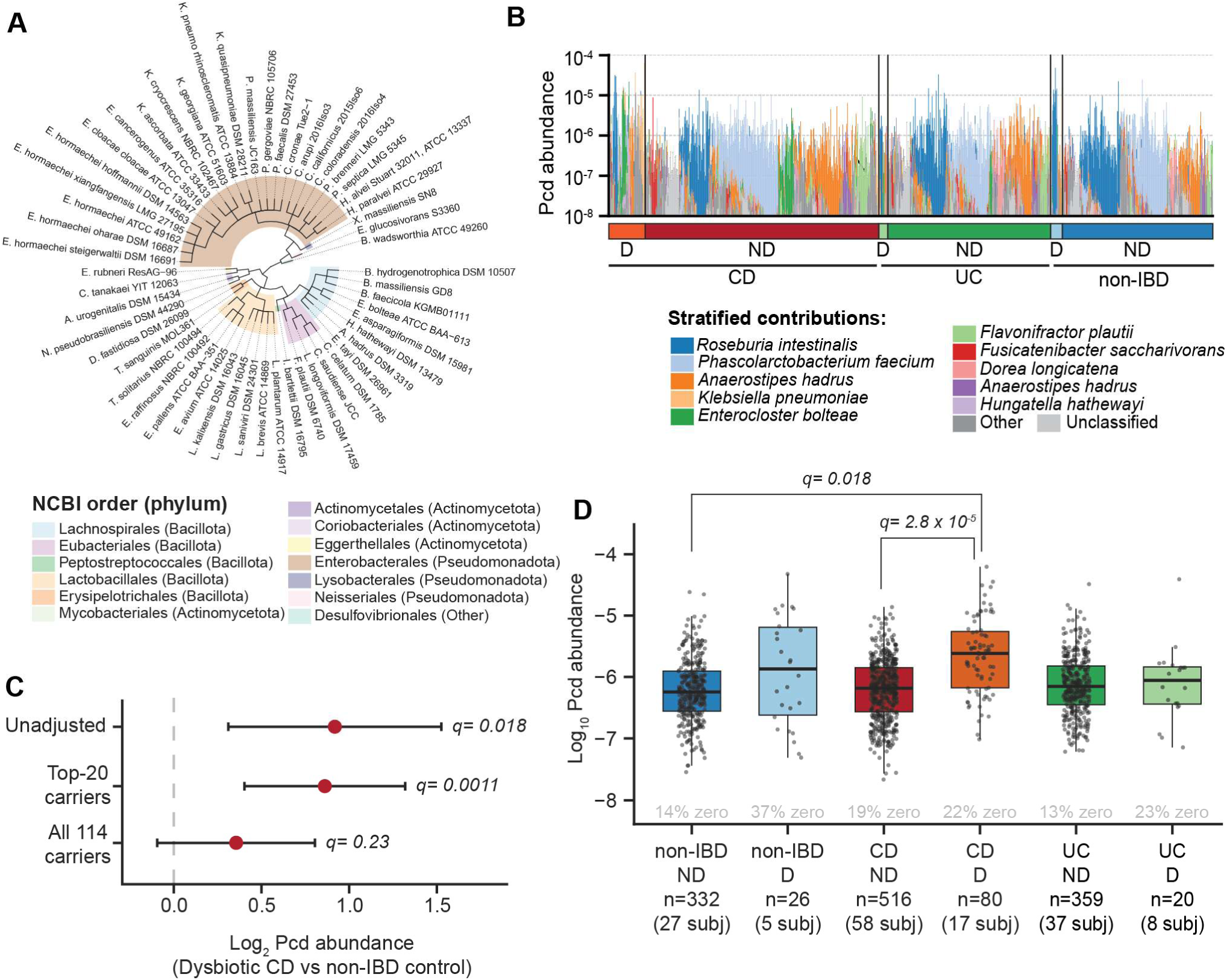
Protocatechuic acid decarboxylase is prevalent in human gut metagenomes. A: Taxonomic distribution of putative Pcd-encoding strains from human-associated type strains (>50% sequence identity and >90% query coverage). Clades are colored by NCBI Order. **B:** Taxon-stratified Pcd abundance in each HMP2 IBDMDB sample (1,333 samples out of 1,607; 274 samples with zero Pcd abundance removed). Each bar represents one sample, colored by the contributing species. Samples are grouped by diagnosis (CD, UC, non-IBD) and dysbiosis state (ND, non-dysbiotic; D, dysbiotic). “Other” combines the remaining Pcd-encoding species, and “Unclassified” is Pcd abundance not assigned to a species. **C:** Log2 fold difference in Pcd abundance, dysbiotic CD versus non-IBD controls, with the unadjusted model, after adjusting for top-20 carrier SGBs, and after adjusting for top-114 carrier SGBs. Points are the different model coefficients and bars are 95% CI. FDR-adjusted q-values are shown. **D:** Log10 Pcd relative abundance by diagnosis and dysbiosis state. Points are individual samples carrying Pcd. Boxes show the median and interquartile range and whiskers extend to the most extreme point within 1.5 × IQR. The percentage of samples with zero Pcd abundance is shown for each group. Statistical analysis was performed using a linear mixed model and FDR-adjusted q-values are shown. Non-IBD ND vs CD D (log2 coefficient = 0.92, q = 0.018) and CD ND vs CD D(log2 coefficient = 0.96, q = 2.8×10^-5^)

## Additional Files/Tables

Additional File S1: Detailed Costco-seq protocol

Table S1: Composition of library of microbiome-derived small molecules

Table S2: Information on positive control compounds

Table S3: Other oligonucleotides used in this work

Table S4: Barcoded oligonucleotides for Costco-seq

## Bibliography

1. Donia, M.S., and Fischbach, M.A. (2015). HUMAN MICROBIOTA. Small molecules from the human microbiota. Science 349, 1254766. 10.1126/science.1254766.

2. Krautkramer, K.A., Fan, J., and Bäckhed, F. (2021). Gut microbial metabolites as multi-kingdom intermediates. Nat Rev Microbiol 19, 77–94. 10.1038/s41579-020-0438-4.

3. Ost, K.S., and Round, J.L. (2018). Communication Between the Microbiota and Mammalian Immunity. Annu Rev Microbiol 72, 399–422. 10.1146/annurev-micro-090817-062307.

4. Fang, P., Kazmi, S.A., Jameson, K.G., and Hsiao, E.Y. (2020). The Microbiome as a Modifier of Neurodegenerative Disease Risk. Cell Host Microbe 28, 201–222. 10.1016/j.chom.2020.06.008.

5. Brown, J.M., and Hazen, S.L. (2018). Microbial modulation of cardiovascular disease. Nat Rev Microbiol 16, 171–181. 10.1038/nrmicro.2017.149.

6. Gentry, E.C., Collins, S.L., Panitchpakdi, M., Belda-Ferre, P., Stewart, A.K., Carrillo Terrazas, M., Lu, H.-H., Zuffa, S., Yan, T., Avila-Pacheco, J., et al. (2024). Reverse metabolomics for the discovery of chemical structures from humans. Nature 626, 419–426. 10.1038/s41586-023-06906-8.

7. Dorrestein, P.C., Mazmanian, S.K., and Knight, R. (2014). Finding the missing links among metabolites, microbes, and the host. Immunity 40, 824–832. 10.1016/j.immuni.2014.05.015.

8. Spivak, I., Fluhr, L., and Elinav, E. (2022). Local and systemic effects of microbiome-derived metabolites. EMBO Rep 23, e55664. 10.15252/embr.202255664.

9. Chen, H., Nwe, P.-K., Yang, Y., Rosen, C.E., Bielecka, A.A., Kuchroo, M., Cline, G.W., Kruse, A.C., Ring, A.M., Crawford, J.M., et al. (2019). A Forward Chemical Genetic Screen Reveals Gut Microbiota Metabolites That Modulate Host Physiology. Cell 177, 1217–1231.e18. 10.1016/j.cell.2019.03.036.

10. Sokol, H., Pigneur, B., Watterlot, L., Lakhdari, O., Bermúdez-Humarán, L.G., Gratadoux, J.-J., Blugeon, S., Bridonneau, C., Furet, J.-P., Corthier, G., et al. (2008). Faecalibacterium prausnitzii is an anti-inflammatory commensal bacterium identified by gut microbiota analysis of Crohn disease patients. Proc Natl Acad Sci U S A 105, 16731–16736. 10.1073/pnas.0804812105.

11. Colosimo, D.A., Kohn, J.A., Luo, P.M., Piscotta, F.J., Han, S.M., Pickard, A.J., Rao, A., Cross, J.R., Cohen, L.J., and Brady, S.F. (2019). Mapping Interactions of Microbial Metabolites with Human G-Protein-Coupled Receptors. Cell Host Microbe 26, 273–282.e7. 10.1016/j.chom.2019.07.002.

12. Subramanian, A., Narayan, R., Corsello, S.M., Peck, D.D., Natoli, T.E., Lu, X., Gould, J., Davis, J.F., Tubelli, A.A., Asiedu, J.K., et al. (2017). A Next Generation Connectivity Map: L1000 Platform and the First 1,000,000 Profiles. Cell 171, 1437–1452.e17. 10.1016/j.cell.2017.10.049.

13. Srivatsan, S.R., McFaline-Figueroa, J.L., Ramani, V., Saunders, L., Cao, J., Packer, J., Pliner, H.A., Jackson, D.L., Daza, R.M., Christiansen, L., et al. (2020). Massively multiplex chemical transcriptomics at single-cell resolution. Science 367, 45–51. 10.1126/science.aax6234.

14. Ye, C., Ho, D.J., Neri, M., Yang, C., Kulkarni, T., Randhawa, R., Henault, M., Mostacci, N., Farmer, P., Renner, S., et al. (2018). DRUG-seq for miniaturized high-throughput transcriptome profiling in drug discovery. Nat Commun 9, 4307. 10.1038/s41467-018-06500-x.

15. Alpern, D., Gardeux, V., Russeil, J., Mangeat, B., Meireles-Filho, A.C.A., Breysse, R., Hacker, D., and Deplancke, B. (2019). BRB-seq: ultra-affordable high-throughput transcriptomics enabled by bulk RNA barcoding and sequencing. Genome Biol 20, 71. 10.1186/s13059-019-1671-x.

16. Grootjans, J., Kaser, A., Kaufman, R.J., and Blumberg, R.S. (2016). The unfolded protein response in immunity and inflammation. Nat Rev Immunol 16, 469–484. 10.1038/nri.2016.62.

17. Hetz, C., Zhang, K., and Kaufman, R.J. (2020). Mechanisms, regulation and functions of the unfolded protein response. Nat Rev Mol Cell Biol 21, 421–438. 10.1038/s41580-020-0250-z.

18. Barker, H.A. (1981). Amino acid degradation by anaerobic bacteria. Annu Rev Biochem 50, 23–40. 10.1146/annurev.bi.50.070181.000323.

19. Brown, J.M., and Hazen, S.L. (2017). Targeting of microbe-derived metabolites to improve human health: The next frontier for drug discovery. J Biol Chem 292, 8560–8568. 10.1074/jbc.R116.765388.

20. Karu, N., Deng, L., Slae, M., Guo, A.C., Sajed, T., Huynh, H., Wine, E., and Wishart, D.S. (2018). A review on human fecal metabolomics: Methods, applications and the human fecal metabolome database. Anal Chim Acta 1030, 1–24. 10.1016/j.aca.2018.05.031.

21. Wishart, D.S., Guo, A., Oler, E., Wang, F., Anjum, A., Peters, H., Dizon, R., Sayeeda, Z., Tian, S., Lee, B.L., et al. (2022). HMDB 5.0: the Human Metabolome Database for 2022. Nucleic Acids Res 50, D622–D631. 10.1093/nar/gkab1062.

22. Van Treuren, W., and Dodd, D. (2020). Microbial Contribution to the Human Metabolome: Implications for Health and Disease. Annu Rev Pathol 15, 345–369. 10.1146/annurev-pathol-020117-043559.

23. Li, M., Wang, B., Zhang, M., Rantalainen, M., Wang, S., Zhou, H., Zhang, Y., Shen, J., Pang, X., Zhang, M., et al. (2008). Symbiotic gut microbes modulate human metabolic phenotypes. Proc Natl Acad Sci U S A 105, 2117–2122. 10.1073/pnas.0712038105.

24. Jacobs, D.M., Deltimple, N., van Velzen, E., van Dorsten, F.A., Bingham, M., Vaughan, E.E., and van Duynhoven, J. (2008). (1)H NMR metabolite profiling of feces as a tool to assess the impact of nutrition on the human microbiome. NMR Biomed 21, 615–626. 10.1002/nbm.1233.

25. Wikoff, W.R., Anfora, A.T., Liu, J., Schultz, P.G., Lesley, S.A., Peters, E.C., and Siuzdak, G. (2009). Metabolomics analysis reveals large effects of gut microflora on mammalian blood metabolites. Proc Natl Acad Sci U S A 106, 3698–3703. 10.1073/pnas.0812874106.

26. Matsumoto, M., Kibe, R., Ooga, T., Aiba, Y., Kurihara, S., Sawaki, E., Koga, Y., and Benno, Y. (2012). Impact of intestinal microbiota on intestinal luminal metabolome. Sci Rep 2, 233. 10.1038/srep00233.

27. Marcobal, A., Kashyap, P.C., Nelson, T.A., Aronov, P.A., Donia, M.S., Spormann, A., Fischbach, M.A., and Sonnenburg, J.L. (2013). A metabolomic view of how the human gut microbiota impacts the host metabolome using humanized and gnotobiotic mice. ISME J 7, 1933–1943. 10.1038/ismej.2013.89.

28. Mair, R.D., Sirich, T.L., Plummer, N.S., and Meyer, T.W. (2018). Characteristics of Colon-Derived Uremic Solutes. Clin J Am Soc Nephrol 13, 1398–1404. 10.2215/CJN.03150318.

29. Zeng, X., Xing, X., Gupta, M., Keber, F.C., Lopez, J.G., Lee, Y.-C.J., Roichman, A., Wang, L., Neinast, M.D., Donia, M.S., et al. (2022). Gut bacterial nutrient preferences quantified in vivo. Cell 185, 3441–3456.e19. 10.1016/j.cell.2022.07.020.

30. Dekkers, K.F., Sayols-Baixeras, S., Baldanzi, G., Nowak, C., Hammar, U., Nguyen, D., Varotsis, G., Brunkwall, L., Nielsen, N., Eklund, A.C., et al. (2022). An online atlas of human plasma metabolite signatures of gut microbiome composition. Nat Commun 13, 5370. 10.1038/s41467-022-33050-0.

31. Smith, E.A., and Macfarlane, G.T. (1997). Formation of Phenolic and Indolic Compounds by Anaerobic Bacteria in the Human Large Intestine. Microb Ecol 33, 180–188. 10.1007/s002489900020.

32. Dodd, D., Spitzer, M.H., Van Treuren, W., Merrill, B.D., Hryckowian, A.J., Higginbottom, S.K., Le, A., Cowan, T.M., Nolan, G.P., Fischbach, M.A., et al. (2017). A gut bacterial pathway metabolizes aromatic amino acids into nine circulating metabolites. Nature 551, 648–652. 10.1038/nature24661.

33. Heaver, S.L., Johnson, E.L., and Ley, R.E. (2018). Sphingolipids in host-microbial interactions. Curr Opin Microbiol 43, 92–99. 10.1016/j.mib.2017.12.011.

34. Liou, C.S., Louwies, T., Iakiviak, M., Rajniak, J., Murugkar, P.P., Higginbottom, S.K., Weakley, A., Meng, X., Htet, P., Cabrera, A.V., et al. (2025). Gut microbiota gate host exposure to cholinesterase inhibitors from dietary Solanums. Preprint at bioRxiv: The Preprint Server for Biology, 10.1101/2024.03.20.584512 10.1101/2024.03.20.584512.

35. Osborn, L.J., Claesen, J., and Brown, J.M. (2021). Microbial Flavonoid Metabolism: A Cardiometabolic Disease Perspective. Annu Rev Nutr 41, 433–454. 10.1146/annurev-nutr-120420-030424.

36. van Duynhoven, J., Vaughan, E.E., Jacobs, D.M., Kemperman, R.A., van Velzen, E.J.J., Gross, G., Roger, L.C., Possemiers, S., Smilde, A.K., Doré, J., et al. (2011). Metabolic fate of polyphenols in the human superorganism. Proc Natl Acad Sci U S A 108 *Suppl 1*, 4531– 4538. 10.1073/pnas.1000098107.

37. Koppel, N., Maini Rekdal, V., and Balskus, E.P. (2017). Chemical transformation of xenobiotics by the human gut microbiota. Science 356, eaag2770. 10.1126/science.aag2770.

38. Hamilton, J.P., Xie, G., Raufman, J.-P., Hogan, S., Griffin, T.L., Packard, C.A., Chatfield, D.A., Hagey, L.R., Steinbach, J.H., and Hofmann, A.F. (2007). Human cecal bile acids: concentration and spectrum. Am J Physiol Gastrointest Liver Physiol 293, G256–263. 10.1152/ajpgi.00027.2007.

39. Little, A.S., Younker, I.T., Schechter, M.S., Bernardino, P.N., Méheust, R., Stemczynski, J., Scorza, K., Mullowney, M.W., Sharan, D., Waligurski, E., et al. (2024). Dietary- and host-derived metabolites are used by diverse gut bacteria for anaerobic respiration. Nat Microbiol 9, 55–69. 10.1038/s41564-023-01560-2.

40. Fahmy, K., Gray, C.H., and Nicholson, D.C. (1972). The reduction of bile pigments by faecal and intestinal bacteria. Biochim Biophys Acta 264, 85–97. 10.1016/0304-4165(72)90119-5.

41. Winter, S.E., Thiennimitr, P., Winter, M.G., Butler, B.P., Huseby, D.L., Crawford, R.W., Russell, J.M., Bevins, C.L., Adams, L.G., Tsolis, R.M., et al. (2010). Gut inflammation provides a respiratory electron acceptor for Salmonella. Nature 467, 426–429. 10.1038/nature09415.

42. Han, S., Van Treuren, W., Fischer, C.R., Merrill, B.D., DeFelice, B.C., Sanchez, J.M., Higginbottom, S.K., Guthrie, L., Fall, L.A., Dodd, D., et al. (2021). A metabolomics pipeline for the mechanistic interrogation of the gut microbiome. Nature 595, 415–420. 10.1038/s41586-021-03707-9.

43. Gregor, R., Probst, M., Eyal, S., Aksenov, A., Sasson, G., Horovitz, I., Dorrestein, P.C., Meijler, M.M., and Mizrahi, I. (2022). Mammalian gut metabolomes mirror microbiome composition and host phylogeny. ISME J 16, 1262–1274. 10.1038/s41396-021-01152-0.

44. Ke, X., You, K., Pichaud, M., Haiser, H.J., Graham, D.B., Vlamakis, H., Porter, J.A., and Xavier, R.J. (2021). Gut bacterial metabolites modulate endoplasmic reticulum stress. Genome Biol 22, 292. 10.1186/s13059-021-02496-8.

45. 45. Integrative HMP (iHMP) Research Network Consortium (2019). The Integrative Human Microbiome Project. Nature 569, 641–648. 10.1038/s41586-019-1238-8.

46. Franzosa, E.A., Sirota-Madi, A., Avila-Pacheco, J., Fornelos, N., Haiser, H.J., Reinker, S., Vatanen, T., Hall, A.B., Mallick, H., McIver, L.J., et al. (2019). Gut microbiome structure and metabolic activity in inflammatory bowel disease. Nat Microbiol 4, 293–305. 10.1038/s41564-018-0306-4.

47. Bhosle, A., Bae, S., Zhang, Y., Chun, E., Avila-Pacheco, J., Geistlinger, L., Pishchany, G., Glickman, J.N., Michaud, M., Waldron, L., et al. (2024). Integrated annotation prioritizes metabolites with bioactivity in inflammatory bowel disease. Mol Syst Biol 20, 338–361. 10.1038/s44320-024-00027-8.

48. Schirmer, M., Stražar, M., Avila-Pacheco, J., Rojas-Tapias, D.F., Brown, E.M., Temple, E., Deik, A., Bullock, K., Jeanfavre, S., Pierce, K., et al. (2024). Linking microbial genes to plasma and stool metabolites uncovers host-microbial interactions underlying ulcerative colitis disease course. Cell Host Microbe 32, 209–226.e7. 10.1016/j.chom.2023.12.013.

49. Wu, H., Lv, B., Zhi, L., Shao, Y., Liu, X., Mitteregger, M., Chakaroun, R., Tremaroli, V., Hazen, S.L., Wang, R., et al. (2025). Microbiome-metabolome dynamics associated with impaired glucose control and responses to lifestyle changes. Nat Med 31, 2222–2231. 10.1038/s41591-025-03642-6.

50. Nemet, I., Li, X.S., Haghikia, A., Li, L., Wilcox, J., Romano, K.A., Buffa, J.A., Witkowski, M., Demuth, I., König, M., et al. (2023). Atlas of gut microbe-derived products from aromatic amino acids and risk of cardiovascular morbidity and mortality. Eur Heart J 44, 3085–3096. 10.1093/eurheartj/ehad333.

51. Needham, B.D., Adame, M.D., Serena, G., Rose, D.R., Preston, G.M., Conrad, M.C., Campbell, A.S., Donabedian, D.H., Fasano, A., Ashwood, P., et al. (2021). Plasma and Fecal Metabolite Profiles in Autism Spectrum Disorder. Biol Psychiatry 89, 451–462. 10.1016/j.biopsych.2020.09.025.

52. Zierer, J., Jackson, M.A., Kastenmüller, G., Mangino, M., Long, T., Telenti, A., Mohney, R.P., Small, K.S., Bell, J.T., Steves, C.J., et al. (2018). The fecal metabolome as a functional readout of the gut microbiome. Nat Genet 50, 790–795. 10.1038/s41588-018-0135-7.

53. González-Domínguez, R., Jáuregui, O., Queipo-Ortuño, M.I., and Andrés-Lacueva, C. (2020). Characterization of the Human Exposome by a Comprehensive and Quantitative Large-Scale Multianalyte Metabolomics Platform. Anal Chem 92, 13767–13775. 10.1021/acs.analchem.0c02008.

54. Goedert, J.J., Sampson, J.N., Moore, S.C., Xiao, Q., Xiong, X., Hayes, R.B., Ahn, J., Shi, J., and Sinha, R. (2014). Fecal metabolomics: assay performance and association with colorectal cancer. Carcinogenesis 35, 2089–2096. 10.1093/carcin/bgu131.

55. Sato, Y., Atarashi, K., Plichta, D.R., Arai, Y., Sasajima, S., Kearney, S.M., Suda, W., Takeshita, K., Sasaki, T., Okamoto, S., et al. (2021). Novel bile acid biosynthetic pathways are enriched in the microbiome of centenarians. Nature 599, 458–464. 10.1038/s41586-021-03832-5.

56. Aronov, P.A., Luo, F.J.-G., Plummer, N.S., Quan, Z., Holmes, S., Hostetter, T.H., and Meyer, T.W. (2011). Colonic contribution to uremic solutes. J Am Soc Nephrol 22, 1769– 1776. 10.1681/ASN.2010121220.

57. Kaneda, T. (1991). Iso- and anteiso-fatty acids in bacteria: biosynthesis, function, and taxonomic significance. Microbiol Rev 55, 288–302. 10.1128/mr.55.2.288-302.1991.

58. Zhu, Y.Y., Machleder, E.M., Chenchik, A., Li, R., and Siebert, P.D. (2001). Reverse transcriptase template switching: a SMART approach for full-length cDNA library construction. Biotechniques 30, 892–897. 10.2144/01304pf02.

59. Ramsköld, D., Luo, S., Wang, Y.-C., Li, R., Deng, Q., Faridani, O.R., Daniels, G.A., Khrebtukova, I., Loring, J.F., Laurent, L.C., et al. (2012). Full-length mRNA-Seq from single-cell levels of RNA and individual circulating tumor cells. Nat Biotechnol 30, 777–782. 10.1038/nbt.2282.

60. Picelli, S., Björklund, Å.K., Faridani, O.R., Sagasser, S., Winberg, G., and Sandberg, R. (2013). Smart-seq2 for sensitive full-length transcriptome profiling in single cells. Nat Methods 10, 1096–1098. 10.1038/nmeth.2639.

61. Rothhammer, V., and Quintana, F.J. (2019). The aryl hydrocarbon receptor: an environmental sensor integrating immune responses in health and disease. Nat Rev Immunol 19, 184–197. 10.1038/s41577-019-0125-8.

62. Avilla, M.N., Malecki, K.M.C., Hahn, M.E., Wilson, R.H., and Bradfield, C.A. (2020). The Ah Receptor: Adaptive Metabolism, Ligand Diversity, and the Xenokine Model. Chem Res Toxicol 33, 860–879. 10.1021/acs.chemrestox.9b00476.

63. Schroeder, J.C., Dinatale, B.C., Murray, I.A., Flaveny, C.A., Liu, Q., Laurenzana, E.M., Lin, J.M., Strom, S.C., Omiecinski, C.J., Amin, S., et al. (2010). The uremic toxin 3-indoxyl sulfate is a potent endogenous agonist for the human aryl hydrocarbon receptor. Biochemistry 49, 393–400. 10.1021/bi901786x.

64. Chowdhury, G., Dostalek, M., Hsu, E.L., Nguyen, L.P., Stec, D.F., Bradfield, C.A., and Guengerich, F.P. (2009). Structural identification of Diindole agonists of the aryl hydrocarbon receptor derived from degradation of indole-3-pyruvic acid. Chem Res Toxicol 22, 1905–1912. 10.1021/tx9000418.

65. Makishima, M., Okamoto, A.Y., Repa, J.J., Tu, H., Learned, R.M., Luk, A., Hull, M.V., Lustig, K.D., Mangelsdorf, D.J., and Shan, B. (1999). Identification of a nuclear receptor for bile acids. Science 284, 1362–1365. 10.1126/science.284.5418.1362.

66. de Aguiar Vallim, T.Q., Tarling, E.J., and Edwards, P.A. (2013). Pleiotropic roles of bile acids in metabolism. Cell Metab 17, 657–669. 10.1016/j.cmet.2013.03.013.

67. Wang, H., Chen, J., Hollister, K., Sowers, L.C., and Forman, B.M. (1999). Endogenous bile acids are ligands for the nuclear receptor FXR/BAR. Mol Cell 3, 543–553. 10.1016/s1097-2765(00)80348-2.

68. Urbach, J., and Rando, R.R. (1994). Isomerization of all-trans-retinoic acid to 9-cis-retinoic acid. Biochem J 299 ( *Pt 2*), 459–465. 10.1042/bj2990459.

69. Heyman, R.A., Mangelsdorf, D.J., Dyck, J.A., Stein, R.B., Eichele, G., Evans, R.M., and Thaller, C. (1992). 9-cis retinoic acid is a high affinity ligand for the retinoid X receptor. Cell 68, 397–406. 10.1016/0092-8674(92)90479-v.

70. Biagioli, M., Di Giorgio, C., Massa, C., Marchianò, S., Bellini, R., Bordoni, M., Urbani, G., Roselli, R., Lachi, G., Morretta, E., et al. (2024). Microbial-derived bile acid reverses inflammation in IBD via GPBAR1 agonism and RORγt inverse agonism. Biomed Pharmacother 181, 117731. 10.1016/j.biopha.2024.117731.

71. Sun, F., Wang, K., Dong, X., Secaira-Morocho, H., Hui, A., Cai, C., Sze, J.J., Low, B., Udgata, S., Pasch, C.A., et al. (2025). The Microbial Bile Acid Metabolite 3-Oxo-LCA Inhibits Colorectal Cancer Progression. Cancer Res 85, 4937–4957. 10.1158/0008-5472.CAN-24-3898.

72. Calkin, A.C., and Tontonoz, P. (2012). Transcriptional integration of metabolism by the nuclear sterol-activated receptors LXR and FXR. Nat Rev Mol Cell Biol 13, 213–224. 10.1038/nrm3312.

73. Inagaki, T., Moschetta, A., Lee, Y.-K., Peng, L., Zhao, G., Downes, M., Yu, R.T., Shelton, J.M., Richardson, J.A., Repa, J.J., et al. (2006). Regulation of antibacterial defense in the small intestine by the nuclear bile acid receptor. Proc Natl Acad Sci U S A 103, 3920–3925. 10.1073/pnas.0509592103.

74. Gadaleta, R.M., van Erpecum, K.J., Oldenburg, B., Willemsen, E.C.L., Renooij, W., Murzilli, S., Klomp, L.W.J., Siersema, P.D., Schipper, M.E.I., Danese, S., et al. (2011). Farnesoid X receptor activation inhibits inflammation and preserves the intestinal barrier in inflammatory bowel disease. Gut 60, 463–472. 10.1136/gut.2010.212159.

75. Yin, C., Chen, Y., Lin, G., Cai, M., Pang, C., Xiao, X., Han, K., Mei, C., Qin, M., Fan, P., et al. (2026). A gut microbial odd-chain fatty acid alleviates atherosclerosis in mice. Nature. 10.1038/s41586-026-11142-x.

76. Costa-Mattioli, M., and Walter, P. (2020). The integrated stress response: From mechanism to disease. Science 368, eaat5314. 10.1126/science.aat5314.

77. Wiseman, R.L., Mesgarzadeh, J.S., and Hendershot, L.M. (2022). Reshaping endoplasmic reticulum quality control through the unfolded protein response. Mol Cell 82, 1477–1491. 10.1016/j.molcel.2022.03.025.

78. Hotamisligil, G.S. (2010). Endoplasmic reticulum stress and the inflammatory basis of metabolic disease. Cell 140, 900–917. 10.1016/j.cell.2010.02.034.

79. Hetz, C., Axten, J.M., and Patterson, J.B. (2019). Pharmacological targeting of the unfolded protein response for disease intervention. Nat Chem Biol 15, 764–775. 10.1038/s41589-019-0326-2.

80. Walter, P., and Ron, D. (2011). The unfolded protein response: from stress pathway to homeostatic regulation. Science 334, 1081–1086. 10.1126/science.1209038.

81. Jenner, A.M., Rafter, J., and Halliwell, B. (2005). Human fecal water content of phenolics: the extent of colonic exposure to aromatic compounds. Free Radic Biol Med 38, 763–772. 10.1016/j.freeradbiomed.2004.11.020.

82. Culp, E.J., Nelson, N.T., Verdegaal, A.A., and Goodman, A.L. (2024). Microbial transformation of dietary xenobiotics shapes gut microbiome composition. Cell 187, 6327–6345.e20. 10.1016/j.cell.2024.08.038.

83. Grandjean, J.M.D., Madhavan, A., Cech, L., Seguinot, B.O., Paxman, R.J., Smith, E., Scampavia, L., Powers, E.T., Cooley, C.B., Plate, L., et al. (2020). Pharmacologic IRE1/XBP1s activation confers targeted ER proteostasis reprogramming. Nat Chem Biol 16, 1052–1061. 10.1038/s41589-020-0584-z.

84. Plate, L., Cooley, C.B., Chen, J.J., Paxman, R.J., Gallagher, C.M., Madoux, F., Genereux, J.C., Dobbs, W., Garza, D., Spicer, T.P., et al. (2016). Small molecule proteostasis regulators that reprogram the ER to reduce extracellular protein aggregation. Elife 5, e15550. 10.7554/eLife.15550.

85. Ozcan, U., Yilmaz, E., Ozcan, L., Furuhashi, M., Vaillancourt, E., Smith, R.O., Görgün, C.Z., and Hotamisligil, G.S. (2006). Chemical chaperones reduce ER stress and restore glucose homeostasis in a mouse model of type 2 diabetes. Science 313, 1137–1140. 10.1126/science.1128294.

86. Lebeau, P.F., Platko, K., Byun, J.H., and Austin, R.C. (2021). Calcium as a reliable marker for the quantitative assessment of endoplasmic reticulum stress in live cells. J Biol Chem 296, 100779. 10.1016/j.jbc.2021.100779.

87. Yamamoto, M., Kensler, T.W., and Motohashi, H. (2018). The KEAP1-NRF2 System: a Thiol-Based Sensor-Effector Apparatus for Maintaining Redox Homeostasis. Physiol Rev 98, 1169–1203. 10.1152/physrev.00023.2017.

88. Schweigert, N., Zehnder, A.J., and Eggen, R.I. (2001). Chemical properties of catechols and their molecular modes of toxic action in cells, from microorganisms to mammals. Environ Microbiol 3, 81–91. 10.1046/j.1462-2920.2001.00176.x.

89. Weiss-Sadan, T., Ge, M., Hayashi, M., Gohar, M., Yao, C.-H., de Groot, A., Harry, S., Carlin, A., Fischer, H., Shi, L., et al. (2023). NRF2 activation induces NADH-reductive stress, providing a metabolic vulnerability in lung cancer. Cell Metab 35, 487–503.e7. 10.1016/j.cmet.2023.01.012.

90. Scheline, R.R. (1966). The decarboxylation of some phenolic acids by the rat. Acta Pharmacol Toxicol (Copenh) 24, 275–285. 10.1111/j.1600-0773.1966.tb00390.x.

91. Scheline, R.R. (1968). Metabolism of phenolic acids by the rat intestinal microflora. Acta Pharmacol Toxicol (Copenh) 26, 189–205. 10.1111/j.1600-0773.1968.tb00437.x.

92. Feliciano, R.P., Boeres, A., Massacessi, L., Istas, G., Ventura, M.R., Nunes Dos Santos, C., Heiss, C., and Rodriguez-Mateos, A. (2016). Identification and quantification of novel cranberry-derived plasma and urinary (poly)phenols. Arch Biochem Biophys 599, 31–41. 10.1016/j.abb.2016.01.014.

93. Jiménez, N., Curiel, J.A., Reverón, I., de Las Rivas, B., and Muñoz, R. (2013). Uncovering the Lactobacillus plantarum WCFS1 gallate decarboxylase involved in tannin degradation. Appl Environ Microbiol 79, 4253–4263. 10.1128/AEM.00840-13.

94. Mosele, J.I., Macià, A., Romero, M.-P., and Motilva, M.-J. (2016). Stability and metabolism of Arbutus unedo bioactive compounds (phenolics and antioxidants) under in vitro digestion and colonic fermentation. Food Chem 201, 120–130. 10.1016/j.foodchem.2016.01.076.

95. Ludwig, I.A., Paz de Peña, M., Concepción, C., and Alan, C. (2013). Catabolism of coffee chlorogenic acids by human colonic microbiota. Biofactors 39, 623–632. 10.1002/biof.1124.

96. Goulding, D.R., Myers, P.H., Dickerson, A.B., Comins, M.M., Wiltshire, R.A., and Blankenship-Paris, T.L. (2021). Comparative Efficacy of Two Types of Antibiotic Mixtures in Gut Flora Depletion in Female C57BL/6 Mice. Comp Med 71, 203–209. 10.30802/AALAS-CM-21-000023.

97. Hetz, C., Silva-Agüero, J.F., and Ellerby, L.M. (2024). Essential roles of the unfolded protein response in intestinal physiology. eGastroenterology 2, e100129. 10.1136/egastro-2024-100129.

98. Kaser, A., Martínez-Naves, E., and Blumberg, R.S. (2010). Endoplasmic reticulum stress: implications for inflammatory bowel disease pathogenesis. Curr Opin Gastroenterol 26, 318–326. 10.1097/MOG.0b013e32833a9ff1.

99. Tréton, X., Pédruzzi, E., Cazals-Hatem, D., Grodet, A., Panis, Y., Groyer, A., Moreau, R., Bouhnik, Y., Daniel, F., and Ogier-Denis, E. (2011). Altered endoplasmic reticulum stress affects translation in inactive colon tissue from patients with ulcerative colitis. Gastroenterology 141, 1024–1035. 10.1053/j.gastro.2011.05.033.

100. Kaser, A., Lee, A.-H., Franke, A., Glickman, J.N., Zeissig, S., Tilg, H., Nieuwenhuis, E.E.S., Higgins, D.E., Schreiber, S., Glimcher, L.H., et al. (2008). XBP1 links ER stress to intestinal inflammation and confers genetic risk for human inflammatory bowel disease. Cell 134, 743–756. 10.1016/j.cell.2008.07.021.

101. Adolph, T.E., Tomczak, M.F., Niederreiter, L., Ko, H.-J., Böck, J., Martinez-Naves, E., Glickman, J.N., Tschurtschenthaler, M., Hartwig, J., Hosomi, S., et al. (2013). Paneth cells as a site of origin for intestinal inflammation. Nature 503, 272–276. 10.1038/nature12599.

102. Bertolotti, A., Wang, X., Novoa, I., Jungreis, R., Schlessinger, K., Cho, J.H., West, A.B., and Ron, D. (2001). Increased sensitivity to dextran sodium sulfate colitis in IRE1beta-deficient mice. J Clin Invest 107, 585–593. 10.1172/JCI11476.

103. Cao, S.S., Zimmermann, E.M., Chuang, B.-M., Song, B., Nwokoye, A., Wilkinson, J.E., Eaton, K.A., and Kaufman, R.J. (2013). The unfolded protein response and chemical chaperones reduce protein misfolding and colitis in mice. Gastroenterology 144, 989–1000.e6. 10.1053/j.gastro.2013.01.023.

104. Payer, S.E., Marshall, S.A., Bärland, N., Sheng, X., Reiter, T., Dordic, A., Steinkellner, G., Wuensch, C., Kaltwasser, S., Fisher, K., et al. (2017). Regioselective para-Carboxylation of Catechols with a Prenylated Flavin Dependent Decarboxylase. Angew Chem Int Ed Engl 56, 13893–13897. 10.1002/anie.201708091.

105. He, Z., and Wiegel, J. (1996). Purification and characterization of an oxygen-sensitive, reversible 3,4-dihydroxybenzoate decarboxylase from Clostridium hydroxybenzoicum. J Bacteriol 178, 3539–3543. 10.1128/jb.178.12.3539-3543.1996.

106. Marshall, S.A., Payne, K.A.P., and Leys, D. (2017). The UbiX-UbiD system: The biosynthesis and use of prenylated flavin (prFMN). Arch Biochem Biophys 632, 209–221. 10.1016/j.abb.2017.07.014.

107. Roberts, G.W., and Leys, D. (2022). Structural insights into UbiD reversible decarboxylation. Curr Opin Struct Biol 75, 102432. 10.1016/j.sbi.2022.102432.

108. Payer, S.E., Faber, K., and Glueck, S.M. (2019). Non-Oxidative Enzymatic (De)Carboxylation of (Hetero)Aromatics and Acrylic Acid Derivatives. Adv Synth Catal 361, 2402–2420. 10.1002/adsc.201900275.

109. Chen, I.-M.A., Chu, K., Palaniappan, K., Ratner, A., Huang, J., Huntemann, M., Hajek, P., Ritter, S.J., Webb, C., Wu, D., et al. (2023). The IMG/M data management and analysis system v.7: content updates and new features. Nucleic Acids Res 51, D723–D732. 10.1093/nar/gkac976.

110. Lloyd-Price, J., Arze, C., Ananthakrishnan, A.N., Schirmer, M., Avila-Pacheco, J., Poon, T.W., Andrews, E., Ajami, N.J., Bonham, K.S., Brislawn, C.J., et al. (2019). Multi-omics of the gut microbial ecosystem in inflammatory bowel diseases. Nature 569, 655–662. 10.1038/s41586-019-1237-9.

111. Iwakoshi, N.N., Lee, A.-H., Vallabhajosyula, P., Otipoby, K.L., Rajewsky, K., and Glimcher, L.H. (2003). Plasma cell differentiation and the unfolded protein response intersect at the transcription factor XBP-1. Nat Immunol 4, 321–329. 10.1038/ni907.

112. Tschurtschenthaler, M., Adolph, T.E., Ashcroft, J.W., Niederreiter, L., Bharti, R., Saveljeva, S., Bhattacharyya, J., Flak, M.B., Shih, D.Q., Fuhler, G.M., et al. (2017). Defective ATG16L1-mediated removal of IRE1α drives Crohn’s disease-like ileitis. J Exp Med 214, 401–422. 10.1084/jem.20160791.

113. Grey, M.J., De Luca, H., Ward, D.V., Kreulen, I.A., Bugda Gwilt, K., Foley, S.E., Thiagarajah, J.R., McCormick, B.A., Turner, J.R., and Lencer, W.I. (2022). The epithelial-specific ER stress sensor ERN2/IRE1β enables host-microbiota crosstalk to affect colon goblet cell development. J Clin Invest 132, e153519. 10.1172/JCI153519.

114. Kandori, H., Hirayama, K., Takeda, M., and Doi, K. (1996). Histochemical, lectin-histochemical and morphometrical characteristics of intestinal goblet cells of germfree and conventional mice. Exp Anim 45, 155–160. 10.1538/expanim.45.155.

115. Wlodarska, M., Willing, B., Keeney, K.M., Menendez, A., Bergstrom, K.S., Gill, N., Russell, S.L., Vallance, B.A., and Finlay, B.B. (2011). Antibiotic treatment alters the colonic mucus layer and predisposes the host to exacerbated Citrobacter rodentium-induced colitis. Infect Immun 79, 1536–1545. 10.1128/IAI.01104-10.

116. Lee, A.-H., Scapa, E.F., Cohen, D.E., and Glimcher, L.H. (2008). Regulation of hepatic lipogenesis by the transcription factor XBP1. Science 320, 1492–1496. 10.1126/science.1158042.

117. Ito, S., Sugumaran, M., and Wakamatsu, K. (2020). Chemical Reactivities of ortho-Quinones Produced in Living Organisms: Fate of Quinonoid Products Formed by Tyrosinase and Phenoloxidase Action on Phenols and Catechols. Int J Mol Sci 21, 6080. 10.3390/ijms21176080.

118. Weigert Muñoz, A., Meighen-Berger, K.M., Hacker, S.M., Feige, M.J., and Sieber, S.A. (2023). A chemical probe unravels the reactive proteome of health-associated catechols. Chem Sci 14, 8635–8643. 10.1039/d3sc00888f.

119. Quinn, R.A., Melnik, A.V., Vrbanac, A., Fu, T., Patras, K.A., Christy, M.P., Bodai, Z., Belda-Ferre, P., Tripathi, A., Chung, L.K., et al. (2020). Global chemical effects of the microbiome include new bile-acid conjugations. Nature 579, 123–129. 10.1038/s41586-020-2047-9.

120. Ohgane, K., and Yoshioka, H. (2019). Quantification of Gel Bands by an Image J Macro, Band/Peak Quantification Tool v1. Preprint, 10.17504/protocols.io.7vghn3w 10.17504/protocols.io.7vghn3w.

121. Yoon, S.-B., Park, Y.-H., Choi, S.-A., Yang, H.-J., Jeong, P.-S., Cha, J.-J., Lee, S., Lee, S.H., Lee, J.-H., Sim, B.-W., et al. (2019). Real-time PCR quantification of spliced X-box binding protein 1 (XBP1) using a universal primer method. PLoS One 14, e0219978. 10.1371/journal.pone.0219978.

122. Muzellec, B., Teleńczuk, M., Cabeli, V., and Andreux, M. (2023). PyDESeq2: a python package for bulk RNA-seq differential expression analysis. Bioinformatics 39, btad547. 10.1093/bioinformatics/btad547.

123. Verma, M., Desai, K., Ding, Y., Wang, X., Bae, M., Rakoff-Nahoum, S., Balskus, E.P., Fischbach, M.A., and Jost, M. (2025). Systematic identification and characterization of regulators of aryl hydrocarbon receptor signaling. Preprint at bioRxiv: The Preprint Server for Biology, 10.1101/2025.09.15.676391 10.1101/2025.09.15.676391.

124. Smith, J.R., Osborne, T.F., Goldstein, J.L., and Brown, M.S. (1990). Identification of nucleotides responsible for enhancer activity of sterol regulatory element in low density lipoprotein receptor gene. J Biol Chem 265, 2306–2310.

125. Adamson, B., Norman, T.M., Jost, M., Cho, M.Y., Nuñez, J.K., Chen, Y., Villalta, J.E., Gilbert, L.A., Horlbeck, M.A., Hein, M.Y., et al. (2016). A Multiplexed Single-Cell CRISPR Screening Platform Enables Systematic Dissection of the Unfolded Protein Response. Cell 167, 1867–1882.e21. 10.1016/j.cell.2016.11.048.

126. Nougarède, A., Tesnière, C., Ylanko, J., Rimokh, R., Gillet, G., and Andrews, D.W. (2018). Improved IRE1 and PERK Pathway Sensors for Multiplex Endoplasmic Reticulum Stress Assay Reveal Stress Response to Nuclear Dyes Used for Image Segmentation. Assay Drug Dev Technol 16, 350–360. 10.1089/adt.2018.862.

127. Replogle, J.M., Bonnar, J.L., Pogson, A.N., Liem, C.R., Maier, N.K., Ding, Y., Russell, B.J., Wang, X., Leng, K., Guna, A., et al. (2022). Maximizing CRISPRi efficacy and accessibility with dual-sgRNA libraries and optimal effectors. Elife 11, e81856. 10.7554/eLife.81856.

128. Horlbeck, M.A., Gilbert, L.A., Villalta, J.E., Adamson, B., Pak, R.A., Chen, Y., Fields, A.P., Park, C.Y., Corn, J.E., Kampmann, M., et al. (2016). Compact and highly active next-generation libraries for CRISPR-mediated gene repression and activation. Elife 5, e19760. 10.7554/eLife.19760.

129. Chambers, M.C., Maclean, B., Burke, R., Amodei, D., Ruderman, D.L., Neumann, S., Gatto, L., Fischer, B., Pratt, B., Egertson, J., et al. (2012). A cross-platform toolkit for mass spectrometry and proteomics. Nat Biotechnol 30, 918–920. 10.1038/nbt.2377.

130. Röst, H.L., Schmitt, U., Aebersold, R., and Malmström, L. (2014). pyOpenMS: a Python-based interface to the OpenMS mass-spectrometry algorithm library. Proteomics 14, 74–77. 10.1002/pmic.201300246.

131. Nadkarni, M.A., Martin, F.E., Jacques, N.A., and Hunter, N. (2002). Determination of bacterial load by real-time PCR using a broad-range (universal) probe and primers set. Microbiology (Reading) 148, 257–266. 10.1099/00221287-148-1-257.

132. Maghini, D.G., Dvorak, M., Dahlen, A., Roos, M., Doyle, B., Kuersten, S., and Bhatt, A.S. (2024). Quantifying bias introduced by sample collection in relative and absolute microbiome measurements. Nat Biotechnol 42, 328–338. 10.1038/s41587-023-01754-3.

133. Blanco-Míguez, A., Beghini, F., Cumbo, F., McIver, L.J., Thompson, K.N., Zolfo, M., Manghi, P., Dubois, L., Huang, K.D., Thomas, A.M., et al. (2023). Extending and improving metagenomic taxonomic profiling with uncharacterized species using MetaPhlAn 4. Nat Biotechnol 41, 1633–1644. 10.1038/s41587-023-01688-w.

134. Beghini, F., McIver, L.J., Blanco-Míguez, A., Dubois, L., Asnicar, F., Maharjan, S., Mailyan, A., Manghi, P., Scholz, M., Thomas, A.M., et al. (2021). Integrating taxonomic, functional, and strain-level profiling of diverse microbial communities with bioBakery 3. Elife 10, e65088. 10.7554/eLife.65088.

135. Martin, M. (2011). Cutadapt removes adapter sequences from high-throughput sequencing reads. EMBnet j. 17, 10. 10.14806/ej.17.1.200.

136. Dobin, A., Davis, C.A., Schlesinger, F., Drenkow, J., Zaleski, C., Jha, S., Batut, P., Chaisson, M., and Gingeras, T.R. (2013). STAR: ultrafast universal RNA-seq aligner. Bioinformatics 29, 15–21. 10.1093/bioinformatics/bts635.

137. Smith, T., Heger, A., and Sudbery, I. (2017). UMI-tools: modeling sequencing errors in Unique Molecular Identifiers to improve quantification accuracy. Genome Res 27, 491–499. 10.1101/gr.209601.116.

138. Liao, Y., Smyth, G.K., and Shi, W. (2014). featureCounts: an efficient general purpose program for assigning sequence reads to genomic features. Bioinformatics 30, 923–930. 10.1093/bioinformatics/btt656.

139. Robinson, M.D., McCarthy, D.J., and Smyth, G.K. (2010). edgeR: a Bioconductor package for differential expression analysis of digital gene expression data. Bioinformatics 26, 139–140. 10.1093/bioinformatics/btp616.

140. Kuleshov, M.V., Jones, M.R., Rouillard, A.D., Fernandez, N.F., Duan, Q., Wang, Z., Koplev, S., Jenkins, S.L., Jagodnik, K.M., Lachmann, A., et al. (2016). Enrichr: a comprehensive gene set enrichment analysis web server 2016 update. Nucleic Acids Res 44, W90–97. 10.1093/nar/gkw377.

141. Rogers, D., and Hahn, M. (2010). Extended-connectivity fingerprints. J Chem Inf Model 50, 742–754. 10.1021/ci100050t.

142. Greg Landrum, Paolo Tosco, Brian Kelley, Ricardo Rodriguez, David Cosgrove, Riccardo Vianello, sriniker, Peter Gedeck, Gareth Jones, Dan Nealschneider, et al. (2026). rdkit/rdkit: 2026_03_5 (Q1 2026) Release. Version Release_2026_03_5 (Zenodo). 10.5281/ZENODO.21741729 10.5281/ZENODO.21741729.

143. Tullai, J.W., Schaffer, M.E., Mullenbrock, S., Sholder, G., Kasif, S., and Cooper, G.M. (2007). Immediate-early and delayed primary response genes are distinct in function and genomic architecture. J Biol Chem 282, 23981–23995. 10.1074/jbc.M702044200.

144. Reich, S., Nguyen, C.D.L., Has, C., Steltgens, S., Soni, H., Coman, C., Freyberg, M., Bichler, A., Seifert, N., Conrad, D., et al. (2020). A multi-omics analysis reveals the unfolded protein response regulon and stress-induced resistance to folate-based antimetabolites. Nat Commun 11, 2936. 10.1038/s41467-020-16747-y.

