## Supplemental File 1 for "A chemical transcriptomic atlas reveals microbiome-derived small molecules as modulators of host stress responses"

### Costco-seq detailed protocol

*Updated 2026-11-19*

#### Introduction

COSTCO-seq is a high-throughput method for generating a pooled 3' RNA-seq library from arrayed biological samples at significantly reduced cost and time compared to other methods. We routinely process up to ~1500 samples (3 batches of ~500 samples each) in a single experiment (6-8 hr hands-on processing time) at a per sample reagent cost <$4. Please see the associated manuscript for details and validation.

**COSTCO-seq molecular biology overview**

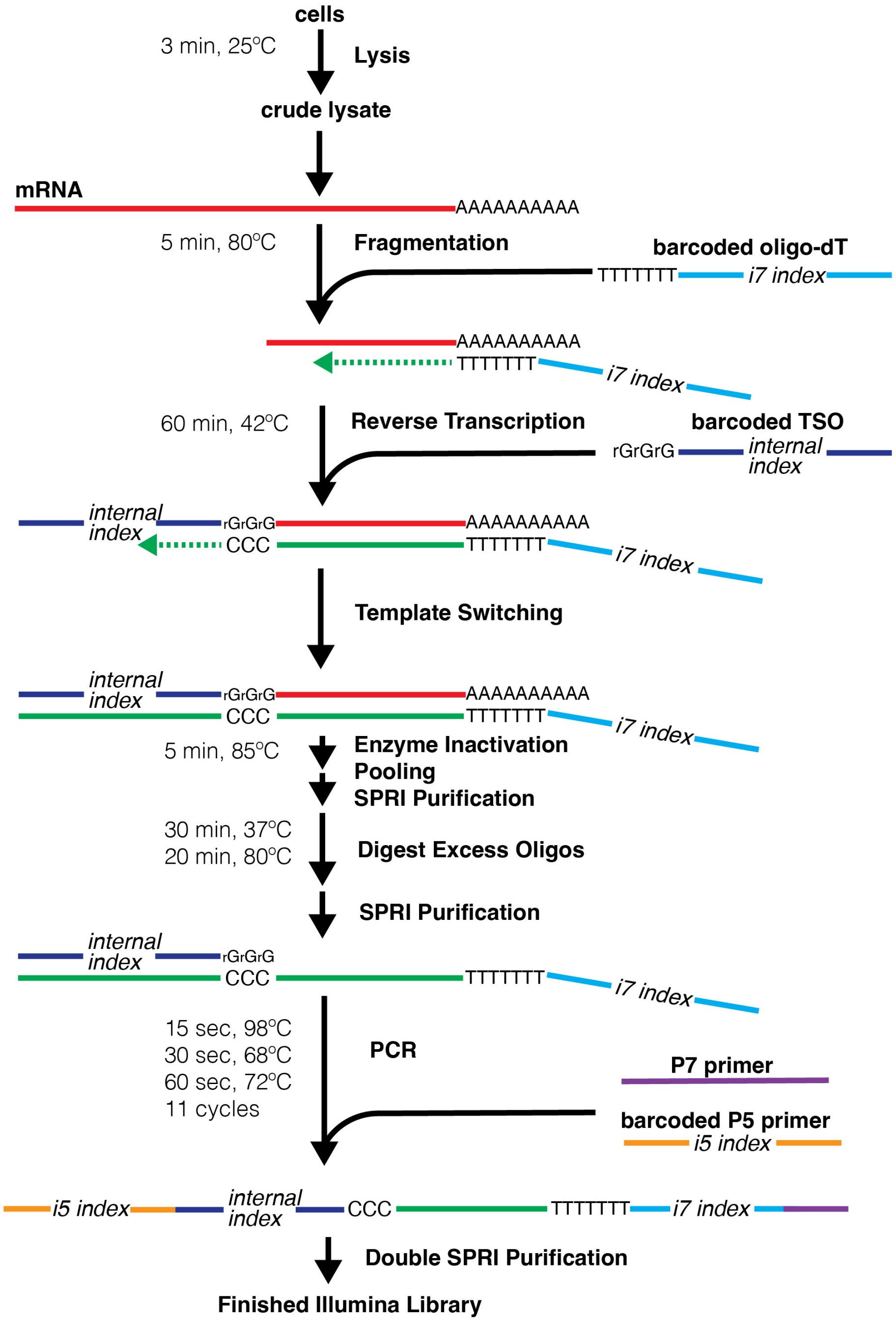

### Materials

#### Reagents

- DNAZap - **Thermo AM9890**
- RNaseZap - **Thermo AM9785**
- Phosphate Buffered Saline
- Lysis Buffer (10X) - **Takara 635013**
- Yellow dye (40X) - **Thermo R1381** *(optional)*
- 500 mM Tris-HCl, pH 8.3 – **BioWorld 40121113-2**
- 1 M MgCl2 - **Thermo AM9530G**
- 2 M KCl- **Thermo AM9640G**
- Nuclease-free water - **Thermo AM9937**
- dNTP mix (25 mM of each nucleotide) - **Thermo R1121**
- dCTP (100 mM) - **Thermo R0151**
- DTT (100 mM) - **NEB** (*comes with Protoscript*)
- Betaine/trimethylglycine (5 M) - **Thermo J77507.VCR**
- SuperaseIN RNase inhibitor (20 U/uL) - **Thermo AM2696**
- Protoscript II reverse transcriptase (200 U/uL) - **NEB M0368**
- Blue dye (200X) - **BioRad 1725555** *(optional)*
- AMPureXP SPRI magnetic beads - **Beckman A63881**
- 100% ethanol
- Buffer EB - **Qiagen 19086**
- NEBuffer 2 (10X) - **NEB B7002**
- Exo I (20 U/uL) - **NEB M0293**
- RNase H (60 U/uL) - **Takara 2150B**
- KAPA HiFi HotStart DNA polymerase master mix (2X) - **Roche KK2602**

#### Oligos

- Indexed TSO primers: aliquot 20 uM stocks, use RNase-free HPLC purification.
  /5Biosg/CACGACGCTCTTCCGATCT[8bp internal index][5bp UMI]TTTCTTATATrGrGrG **OR**
  /5Biosg/CACGACGCTCTTCCGATCT[8bp internal index]TAA[5bp index]TTTCTTATATrGrGrG. *These are mixed RNA/DNA oligos. The index is the first 8bp of Illumina read 1. A 3bp TAA offset is included in half of the barcodes to introduce sequence complexity. See spreadsheet for the barcode sequences. Validate any new batches of synthesized oligos before using for experiments as synthesis failures are common..*
- Indexed oligo-dT primers: aliquot 20 uM stocks, use RNase-free HPLC purification.
  /5Biosg/GCAGAAGACGGCATACGAGAT[8bp i7 index]GTGACTGGAGTTCAGACGTGTGCTCTTCCGATCTTTTTTTTTTTTTTTTTTTTTTTTTTTTTTV. *See spreadsheet for the barcode sequences.*
- PCR library amplification oligos (HPLC purification) - P7 side = CAAGCAGAAGACGGCATACGAGA*T, P5 side =
  AATGATACGGCGACCACCGAGATCTACAC[8bp i5 index]ACACTCTTTCCCTACACGACGCTCTTCCGATC*T. *The 8bp i5 index sequence is optional but can be used for multiplexing multiple experiments or replicates. See spreadsheet for the barcode sequences.*

#### Equipment

- Thermocycler compatible with 384-well plates
- Multichannel pipettes
- Benchtop centrifuge that accepts multi-well plates
- Magnetic stand for 1.5 mL tubes and 0.2 mL PCR strip tubes

- Consumables
  - 384-well PCR plates
  - Transparent plate seals
  - Nuclease-free filtered pipette tips
  - Nuclease-free 1.5 mL tubes
  - Nuclease-free 8-well PCR strip tubes
  - Centrifugal collection reservoir - **ClickBio VBlock200**

### Procedure

#### Cell Treatment

Here are a few general guidelines for choosing correct cell seeding density and treatment times.

A. It is highly recommended that you test any new cell types in small scale for efficient RNA extraction and RT performance before scaling up this protocol

B. Cell density should be high enough that you get sufficient RNA in each sample but not so high that the cells are stressed or that cell debris overwhelms the reverse transcription reaction. This balance will be different for every cell type. We usually use around 40,000k HepG2 cells per sample in a 96-well plate. It is also important to make sure that the lysis buffer and time efficiently lyses your cell type of interest and extracts RNA.

C. The protocol has mostly been tested on adherent cells, but suspension cells can be used with modification to the PBS wash and lysis steps to accommodate pelleting cells in U-bottom plates

D. Thoughtful planning of the treatment layouts can avoid a lot of headaches later. For example, it is best that replicates of a given treatment do not share the same oligo-dT or TSO barcode so that noise from a given oligo does not overly influence the results from a single treatment.

#### Preparation

1. DNAZap workstation and pipets
2. Take RNAse precautions
   - Work at pre-PCR workstation
   - Use filter tips from RNA-only tip boxes
   - Wipe down surfaces and pipettes with RNAseZap, then ddH2O
3. Start a 384-well plate thermocycler with the "Frag-RT" program
   - 80°C, hold
   - 80°C, 5 min
   - 10°C, hold
   - 42°C, 60 min
   - 85°C, 5 min
   - 4°C, hold
4. Thaw Costco-seq reagents

### Pre-Lysis Setup

5. Make Lysis Buffer at room temperature

| Ingredient | µL per reaction | µL for 384 reactions (+10% excess) |
| --- | --- | --- |
| **10X Lysis Buffer** | 1.0 | 422.4 |
| **40X Yellow Dye** | 0.5 | 211.2 |
| **Water** | 8.5 | 3590.4 |
| **Total** | **10.0** | **4224.0** |

6. Make Fragmentation Buffer on ice

| Ingredient | µL per reaction | µL for 384 reactions (+10% excess) |
| --- | --- | --- |
| **1 M Tris-HCl, pH8.3** | 0.5 | 211.2 |
| **1 M KCl** | 0.75 | 316.8 |
| **500 mM MgCl2** | 0.2 | 84.5 |
| **25 mM dNTP mix** | 0.4 | 169.0 |
| **100 mM dCTP** | 0.4 | 169.0 |
| **Total** | **2.25** | **950.5** |

7. Combine Fragmentation Buffer with individual barcoded oligo-dTs in 8-well strip tubes

| Ingredient | µL per reaction | µL for 16 reactions (+10% excess) |
| --- | --- | --- |
| **Fragmentation Buffer** | 2.25 | 39.6 |
| **20 µM barcoded oligo-dT** | 0.25 | 4.4 |
| **Total** | **2.5** | **44.0** |

8. Aliquot 2.5 µL Barcoded Fragmentation Buffer into 384-well PCR plate by column (see plate layout).
9. Seal plate and store at 4°C
10. Make Barcoded RT Buffer on ice. Do this immediately before cell lysis to retain enzyme activity.

| Ingredient | µL per reaction | µL for 384 reactions (+10% excess) |
| --- | --- | --- |
| **5 M Betaine** | 1.95 | 823.7 |
| **100 mM DTT** | 1.0 | 422.4 |
| **200X Blue dye** | 0.05 | 21.1 |
| **20X SUPERase-In RNase inhibitor** | 0.5 | 211.2 |
| **200 U/ µL Protoscript RT** | 0.5 | 211.2 |
| **Total** | **4.0** | **1689.6** |

11. Combine RT Buffer with individual barcoded TSOs in 8-well strip tubes, store on ice

| Ingredient | µL per reaction | µL for 24 reactions (+10% excess) |
| --- | --- | --- |
| **RT Buffer** | 4.0 | 105.6 |
| **20 µM barcoded TSO** | 1.0 | 26.4 |
| **Total** | **5.0** | **132.0** |

#### Lyse Cells

12. Remove treated cells from incubator and remove media (Flicking the media forcefully into the sink works well).
13. Gently wash cells with 100 µL room-temperature PBS, then remove as much PBS as possible by inverting plate onto paper towels.
14. Add 10 µL of Lysis Buffer to the center of each well
15. Gently tap the plate to ensure even spread of the lysis buffer
16. Agitate the plate on an orbital shaker for 3 min at room-temperature to lyse cells
17. Collect liquid to bottom by centrifugation 400xg, 1 min

#### Perform Fragmentation

16. Spin down then unseal the 384-well plate containing Fragmentation Buffer (prepared earlier)
17. Transfer 2.5 µL of lysate into the appropriate wells of the 384-well plate according to the map, mix by pipetting up and down twice
18. Seal the plate and collect liquid to the bottom by centrifugation 400xg, 1 min
19. Place the plate in the pre-warmed thermocycler and release the 80°C hold. Thermocycler will fragment the RNA then cool down and hold.

#### Perform Reverse Transcription

20. Once thermocycler has reached hold, immediately spin down and unseal plate.
21. Transfer 5 µL of TSO containing RT mix to the plate by rows (see plate layout), mix by pipetting up and down twice
22. Seal the plate and collect liquid to the bottom by centrifugation 400xg, 1 min
23. Place the plate in the thermocycler and release the hold. Thermocycler will perform reverse-transcription reaction at 42°C followed by enzyme inactivation and cooling.
24. While thermocycler runs, warm the SPRI beads to room temperature and prepare fresh 80% ethanol

#### Pool samples and purify cDNA

25. When thermocyler has completed program, spin down and unseal.
26. Pool entire plate into a single tube. Inverting the plate into a collection reservoir and centrifuging is a fast effective method.
27. Pellet any cell debris by centrifugation, 1000xg, 3 min and transfer supernatant to a new tube
28. Mix SPRI bead stock well by vortexing then add an equal volume of SPRI beads to the pooled sample. Mix thoroughly by pipetting.
29. Split SPRI reaction into multiple 1.5 mL low-bind tubes (<1 mL per tube).
30. Incubate 3 min at room temperature
31. Quick spin down, place on magnetic stand, and wait for solution to clear (~3min)
32. Carefully aspirate supernatant then gently pipet 1 mL ethanol per tube onto beads and wait 30 sec.
33. Carefully aspirate supernatant then repeat ethanol wash.
34. Aspirate thoroughly after final wash to ensure that drying time is consistent and minimized
35. Air dry 2-3 min until matte and cracks start forming but not overdry.
36. Remove tubes from magnet, add 41 µL Buffer EB per tube, mix well by pipetting (~10X) to homogenize beads in solution
37. Incubate 3 min at room temperature
38. Quick spin down and place on magnetic stand and wait for solution to clear (~2min)
39. Pool all supernatants in a clean 1.5 mL low-bind tube, carefully avoiding any beads.

### Remove free oligos by nuclease digestion

44. Set up Nuclease Reaction.
    a) Total volume will depend on number of input RT reactions and recovered volume of cDNA pool.
    b) 2 Units of ExoI per input RT reaction
    c) 1 Unit of RNaseH per input RT reaction
    d) ExoI + RNaseH should be <10% of total reaction volume

| Ingredient | Example volumes for 384 input RT reactions (µL) |
| --- | --- |
| **cDNA pool** | 320.0 |
| **10X NEBuffer2** | 44.8 |
| **20 U/ µL ExoI** | 38.4 |
| **60 U/ µL RNaseH** | 6.4 |
| **Water** | 38.4 |
| **Total** | **448.0** |

45. Split Nuclease Reaction into multiple 8-well PCR strip tubes (<100 µL per reaction)
46. Perform digestion at 37°C for 30 min in thermocycler followed by heat inactivation at 80°C for 20 min
47. Pool all tubes
48. Mix SPRI bead stock well by vortexing then add an equal volume of SPRI beads to the pooled sample. Mix thoroughly by pipetting.
49. Split SPRI reaction into multiple 1.5 mL low-bind tubes (<1 mL per tube).
50. Incubate 3 min at room temperature
51. Quick spin down, place on magnetic stand, and wait for solution to clear (~3min)
52. Carefully aspirate supernatant then gently pipet 1 mL ethanol per tube onto beads and wait 30 sec.
53. Carefully aspirate supernatant then repeat ethanol wash.
54. Aspirate thoroughly after final wash to ensure that drying time is consistent and minimized
55. Air dry 2-3 min until matte and cracks start forming but not overdry.
56. Remove tubes from magnet, add 41 µL Buffer EB per tube, mix well by pipetting (~10X) to homogenize beads in solution
57. Incubate 3 min at room temperature
58. Quick spin down and place on magnetic stand and wait for solution to clear (~2min)
59. Pool all supernatants in a clean 1.5 mL low-bind tube, carefully avoiding any beads.

### PCR Amplification

59. Set up PCR Reaction
    a) 8 input RT reactions per 25 µL PCR reaction.
    b) Use a different P5 indexed primer for each replicate/batch (chosen to maximize Hamming distance between them and avoid dark sequencing cycles)

| Ingredient | Example volumes for 384 input RT reactions (uL) |
| --- | --- |
| **cDNA pool** | 40.0 |
| **20 µM P7 primer** | 120.0 |
| **20 µM indexed P5 primer** | 120.0 |
| **2X Kapa HiFi Master Mix** | 600.0 |
| **Water** | 320.0 |
| **Total** | **1200.0** |

60. Split PCR Reaction into multiple 8-well PCR strip tubes (<100 uL per reaction)

61. Run PCR amplification program in thermocycler
    98°C hold (add tubes)
    98°C 45 sec (initial denature)
    98°C 15 sec (denature)
    68°C 30 sec (anneal)
    72°C 60 sec (extend)
    Cycle back to denature step - 11X
    72°C 120 sec (final extend)
    10°C hold (remove tubes)

This is a convenient stopping point in the protocol

#### Library cleanup

62. Pool all tubes
63. Mix SPRI bead stock well by vortexing then add an equal volume of SPRI beads to the pooled sample. Mix thoroughly by pipetting.
64. Split SPRI reaction into multiple 1.5 mL low-bind tubes (<1 mL per tube).
65. Incubate 3 min at room temperature
66. Quick spin down, place on magnetic stand, and wait for solution to clear (~3min)
67. Carefully aspirate supernatant then gently pipet 1 mL ethanol per tube onto beads and wait 30 sec.
68. Carefully aspirate supernatant then repeat ethanol wash.
69. Aspirate thoroughly after final wash to ensure that drying time is consistent and minimized
70. Air dry 2-3 min until matte and cracks start forming but not overdry.
71. Remove tubes from magnet, add 41 µL Buffer EB per tube, mix well by pipetting (~10X) to homogenize beads in solution
72. Incubate 3 min at room temperature
73. Quick spin down and place on magnetic stand and wait for solution to clear (~2min)
74. Pool all supernatants in a clean 1.5 mL low-bind tube, carefully avoiding any beads.
75. Repeat final SPRI cleanup, eluting in 20 uL Buffer EB
76. Store purified libraries at -20°C

### QC and Sequencing

A. The library generally yields a broad peak on a Tapestation spanning 400bp1500bp. We recommend quantifying the library using qPCR before sequencing (e.g. Kapa Illumina Library Quantification Kit or similar)

B. We recommend aiming for 2-3 million reads per sample. Read1 should be 100-120bp. Index1 is 8bp. Index2 is only required if you are performing additional library multiplexing (using barcoded PCR oligos). Read2 is not required. We use 15% PhiX in our sequencing run. This high concentration is required given the low sequence complexity of the library during the early sequencing cycles.

C. After sequencing, the reads will need to be further demultiplexed, trimmed, aligned, deduplicated, and counted. See the Github for relevant scripts: https://github.com/nolanmaier/Costco-seq-Read-Processing

#### COSTCO-seq read and oligo design

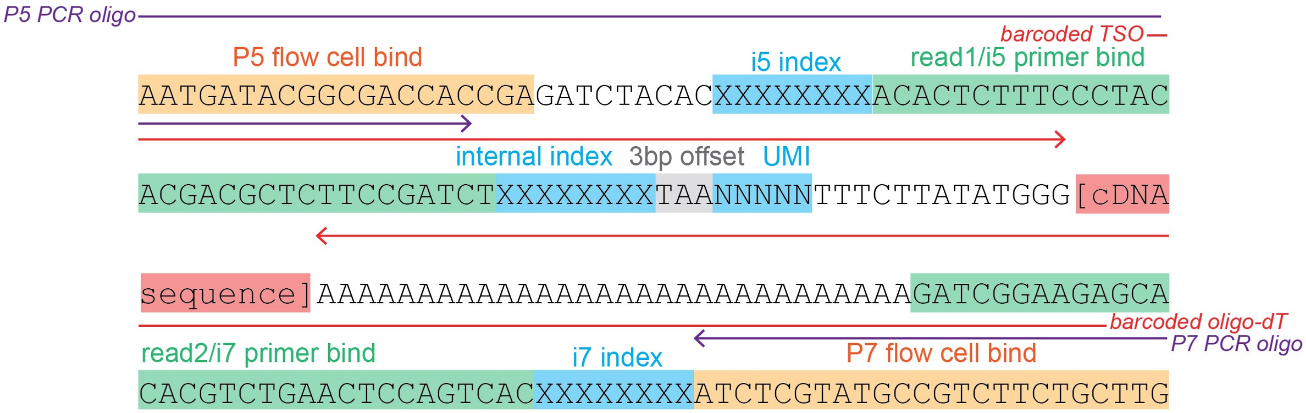


#### General Plate Layout

| 384 well PCR | | | 2 | 3 | 4 | 5 | 6 | 7 | 8 | 9 | 10 | 11 | 12 | 13 | 14 | 15 | 16 | 17 | 18 | 19 | 20 | 21 | 22 | 23 | 24 | |
|---|---|---|---|---|---|---|---|---|---|---|---|---|---|---|---|---|---|---|---|---|---|---|---|---|---|---|
| plate | | 1 | 2 | 3 | 4 | 5 | 6 | 7 | 8 | 9 | 10 | 11 | 12 | 13 | 14 | 15 | 16 | 17 | 18 | 19 | 20 | 21 | 22 | 23 | 24 | ← TSO |
| A | 1 | 96 well lysate plate #1 | | | | 1 | 1 | 1 | 1 | 1 | 1 | 1 | 1 | 96 well lysate plate #2 | | | | 2 | 2 | 2 | 2 | 2 | 2 | 2 | 2 | |
| B | 2 | 1 | 1 | 1 | 1 | 1 | 1 | 1 | 1 | 1 | 1 | 1 | 1 | 2 | 2 | 2 | 2 | 2 | 2 | 2 | 2 | 2 | 2 | 2 | 2 | |
| C | 3 | 1 | 1 | 1 | 1 | 1 | 1 | 1 | 1 | 1 | 1 | 1 | 1 | 2 | 2 | 2 | 2 | 2 | 2 | 2 | 2 | 2 | 2 | 2 | 2 | |
| D | 4 | 1 | 1 | 1 | 1 | 1 | 1 | 1 | 1 | 1 | 1 | 1 | 1 | 2 | 2 | 2 | 2 | 2 | 2 | 2 | 2 | 2 | 2 | 2 | 2 | |
| E | 5 | 1 | 1 | 1 | 1 | 1 | 1 | 1 | 1 | 1 | 1 | 1 | 1 | 2 | 2 | 2 | 2 | 2 | 2 | 2 | 2 | 2 | 2 | 2 | 2 | |
| F | 6 | 1 | 1 | 1 | 1 | 1 | 1 | 1 | 1 | 1 | 1 | 1 | 1 | 2 | 2 | 2 | 2 | 2 | 2 | 2 | 2 | 2 | 2 | 2 | 2 | |
| G | 7 | 1 | 1 | 1 | 1 | 1 | 1 | 1 | 1 | 1 | 1 | 1 | 1 | 2 | 2 | 2 | 2 | 2 | 2 | 2 | 2 | 2 | 2 | 2 | 2 | |
| H | 8 | 1 | 1 | 1 | 1 | 1 | 1 | 1 | 1 | 1 | 1 | 1 | 1 | 2 | 2 | 2 | 2 | 2 | 2 | 2 | 2 | 2 | 2 | 2 | 2 | |
| I | 9 | 96 well lysate plate #3 | | | | 3 | 3 | 3 | 3 | 3 | 3 | 3 | 3 | 96-well lysate plate #4 | | | | 4 | 4 | 4 | 4 | 4 | 4 | 4 | 4 | |
| J | 10 | 3 | 3 | 3 | 3 | 3 | 3 | 3 | 3 | 3 | 3 | 3 | 3 | 4 | 4 | 4 | 4 | 4 | 4 | 4 | 4 | 4 | 4 | 4 | 4 | |
| K | 11 | 3 | 3 | 3 | 3 | 3 | 3 | 3 | 3 | 3 | 3 | 3 | 3 | 4 | 4 | 4 | 4 | 4 | 4 | 4 | 4 | 4 | 4 | 4 | 4 | |
| L | 12 | 3 | 3 | 3 | 3 | 3 | 3 | 3 | 3 | 3 | 3 | 3 | 3 | 4 | 4 | 4 | 4 | 4 | 4 | 4 | 4 | 4 | 4 | 4 | 4 | |
| M | 13 | 3 | 3 | 3 | 3 | 3 | 3 | 3 | 3 | 3 | 3 | 3 | 3 | 4 | 4 | 4 | 4 | 4 | 4 | 4 | 4 | 4 | 4 | 4 | 4 | |
| N | 14 | 3 | 3 | 3 | 3 | 3 | 3 | 3 | 3 | 3 | 3 | 3 | 3 | 4 | 4 | 4 | 4 | 4 | 4 | 4 | 4 | 4 | 4 | 4 | 4 | |
| O | 15 | 3 | 3 | 3 | 3 | 3 | 3 | 3 | 3 | 3 | 3 | 3 | 3 | 4 | 4 | 4 | 4 | 4 | 4 | 4 | 4 | 4 | 4 | 4 | 4 | |
| P | 16 | 3 | 3 | 3 | 3 | 3 | 3 | 3 | 3 | 3 | 3 | 3 | 3 | 4 | 4 | 4 | 4 | 4 | 4 | 4 | 4 | 4 | 4 | 4 | 4 | |
| | Oligo dT → | | | | | | | | | | | | | | | | | | | | | | | | | |
